# Multiscale histopathology informed by spatial transcriptomics enables virtual patient and tissue phenotyping

**DOI:** 10.64898/2026.12.17.774243

**Authors:** Dabin Jeong, Carlo Leonardi, Marta Rosa Sallese, Zichen He, James J. Sun, Shadi Shafighi, Yinshui Chang, Amirhossein Vahidi, Adam Boxall, Kevin Ly, Marie Moullet, Sevda Öğüt, Liying Jin, Kangjie Zheng, Jonas Maaskola, Mohammad Vali Sanian, Sebastian Birk, Yoh Zen, Ann Nong Zhang, Nisha Bhardwaj, Thomas Dowe, Fani Memi, Tannia Gracia, Nana-Jane Chipampe, Jimmy Tsz Hang Lee, Claudia Arnedo Pac, Raheleh Rahbari, Arti Mala Raghubar, Lloyd Steele, Vijaya Baskar, Ciro Ramírez-Suástegui, Martin Prete, April Rose Foster, Luz Garcia-Alonso, Roser Vento-Tormo, Amin Ardestani, Josephine M. Bryant, Cecilia Kyany’a, James O. Jones, Henry Marshall, Benjamin Rumney, Catherine Tudor, Minal Patel, Jasmine Halliwell, Hon Man Chan, Tong Li, Heather Stanley, Kenny Roberts, Andrew L. Trinh, Elizabeth Tuck, Shreya Rai, Simone Webb, Alexander Ribbits, David Adams, Ayesha Noorani, Grant D. Stewart, Henry Lee-Six, Daniyal J. Jafree, Omer Ali Bayraktar, Muzlifah Haniffa, Foad J Rouhani, Thomas Mitchell, Mo Lotfollahi

**Affiliations:** Wellcome Sanger Institute, Wellcome Genome Campus, Hinxton, Cambridge, UK; Sidney Sussex College, University of Cambridge, Cambridge; Tissue Regeneration and Clonal Evolution Laboratory, The Francis Crick Institute, London, UK; King’s Health Partners Centre for Translational Medicine, London, UK; The Roger Williams Institute of Liver Studies, School of Immunology & Microbial Sciences, Faculty of Life Sciences and Medicine, King’s College London, Foundation of Liver Research and King’s College Hospital, London, UK; Liver Transplant Unit, King’s College Hospital NHS Foundation Trust, Denmark Hill, London, UK; UCL Cancer Institute, University College London, London, UK; Department of Dermatology and NIHR Newcastle Biomedical Research Centre, Newcastle, UK; CIFAR Macmillan Multi-scale Human Program, CIFAR, Toronto, Ontario, Canada; Early Cancer Institute, University of Cambridge, Cambridge, UK; Department of Surgery, University of Cambridge, Cambridge, UK; Cambridge Stem Cell Institute, University of Cambridge, Cambridge, UK; Cambridge Centre for AI in Medicine, University of Cambridge, UK; Signal Processing Laboratory (LTS4), Swiss Federal Institute of Technology (EPFL), Lausanne, Switzerland; Department of Computer Science, University of Helsinki, Helsinki, Finland; Institute for Molecular Medicine Finland (FIMM), University of Helsinki, Helsinki, Finland; Experimental Histopathology, The Francis Crick Institute, London, UK; Centre for Biomedicine, Hull York Medical School (HYMS), University of Hull, Hull, UK; Department of Oncology, University of Cambridge, Cambridge, UK; Cambridge University Hospitals NHS Foundation Trust, Cambridge, UK; Biosciences Institute, Newcastle University, UK; Cambridge Oesophago-Gastric Unit, Addenbrooke’s Hospital, Cambridge, United Kingdom; Trinity College, University of Cambridge, Cambridge; Developmental Biology & Cancer Research and Teaching Department, UCL Great Ormond Street Institute of Child Health, London, UK; Department of Women’s and Children’s Health, University of Liverpool, Liverpool, UK

## Abstract

Tissues are organized across spatial scales, from cell-to-cell contacts to multicellular niches and anatomical structures, and disease acts across these levels simultaneously. Routine histology captures tissue morphology, yet decisive molecular states often remain visually hidden, while single-scale models either dilute sparse cellular interactions at coarse scales or lose anatomical context at fine scales. Here, we present SIGMMA, a multimodal framework that aligns histology with single-cell spatial transcriptomics at three nested spatial scales, capturing immediate cellular neighborhoods at the microscale, multicellular niches at the mesoscale, and local tissue architecture at the macroscale. We assembled a paired histology and single-cell spatial transcriptomics corpus of 141 million cells from healthy, diseased, and developmental human tissues across 17 tissue types to support development of SIGMMA. SIGMMA outperforms existing methods in bidirectional cross-modal retrieval and histology-based prediction of gene expression and niches, retrieving tertiary lymphoid niches across kidney tumors and matching developmental-like glioblastoma niches to the embryonic hindbrain without predefined markers. In clear cell renal cell carcinoma, histology-predicted low *PAX8* expression identifies dedifferentiated tumors with shorter survival, while multiscale profiling, validated in an independent cohort, distinguishes adverse mesoscale fibrosis from a protective, histologically hidden microscale vascularized niche. In primary sclerosing cholangitis liver, macroscale representations recover pathologist-annotated anatomical regions, whereas microscale representations uncover a sparse, hidden cytotoxic infiltrate leaving an interferon-γ footprint on neighboring hepatocytes. By linking histology to single-cell molecular states at the scale at which pathology arises, SIGMMA enables virtual multiscale tissue and patient phenotyping from clinical slides.

## Introduction

Tissues are hierarchically organized across spatial scales^1–3^. The identity and state of each cell reflect both the gene expression programs that are intrinsic to it and the signals it receives from its neighbors within the tissue microenvironment^4–6^. Biological functions arise from the coordinated activity of adjacent cells as multicellular communities, or niches^7–11^, which are, in turn, assembled into larger units whose arrangement underpins organ function. This hierarchy is established during prenatal development^12–13^, as progenitor niches and signalling axes pattern tissues into the multicellular functional units underpinning adult physiology. Examples include nephrons in the kidney^14,15^, zonated lobules in the liver ^16–18^ or laminae of the cerebral cortex^19–21^. Disease can manifest at any of these scales, and pathological processes at one scale can propagate to others, ultimately compromising organ function. Inflammatory or fibrotic diseases, for example, give rise to injury-associated microenvironments that remodel and disrupt functional units^15,22–24^. The clinical relevance of multiscale organisation is exemplified by cancer, where spatial arrangement of the tumour microenvironment, such as the exclusion of lymphocytes by fibrotic stroma^25,26^ or their infiltration and assembly into tertiary lymphoid structures (TLS)^27,28^ is associated with prognosis and response to immunotherapy^29,30^. Features of multiscale organisation can also recur across contexts, as developmental programmes are co-opted in inflammatory diseases and cancer^31–33^. Examining a cell at different spatial scales can therefore reveal distinct aspects of its biological and clinical significance. Relating molecular states to tissue organisation across these scales is central to understanding anatomy, physiology, and disease.

Histopathology is the clinical standard for assessing the cellular organisation of solid tissues. Biopsies and resection specimens stained with haematoxylin and eosin (H&E) are the cornerstone of diagnosis, and are archived and linked to clinical outcome in large patient cohorts^34^. Pathologists interpret these sections across scales, an approach formalised by clinical grading and staging systems. In cancer, for example, nuclear morphology and mitotic activity are assessed alongside tissue architecture, invasion and spread to lymph nodes^35^. In inflammatory diseases and transplant rejection, the localisation of immune infiltrates informs disease type and severity^36–38^. Artificial intelligence (AI) is transforming histopathology by uncovering morphological patterns that extend beyond conventional visual interpretation. AI models can match expert manual grading and stratify outcomes from H&E images^39–41^, and pathology foundation models pre-trained on millions of these images can transfer learned information across tasks, tissues, and diseases^42–46^. However, morphology only partially reflects cell state. T cells that appear identical can be effector, regulatory or exhausted in nature^47,48^, and macrophages that adopt opposing phenotypes in immunity and disease may be histologically indiscriminable^49,50^. Models can infer molecular features such as somatic mutations^51,52^, microsatellite instability^53,54^ and bulk gene expression from H&E^55,56^. However, these models are trained on bulk measurements assigned to whole slides of patients, and thus cannot localise predicted signals to individual cells or multicellular communities. Resolving molecular states of cells with histological context therefore requires training on spatially-resolved, molecular measurements of single cells from the same H&E-stained tissues^57^.

Such molecular measurements can be obtained by spatial transcriptomics (ST) or multiplexed protein imaging^58–61^. Models trained on H&E paired with multiplexed protein imaging can generate virtual protein stains at cellular resolution and have been applied across thousands of patients^62–64^, but are limited to predicting tens of proteins contained within the antibody panels used to train the models. ST instead profiles hundreds to thousands of genes in individual cells within intact tissues^65^, and ST foundation models built on these data learn transferable representations of cell states in spatial context^66–69^. However, ST is technically complex and costly and therefore commonly confined to small clinical cohorts, and several standard analysis workflows reduce cells to polygons or points^70^ that discard cell shape and acellular structures that are visible on histology. Emerging models have the potential to combine the clinical relevance and morphological detail of histology with the molecular information captured by spatial transcriptomics, performing tasks such as predicting gene expression from H&E images or aligning both modalities in shared representations. Many of these models, however, were developed for spot-based ST platforms in which each measurement aggregates tens of cells^71–76^, thus losing the position, arrangement and hierarchical organisation of individual cells. Models operating at cellular resolution predict each cell’s expression^77–79^, yet rely on a single fixed spatial window: coarse windows capture anatomical structures but dilute sparse cell-to-cell interactions, whereas fine windows resolve immediate neighbors without broader anatomical context. Moreover, most approaches are unidirectional, operating from histology to molecular readout or vice versa^56,80,81^. There is a need for a multimodal framework that learns, from cell-resolved measurements of thousands of genes, bidirectional representations linking molecular state to tissue morphology across nested spatial scales, and can be applied using either H&E images or ST as input.

To address this gap, we built SIGMMA (Spatial transcriptomics and histology Image representation learning via hierarchical Graph-based Multiscale Multimodal Alignment). SIGMMA represents ST data as a graph of neighboring cells and aligns it with H&E of the same tissue section across three nested scales: microscale cell-to-cell neighborhoods, mesoscale local microenvironments, and macroscale anatomical structures. During training, this alignment brings molecular information from ST into H&E representations and morphological information from H&E into ST representations. Once trained, SIGMMA supports bidirectional cross-modal retrieval, infers molecular states and niches from H&E images alone, and resolves morphologically informed multiscale domains in unseen ST data. We assembled a paired H&E and ST corpus comprising 141 million cells spanning human health, disease, and development across 17 tissues and anatomical contexts, and developed SIGMMA to learn shared representations of tissue morphology and spatial molecular organization. SIGMMA outperformed pathology foundation models and existing H&E and ST models in bidirectional cross-modal retrieval and in predicting gene expression and multicellular niches from H&E alone. Through query-by-example retrieval across patients and tissues, SIGMMA recovered recurring TLS-associated niches across kidney tumours using H&E images only, and matched developmental-like niches in glioblastoma (GBM) to the human embryonic hindbrain without predefined molecular markers. In clear cell renal cell carcinoma (ccRCC), low expression of *PAX8*, a kidney lineage transcription factor used clinically to establish the renal origin of tumours, was predicted from H&E. Low predicted *PAX8* marked tumours with morphological features of epithelial de-differentiation and was associated with shorter disease-specific survival. Extending our analysis across spatial scales, we identified prognostic niches in ccRCC using SIGMMA and validated them in an independent cohort. SIGMMA distinguished adverse mesoscale intratumoral fibrosis from a protective, histologically hidden microscale vascularised niche. Within this niche, hypoxia-responsive tumour cells interleave with arterialised endothelium, revealing a gene programme predictive of favourable clinical outcomes. Finally, applied to newly generated data from primary sclerosing cholangitis (PSC) liver, SIGMMA recovered histologically visible macroscale anatomical niches concordant with pathologist annotation, including the ductular reaction and fibrotic septum, while at the microscale it uncovered a sparse, histologically hidden intralobular cytotoxic lymphocyte infiltrate that left a measurable interferon-γ signature on neighbouring hepatocytes. Together, by connecting visible tissue architecture to histologically hidden molecular states across spatial scales, SIGMMA brings cell-resolved molecular analysis to routine histology, unlocking virtual phenotyping, biological discovery and patient stratification from standard clinical slides.

## Results

### SIGMMA learns shared multi-scale representations of histology and spatial transcriptomics

We developed SIGMMA, a multimodal framework that learns shared representations of H&E and cell-resolved ST that preserve how cells are organised across spatial scales (Fig. 1a). SIGMMA takes H&E images and ST data from the same tissue section, divided into matched 128 × 128 μm fields of view (FOV). From histology, each FOV is described as a grid of image features, whereas from ST, individual cells are described by gene expression profiles and connected to spatial neighbors to form a cell graph. SIGMMA aligns the two modalities using a contrastive objective, so that the representation of a tissue region in H&E and ST is aligned across nested spatial scales (Methods). Several design choices distinguish SIGMMA from existing H&E and ST models. Firstly, prior models typically pair an image tile with a single averaged expression profile across multiple cells, whereas SIGMMA retains individual cells as graph nodes and preserves their spatial relationships. Secondly, whereas single-scale models either dilute sparse cell-to-cell interactions within coarse windows or lose broader anatomical context within fine windows, SIGMMA aligns H&E and ST separately across nested spatial scales, capturing tissue organisation at matched resolutions in both modalities. Thirdly, SIGMMA accounts for the fact that distinct tissue regions can share similar molecular composition, and treats molecularly similar regions as partial matches during training so that biologically related tissues are not artificially separated (Methods).

**Fig. 1.**
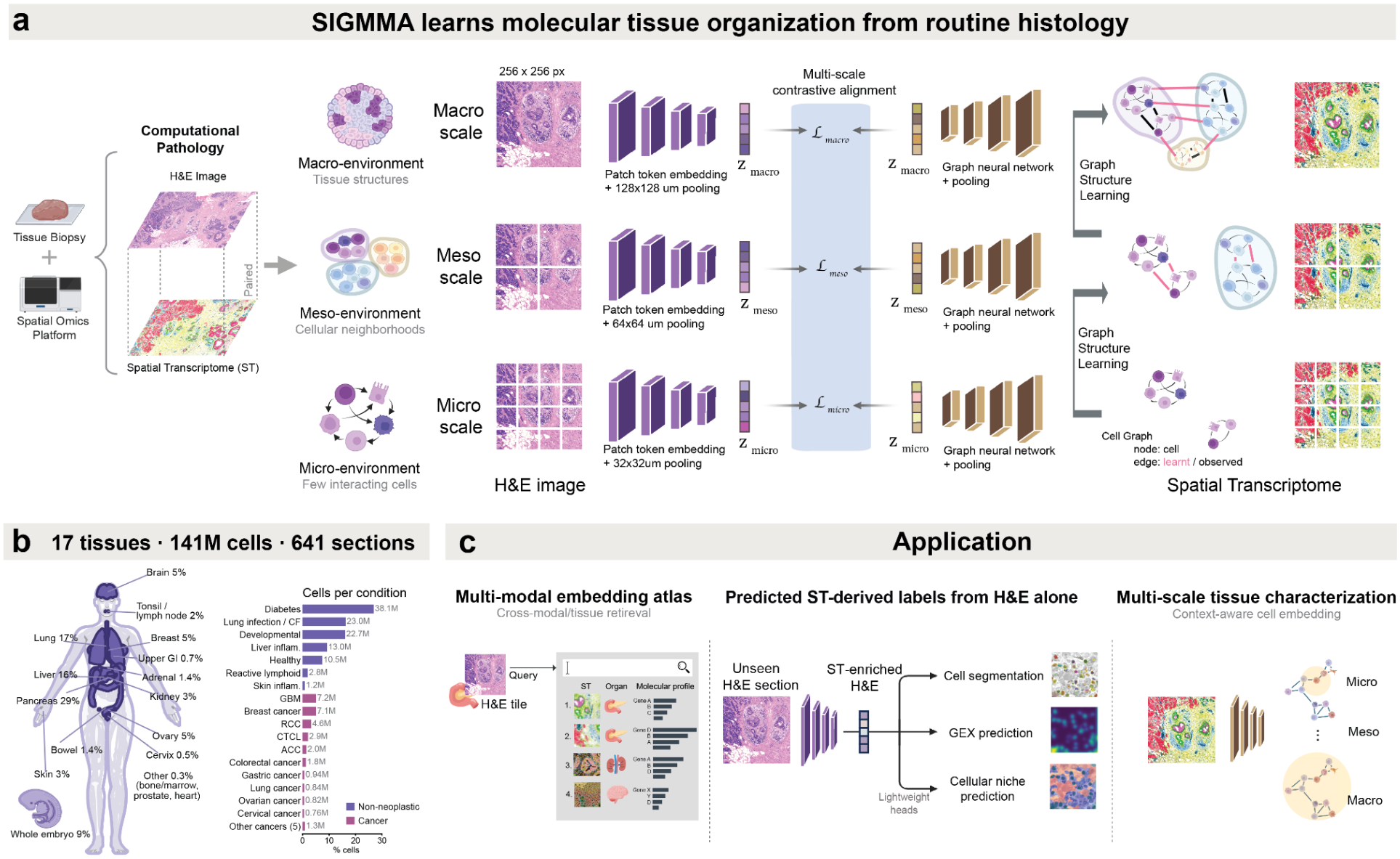
SIGMMA: a contrastive framework for learning a multi-scale hierarchical representation of H&E and cell-resolution ST. **a.** SIGMMA is a multimodal multi-scale H&E - spatial transcriptome alignment method for latent representation learning on H&E embeddings enriched with ST, and vice versa. Given registered H&E and ST slides, SIGMMA learns micro-, meso-, and macro-scale representations of each paired tile. The H&E and ST encoders build on pretrained foundation models for their respective modalities. For H&E, patch features are pooled within progressively larger spatial regions to produce multi-scale representations. For spatial transcriptomics, cells are represented as a spatial graph, and hierarchical graph structure learning permits connections only between cells within the same image pooling region at each scale. These regions expand from micro to macro scales, allowing progressively broader cell–cell interactions. At each scale, node features are pooled across the full FOV to produce an ST embedding. **b.** The assembled H&E–ST corpus comprises 17 tissues, 22 conditions, and 141 million cells for SIGMMA development. **c.** SIGMMA has three different capabilities; Recover molecular information from H&E alone, Learn H&E–ST molecular space, enabling comparison across tissues and diseases, Resolve tissue organization across spatial scales, allowing biological processes to be interpreted from local cellular neighborhoods to tissue architecture.

To capture tissue organisation across spatial scales, SIGMMA partitions each 128 × 128 µm FOV into three nested spatial windows aligned to the patch grid of the image foundation model (Methods), with each scale capturing distinct biological information. While individual cells are preserved as nodes in the ST graph, the smallest alignment window (32 × 32 µm; median 7.2 cells), termed microscale, captures a cell and its immediate neighbors within the range of direct cell-to-cell contact (Fig. S2c). The intermediate scale (64 × 64 µm; median 25.7 cells), termed mesoscale, captures a local microenvironment, such as small immune cell aggregates or epithelial structures with adjacent interstitium. The largest scale (128 × 128 µm; median 96.8 cells), termed macroscale, captures local anatomical structures and multicellular architecture, spanning metabolic, hypoxic and paracrine gradients. Jointly representing these scales allows SIGMMA to anchor tissue analysis in histologically visible macroscale and mesoscale structures while isolating sparse, histologically hidden microscale niches that would be averaged out at coarser scales. Examples of pathological and anatomical features resolved across scales include tumour nests interleaved with arterioles and capillaries, as well as sparse lymphocytic infiltrates, at the microscale (Figs. 5h and 6h); intratumoral and peritumoral fibrosis at the mesoscale (Fig. 5k); and bile ducts, ductular reactions, fibrous septa and lymphoid aggregates at the macroscale (Fig. 6c).

For meaningful alignment at each scale, the H&E and ST representations must describe the exact same spatial boundary. To account for the fact that cells are irregularly spaced and could otherwise connect across window boundaries, SIGMMA restricts graph edges at each scale to cells within the corresponding image pooling window (Fig. S1). Connections formed at finer scales are carried forward to coarser scales, so that microscale, mesoscale and macroscale representations form a nested hierarchy within a single model.

To train SIGMMA, we assembled paired H&E and Xenium ST data in which H&E staining and whole-slide imaging were performed on the same section after ST profiling. The full corpus comprises 141 million cells spanning human health, disease, and development across 17 tissues and anatomical contexts (covering nervous, gastrointestinal, respiratory, genitourinary, endocrine, integumentary, cardiovascular and reproductive systems, as well as whole-embryo development) and 22 conditions, including healthy adult tissues, embryonic development, and metabolic, autoimmune, inflammatory and neoplastic diseases (Fig. 1b). Model development and benchmarking leveraged a subset of 76 million cells from 450 in-house and public sections, which was partitioned into training, validation and test sets at the level of whole tissue sections (Methods; data split in Fig. S2d). Publicly available tissue sections were reserved for testing, ensuring that every benchmark was performed on sections unseen during training. We additionally release a model trained on the full 141 million cell corpus for future use (Code Availability).

Once trained, SIGMMA supports three bidirectional applications within a single model, starting from either H&E images or ST data (Fig. 1c). First, because H&E and ST occupy a shared representation space, a query H&E region can search a reference ST atlas to retrieve molecularly and morphologically matched tissue regions without task-specific training, and conversely an ST query can retrieve matching histology (Fig. 1c, left). Second, from routine histology alone, SIGMMA produces molecularly informed representations from which gene expression and both visible and histologically hidden multicellular niches can be inferred without ST (Fig. 1c, middle). Finally, applied to unseen ST data, SIGMMA represents each cell across micro-, meso-, and macro-scales, resolving immediate cell-to-cell neighborhoods, local microenvironments, and broader anatomical structures informed by paired histological morphology (Fig. 1c, right).

### SIGMMA enriches histology with molecular information through linking H&E to spatial transcriptomics

After pretraining, we benchmarked SIGMMA against existing methods on four downstream tasks, grouped into two themes. The first theme relates to SIGMMA’s ability to connect histology to molecular state, specifically whether H&E and ST measurements from the same tissue are correctly linked (Fig. 2a). The second theme involves determining whether H&E representations learnt by SIGMMA successfully capture molecular information, cellular morphology, and multicellular tissue context (Fig. 2b-c, Fig. S3). For a fair comparison, every method used the same pathology foundation model as a backbone, UNI2-h^42^, to read the H&E images. All baselines and SIGMMA were trained on the same training sections as SIGMMA and evaluated on the same 55 tissue sections not seen during training (Data split shown in Fig. S2d). The baselines included a pathology foundation model, UNI2-h^42^, and four existing multimodal models that link histology to molecular state, including CLIP^82^, PLIP^44^, BLEEP^83^, OmiCLIP^84^, or models that are specifically designed to predict gene expression from histology, including ST-Net^80^, HisToGene^81^, and DeepPT^56^ (Methods).

**Fig. 2.**
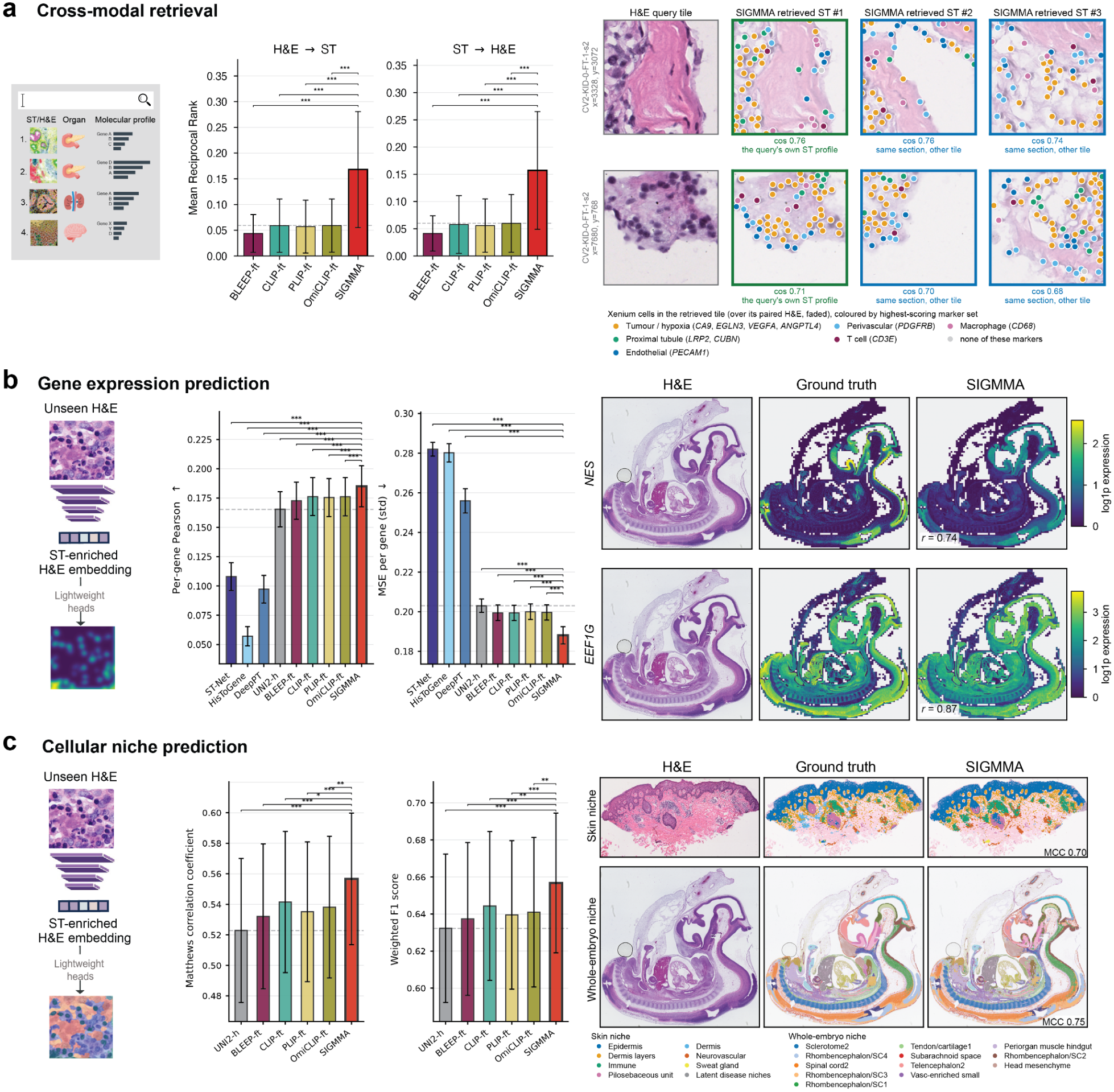
Benchmarking of SIGMMA against existing methods. a, Cross-modal retrieval in 55 held-out sections (102,363 tiles), with each tile queried against all tiles of the other modality. Left, mean reciprocal rank (MRR); dashed line, best baseline. SIGMMA: 0.168 (H&E→ST) and 0.157 (ST→H&E), versus ≤0.060 for baselines; differences from OmiCLIP-ft, 0.109 (95% CI 0.089–0.129) and 0.097 (0.079–0.115). Right, two ccRCC queries and their top-three SIGMMA matches, taken from SIGMMA top-1 hits that the baselines ranked lowest. **b,** Prediction of 94 spatially variable genes in 33 held-out Xenium 5K sections from seven tissues (53,328 fields of view, ∼9-µm resolution). Middle, per-gene Pearson r and standardized MSE; dashed line, UNI2-h. SIGMMA: r = 0.185 versus 0.057–0.176, and MSE = 0.188 versus 0.199–0.282. Versus CLIP-ft, Δr = 0.009 (95% CI 0.005–0.013) and ΔMSE = −0.011 (−0.016 to −0.007). Right, measured and predicted NES and EEF1G in a held-out whole-embryo section (the two genes with the highest r there). r = 0.74 and 0.87 for SIGMMA, versus 0.70 and 0.85 for UNI2-h. **c,** Niche and cell-type prediction in 16 held-out sections: skin niches (n = 6), whole-embryo niches (n = 4) and ccRCC cell types (n = 6). Left, Matthews correlation coefficient (MCC) and weighted F1; dashed line, UNI2-h. SIGMMA: MCC 0.557 versus 0.523–0.542, and weighted F1 0.657 versus 0.632–0.644. Right, ground-truth and predicted maps for a skin section (MCC 0.70 versus 0.69 for UNI2-h) and the embryo section from b (0.75 versus 0.71). Bars show mean ± s.d. **(a)** or mean ± s.e.m. **(b, c)** across sections; n = sections. Statistics: two-sided paired t-test versus SIGMMA, Bonferroni-corrected within each panel (4, 8 and 5 comparisons). CIs are for paired differences. -ft, each method fine-tuned with the indicated objective.

To test whether SIGMMA connects tissue morphology to molecular state, we first asked whether an H&E image could retrieve the corresponding ST profile and vice versa. Given a query region of H&E, we asked SIGMMA to find the matching ST profile amongst all regions in the held-out tissue sections, and vice versa from ST to H&E. In machine learning, this task is known as cross-modal retrieval. As expected, in representative H&E queries from a held-out ccRCC section, SIGMMA predicted the top-ranked match to be the matching ST profile from the same region, and the next top-ranked matches came from morphologically similar tiles in the same section (Fig. 2a, right), suggesting that SIGMMA captures local tissue features shared across modalities beyond section identity alone. Across all 55 test sections (102,363 tiles of 128 × 128 um from 13 tissues), we quantified retrieval accuracy as the mean reciprocal rank (MRR), the mean over queries of the reciprocal of the rank at which each query’s own paired profile was retrieved^85–87^. Quantification revealed that SIGMMA’s retrieval accuracy was nearly three-fold higher than that of any other method tested (Fig. 2a, left), from H&E to ST and from ST to H&E alike, with MRRs of 0.168 and 0.157, respectively, compared with 0.059 and 0.060 for the strongest baseline (paired t-test across sections, p ≤ 3.1 × 10⁻¹⁴, Bonferroni-corrected). To assess retrieval performance using additional metrics, we also evaluated Recall at 1% and Recall at 10%. SIGMMA achieved the highest recall at both thresholds in both directions (Fig. S12).

We next asked whether SIGMMA allows gene expression to be predicted from H&E alone (Fig. 2b). To ensure direct comparability across a shared gene panel, we evaluated the 33 of 55 held-out sections that were profiled with the Xenium 5K panel—the only multi-tissue panel in our cohort—across seven tissues. As targets, we used all 94 of 3,132 measured genes that passed three filters (detection in ≥70% of sections; Moran’s I ≥ 0.05 in ≥50% of those; mean log1p expression ≥ 10⁻⁴; Methods), following previous histology-to-expression benchmarks^88–90^. Expression was predicted independently across all 53,328 FOVs at near-single-cell resolution (∼9 µm) and stitched into whole-section maps to assess how well global spatial organisation was preserved (Methods). Using unseen H&E alone, SIGMMA produced predicted gene expression maps which recapitulated the spatial patterns of individual genes across the whole section observed from ST data of the same FOV, such as *NES* (Pearson correlation r = 0.74) and *EEF1G* (Pearson correlation r = 0.87) (Fig. 2b). Quantification revealed that SIGMMA performed best overall (Pearson correlation r = 0.185; MSE = 0.188). Relative to the strongest baseline, CLIP-ft, SIGMMA increased Pearson correlation r by 0.009 (95% CI 0.005-0.013; p = 5.4 × 10⁻⁴, Bonferroni-corrected) and reduced MSE by 0.011 (95% CI 0.007-0.016; p = 4.9 × 10⁻⁵, Bonferroni-corrected)

We next evaluated whether SIGMMA’s H&E representations capture tissue organisation at two levels that pathologists routinely assess. First, at the level of individual cells, we evaluated the model’s ability to detect and outline every nucleus on a public dataset of H&E images manually annotated by experts^91^, evaluating performance using an independent framework, EVA^92^, to assess pathology foundation models. For this segmentation task, SIGMMA achieved the highest aggregated Jaccard index (AJI)^93^ (0.476 ± 0.010; UNI2-h 0.463 ± 0.008) and panoptic quality (PQ)^94,95^ (0.406 ± 0.011; UNI2-h 0.392 ± 0.011), reported as mean ± s.d. across five random seeds following the EVA framework^92^ (Fig. S13). In this benchmark, the other evaluated models did not show comparable improvements over UNI2-h, suggesting that the gain was not shared by all models trained with ST supervision. Secondly, at the level of multicellular organisation, we asked whether SIGMMA’s H&E representations could predict tissue niches annotated from ST data (Fig. 2c). We used three in-house Xenium cohorts with per-cell ground-truth labels: human skin (8 niche categories, e.g. epidermis, dermis layers, pilosebaceous unit, neurovascular; 6 held-out sections from 5 donors), a whole human embryo (100 anatomical niches; 4 held-out sections from one Carnegie stage 17 embryo) and ccRCC (10 niche categories; 6 held-out sections from 4 patients) (Methods). Across all 16 sections, SIGMMA agreed best with the ground truth: Matthews correlation coefficient (MCC)^96,97^ 0.557 and weighted F1^98^ 0.657. The gains were significant against every baseline (two-sided paired t-test across sections, P = 1.3 × 10⁻⁴ to 0.014). Together, these results show that SIGMMA’s alignment of histology ST improves what can be read from H&E across levels of tissue organisation, from individual nuclei to multicellular domains, as well as providing molecular information to inform H&E analysis.

We next asked which components of SIGMMA contributed to its performance across these tasks. To assess the contribution of individual model components, we performed a series of ablation studies (Fig. S13). Removing the cell graph or the hierarchical multi-scale design reduced cross-modal retrieval performance by 21% and 6%, respectively, as measured by MRR. Fine-tuning the image encoder consistently improved performance across all four tasks.

### SIGMMA retrieves molecularly matched niches across patients, diseases, and development

A key potential application of shared H&E-ST representations is query-by-example. A pathologist could select a region of interest on an H&E slide and search large tissue collections for similar regions, without specifying in advance the cells or gene programmes that define it. As SIGMMA’s H&E representations are informed by molecular state, we went beyond retrieving matches based on tissue appearance alone. We tested cross-section retrieval using TLS and used paired ST data to assess the cellular composition of retrieved regions and characterise spatial variation in gene expression. TLS are lymphoid aggregates that form at sites of chronic inflammation, including tumours^27,99,100^ and rejecting allografts^101–104^. They range from loose T cell or B cell clusters to organised three-dimensional follicles with germinal centres. Their presence and maturity are associated with prognosis and response to immune checkpoint blockade across cancers^105–108^. TLS can also generate antibody-producing plasma cells^28^. However, H&E alone does not directly measure the molecular states of TLS-associated cells.

We used previously annotated TLS-associated regions from six ccRCC sections analysed by Akbarnejad et al^6^. We selected 176 H&E FOVs from one annotated TLS region as the query and searched 449 reference sections, excluding the query section (Fig. 3a). These sections belonged to the 76 million cell paired H&E–ST corpus assembled for SIGMMA training. Using SIGMMA macro, ranking the 449 reference sections by the mean similarity of their ten highest-scoring regions placed all five annotated TLS-bearing references within the top 36 (ranks 9, 12, 13, 25 and 36; Fig. 3b). All five ranked within the top 33 at micro and top 32 at meso (Fig. S7a–b). SIGMMA also successfully recovered more TLS-associated regions than UNI2-h at every scale (Fig. 3c, Fig. S7c-d). In a representative section, retrieved regions concentrated around a lymphoid aggregate. There, paired ST showed colocalised CD4^+^ and CD8^+^ T cells, B cells, and plasma cells, consistent with TLS identity (Fig. 3d; Fig. S7e,f). We also observed that retrieved FOVs extended beyond the annotated TLS aggregates. As each reference region carries paired ST data, we could examine the cells within these additional matches at single-cell resolution. Plasma cells, in particular, extended beyond the lymphoid aggregates (Fig. 3e and Fig. S7h-i).

**Fig. 3.**
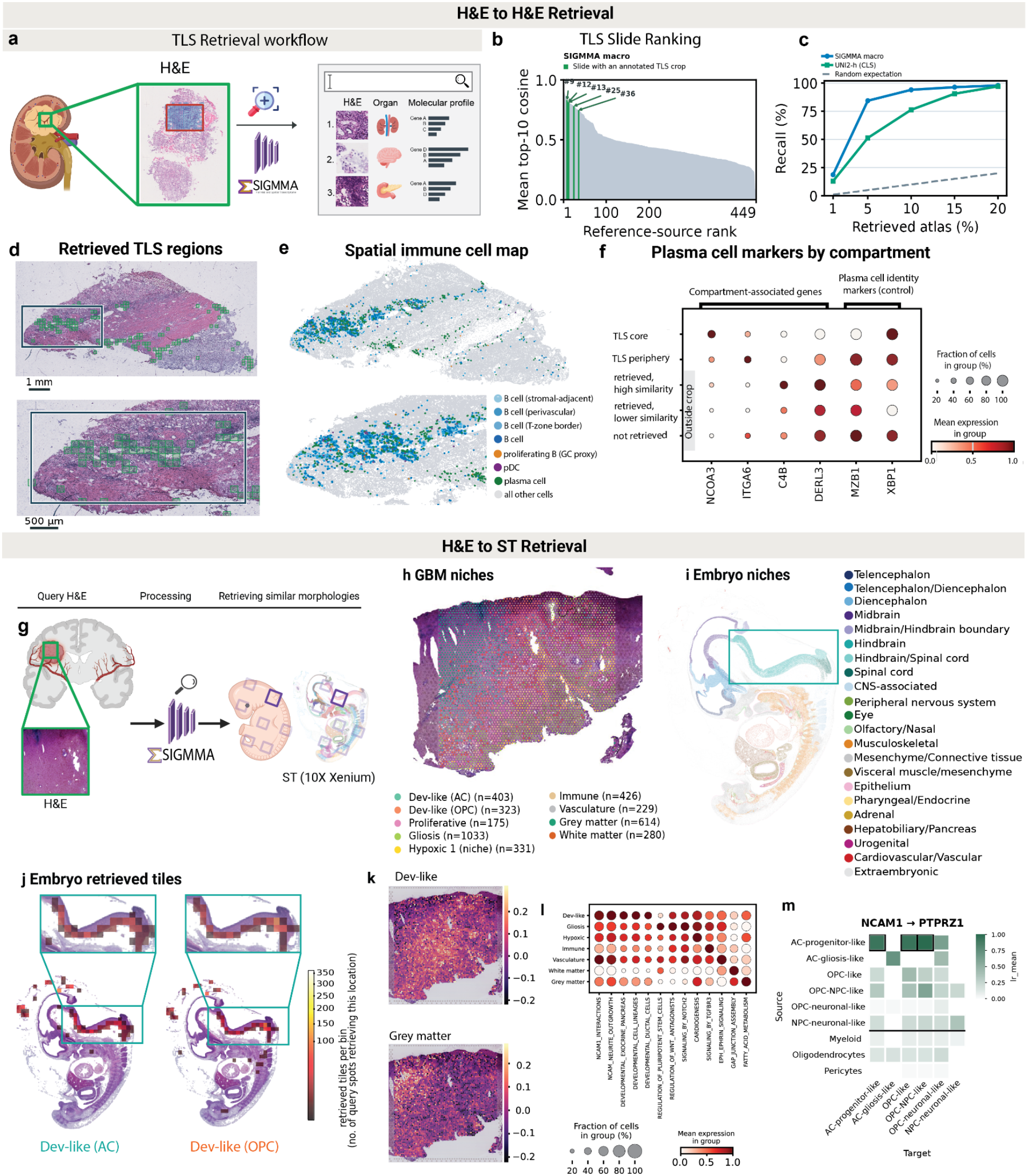
SIGMMA enables molecular interpretation of histology through tissue retrieval. **a.** Workflow for querying an H&E atlas using a region of interest and retrieving similar tissue regions with associated organ and molecular information. **b.** 449 reference sections ranked by mean top-10 cosine similarity using SIGMMA macro embeddings; green lines indicate slides containing annotated tertiary lymphoid structures (TLSs). **c.** Recall of annotated TLS-crop tiles as a function of the proportion of the atlas retrieved, comparing SIGMMA macro with UNI2-h (CLS) and random retrieval. **d.** Retrieved tiles (SIGMMA macro; global top 1%) overlaid on an H&E section (green boxes), with an enlarged view below. **e.** Corresponding spatial distributions of B-cell populations, plasmacytoid dendritic cells and plasma cells. Coloured cells map to tiles retrieved by SIGMMA macro at a global 5% budget; other cells are grey. **f.** Expression of differential expression (DE)-selected compartment-associated genes alongside *MZB1* and *XBP1* identity controls in one of the annotated sections, periphery and outside-aggregate compartments. Outside cells are divided by SIGMMA macro retrieval status and similarity (global 5% tile budget). Dot size indicates the fraction expressing each gene; colour shows mean normalized log-expression including zeros, scaled per gene across the five compartments. **g**. Schematic of the H&E-to-spatial transcriptomics (ST) retrieval framework in GBM. **h.** Spatial distribution of GBM niches overlaid on a representative H&E-stained tumour section. Colours indicate niche assignments; *n* denotes the number of Visium spots assigned to each niche. **i.** Anatomical annotation of the Carnegie stage 17 human embryo based on spatially resolved, manually curated cell annotations. Colours represent distinct embryonic anatomical regions. The turquoise box highlights the neural tube region. **j.** Spatial distribution of embryonic tiles retrieved by the developmental-like astrocyte-like (Dev-like AC) and oligodendrocyte progenitor-like (Dev-like OPC) GBM niches. Retrieval density represents the number of distinct GBM query spots retrieving each embryonic tile. Insets show magnified views of the corresponding anatomical regions. **k.** Gene signatures derived from embryonic regions retrieved by Dev-like, and grey-matter GBM niches were scored across Visium spots in the original GBM tissue section. Colours indicate signature scores. **l.** Dot plot showing selected Reactome biological programmes across embryonic cells retrieved by different GBM niches. Pathway activities were quantified using AUCell following metacell aggregation to mitigate Xenium expression sparsity. Dot size represents the fraction of cells in each group displaying the corresponding programme, and colour indicates mean programme activity. **m,** Representative ligand–receptor interactions inferred using LIANA+ from spatially resolved GBM Xenium data (343,678 cells, 18 cell types). Heatmaps show interaction scores (lr_mean) between source (rows) and target (columns) cell states for *NCAM1*→*PTPRZ1*. Black outlines highlight selected interactions involving developmental-like tumour states and their microenvironment. Horizontal lines separate malignant tumour states from non-malignant cell populations. Colour intensity represents predicted interaction strength, with independent scales for each ligand–receptor pair.

We therefore compared plasma-cell expression in this representative section, across compartments defined by proximity to lymphoid aggregates and, outside them, by SIGMMA macro retrieval status and similarity. Plasma cells across these compartments expressed *MZB1* and *XBP1*. Differential expression (DE) analysis across all 3684 measured genes identified enrichment of *ITGA6* and *CD38* in the aggregate periphery alongside *DERL3* and *C4B* in the outside-aggregate, retrieved high-similarity compartment, relative to the other eligible compartments combined (Fig. 3f). Section and scale specific results are shown in Fig. S7p–r). SIGMMA retrieved regions using H&E alone, and matched ST revealed spatially associated variation in plasma-cell gene expression within these regions.

Beyond searching histology collections, shared H&E-ST representations allow histology to be used to query ST reference datasets directly. This would enable the large publicly available spatial atlases of development, health and disease to be compared with routine histology images and learn molecular and anatomical annotations without molecular profiling of the query tissue. We applied this concept to relate tumours to their developmental counterparts. A feature of many cancers is that they reactivate gene programs from embryonic development, termed oncofetal reprogramming, which can affect both tumour cells and the microenvironment in which they reside^33,109^. In GBM, tumour cells adopt transcriptional states resembling neurodevelopmental cell types^110,111^, and these tumour cells are organised into niches that follow a spatially patterned trajectory from such developmental-like states towards states defined by glial injury responses and hypoxia^31,112^. To test SIGMMA’s ability to resolve this, we queried an unseen H&E section from GBM against a ST reference of an intact human embryo at Carnegie stage 17 (45,542 FOVs and 4.4 million cells from 20 Xenium sections; Fig. 3g)^13^. Spatial domains in GBM were defined independently of SIGMMA by applying cell2location^113^ to paired spot-resolution ST data (Fig. 3h; Methods) ^31^, and up to 300 FOVs per spatial domain were used as queries. Each query H&E FOV from GBM retrieved its 20 most similar regions to the human embryo dataset, without restriction to any tissue or section. Retrievals from H&E FOVs corresponding to developmental-like niches converged on the central nervous system, with the hindbrain, rostral spinal cord and midbrain-hindbrain boundary ranked the highest, whereas non-neural tissues ranked lower (Fig. 3i,j; Fig. S8c). Relative to the composition of the reference, hindbrain was enriched approximately 13-fold (log2 enrichment 3.73 and 3.76) for developmental-like niches, with log2 enrichment for other tissues not exceeding 1.4 (Fig. S8d). This matching of developmental-like niches to the human developing hindbrain was replicated in a second, independent tumour (Fig. S8e). SIGMMA matched other annotated spatial domains matched to different, yet biologically plausible human embryonic tissues. For example, the hypoxic niche retrieved embryonic microvasculature (log2 enrichment 3.82) over hindbrain (log2 enrichment 0.80) whereas gliosis and grey-matter niches had no single dominant match, which is expected given the absence of these structures in the Carnegie stage 17 embryo.

Each retrieved embryonic region carries both H&E and paired ST data, thus we asked whether retrieval also linked molecular features between GBM and human development. From human embryo FOVs retrieved by SIGMMA using GBM as a query, we calculated the gene programs derived from Xenium 5000-plex profiling of FOVs of the human embryo. The gene programs identified in the retrieved embryonic regions showed elevated activity in Visium spots belonging to the corresponding GBM niches, recapitulating their spatial organisation (Fig. 3k). Reactome pathway activities quantified using AUCell^114^ in retrieved human embryonic FOVs correlated with those in the matching tumour niches (Pearson r = 0.471; Fig. S8f). To identify the molecules underpinning this matching, we examined individually enriched genes and gene programs, finding that human embryonic FOVs retrieved by developmental-like spatial domains in GBM were enriched for programmes of neural development, cell adhesion and neurite outgrowth, including *NCAM1*-mediated interactions^115–117^. Comparatively, FOVs retrieved by the gliosis spatial domain were instead enriched for *NOTCH2* signalling^118^ (Fig. 3l). To examine the cell-cell communication underpinning the spatial domains matched between human neurodevelopment and GBM, we performed ligand-receptor analysis^119^ of newly generated Xenium 5000-plex data from GBM tumour tissue of the same patient (343,678 cells, 18 cell types; Methods). In this independent analysis, we detected *NCAM1–PTPRZ1* signalling among the strongest interactions (4th of 702 interactions) received by developmental-like tumour cells, sent by both malignant cells and oligodendrocytes (lr_mean 1.00, 0.93 and 0.93; permutation P < 0.001). We also found *APP–NOTCH2* among the strongest received by gliosis-like tumour cells (5th of 702 interactions, lr_mean 0.72, Fig. 3m; Fig. S9). Thus, using histology of GBM alone, without predefined markers and using independent ST datasets as validation, SIGMMA linked developmental-like GBM niches to human embryonic neural tissue and identified the developmental gene programmes they resemble.

### SIGMMA predicts lineage biomarker loss from routine histology to stratify survival in kidney cancer

H&E is acquired for almost every tumour whereas spatial transcriptomics is not. We therefore asked whether gene expression predicted by SIGMMA from routine H&E slides could support clinically relevant tasks. We addressed this in ccRCC, the most common form of kidney cancer, sporadically arising from proximal tubular epithelium^120^ and following a well-defined evolutionary path. Loss of the short arm of chromosome 3p removes one copy of the hypoxia sensor gene, *VHL*, alongside other tumour suppressor genes, which, together with disinhibited hypoxia-inducible factor (*HIF*) activity and subsequent driver events, shape tumour evolution^121,122^, the high vascularised and immunogenic microenvironment characteristic of ccRCC^123^and its clinical behaviour^124^. We focused on two genes with roles in ccRCC pathology. The first is *CA9*, encoding carbonic anhydrase IX, is a direct target of *HIF*-driven hypoxic signalling and is used clinically to support a diagnosis of ccRCC^125,126,127^. The second is *PAX8*, a transcription factor that specifies and maintains kidney epithelial identity^128,129^ and is routinely used to establish the renal origin of tumours^130,131,132^. In ccRCC, *PAX8* is considered as an oncogene downstream of VHL loss^130,131^ ^130,133^. For each gene, we trained a predictor on SIGMMA’s H&E representations using our ccRCC spatial transcriptomics data (Fig. 4a). We then applied it to independent 519 H&E slides from The Cancer Genome Atlas kidney renal clear cell carcinoma cohort dataset (TCGA-KIRC)^134^.

**Fig. 4.**
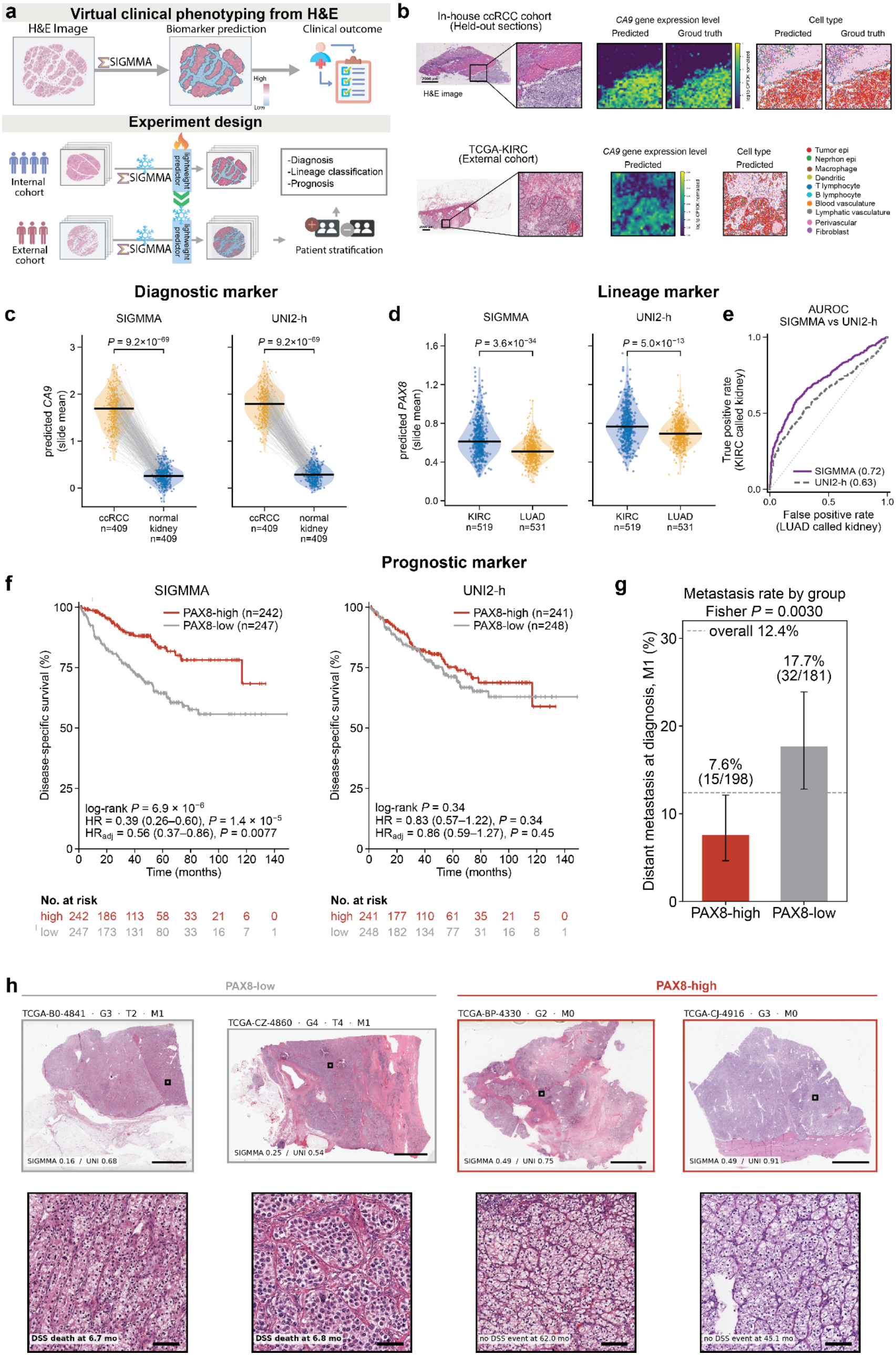
SIGMMA enables virtual phenotyping of ccRCC patients. **a.** Overview of H&E-based virtual phenotyping and experimental design using frozen image encoders. A linear predictor trained on frozen encoder embeddings in the in-house ccRCC Xenium cohort (18 sections) is applied without retraining to TCGA. **b.** Spatial prediction of ccRCC biomarkers from H&E images. Predicted *CA9* expression and cell type on a held-out in-house section (versus Xenium; per-cell Spearman r = 0.65) and a TCGA-KIRC slide. Scale bars, 2,000 µm. **c.** Prediction of *CA9* expression distinguishes ccRCC tumours from normal kidney tissue. Predicted CA9 in paired ccRCC and normal kidney sections (n = 409 patients); lines link pairs. *P* value from Wilcoxon signed-rank test. **d.** SIGMMA predicted higher *PAX8* expression in ccRCC (TCGA-KIRC, n = 519 slides) than in lung adenocarcinoma (TCGA-LUAD, n = 531 slides). *P* value was calculated using the Mann–Whitney U test. **e.** SIGMMA captured renal lineage identity through predicted *PAX8* expression, distinguishing ccRCC from lung adenocarcinoma with an AUROC of 0.72 (95% CI 0.69–0.75), compared with 0.63 (95% CI 0.60–0.66) for UNI2-h (paired bootstrap P < 0.001). **f.** Disease-specific survival (DSS) stratified by predicted *PAX8* using SIGMMA and UNI2-h. DSS by median-split predicted *PAX8* (n = 489; 109 deaths). Log-rank test; HR_adj_, Cox adjusted for age and AJCC stage (n = 486). **g.** Associations of predicted *PAX8* with distant metastasis and clinicopathological characteristics. M1 at diagnosis by SIGMMA *PAX8* group (n = 379). Error bars, Wilson 95% CI; dashed line, overall rate. Fisher’s exact test. **h.** Representative *PAX8*-low and *PAX8*-high tumours with grade, labelled with nuclear grade (G1–G4), AJCC pathological T category (T1–T4, primary tumour extent) and M category (M0, no distant metastasis; M1, distant metastasis at diagnosis), together with the SIGMMA/UNI2-h predicted *PAX8* and DSS outcome.

We first asked whether spatially resolved gene expression prediction generalises across cohorts. In held-out sections from our cohort (leave-one-section-out; 733,137 cells from 17 sections), predicted *CA9* was enriched in tumour epithelium (Fig. 4b, Fig. S3c). Its predictions matched the spatial distribution of the measured transcripts (per-cell Spearman correlation = 0.65; detection of measured *CA9*-positive cells, AUROC 0.94). Across all 17 held-out sections, the mean held-out Pearson r was 0.43 (Fig. S3). In unseen whole-slide images from external TCGA-KIRC cohort (519 slides, 513 patients), the same model localised CA9 to tumour epithelium in whole-slide images it had never seen (Fig. 4b). In 409 patients with matched frozen tumour and normal kidney sections, predicted *CA9* was higher in the tumour section in every case (median 1.69 versus 0.26; paired Wilcoxon P = 9.2 × 10⁻⁶⁹; Fig. 4c). UNI2-h distinguished tumour from normal kidney equally well, suggesting that the morphological features associated with *CA9* expression are readily captured by both models. We next asked whether predicted *PAX8* captured renal lineage identity. We applied the SIGMMA predictor, without retraining, to slides of both ccRCC (TCGA-KIRC, *n*=519 slides) and lung adenocarcinoma (TCGA-LUAD, *n* = 531 slides), as this lung tumour does not express *PAX8*^135^. As expected, SIGMMA predicted *PAX8* expression to be higher in kidney tumours (Fig. 4d; Fig. S3a), ranking an unseen kidney slide above a lung slide in 72% of pairs (AUROC 0.72), compared with 63% for the same predictor built on UNI2-h (Fig. 4e).

We then took a further step to examine if predicted PAX8 varied in a clinically meaningful way within ccRCC. We hypothesised that weaker expression of renal epithelial identity, indicated by reduced predicted *PAX8* expression^129^, might indicate tumours that have lost differentiation. For each patient, per-nucleus *PAX8* predictions were averaged per slide and then per patient, and tumours were split at the cohort median into predicted *PAX8*-high (n = 242) and -low (n = 247) groups. Supporting this hypothesis, in a TCGA-KIRC cohort of H&E images from 489 patients with at least 30 days of follow-up, SIGMMA revealed that low predicted *PAX8* expression has significantly shorter disease-specific survival than those patient tumours with high predicted *PAX8* (5-year DSS 64% vs 83%; HR_adj_ 0.56, *p* = 7.7 x 10^-3^, adjusted for age and AJCC stage, Fig. 4f left). UNI2-h was in agreement with SIGMMA for 374 out of 489 (76%) patients in assigning patient tumours based on predicted high or predicted low *PAX8* expression (Fig. S3b), however unlike SIGMMA, UNI2-h did not separate patients based on clinical outcome (HR_adj_ 0.86, p = 0.45, adjusted for age and AJCC stage, Fig. 4f right). Among the 115 patients assigned differently by the two models (Fig. S3b), those classified as PAX8-low by SIGMMA but *PAX8*-high by UNI2-h (n = 57) had a higher DSS death rate than those classified the other way (n = 58) (40% versus 10%; Fisher’s exact P = 2.3 × 10⁻⁴; Fig. S3b). This shows that, where the two models disagreed, the SIGMMA assignment tracked clinical outcome.

To understand the histological features associated with SIGMMA’s predicted *PAX8* expression patterns in ccRCC, we examined diagnostic slides from two patients in each predicted *PAX8* group, chosen at opposite ends of clinical outcome (Fig. 4h; selection criteria in Methods). Across the four tumours, assessed on the whole diagnostic section and on one automatically selected 0.6-mm field per section, the two tumours with high predicted *PAX8* retained the typical architecture of ccRCC, including nests of cells with clear cytoplasm separated by a delicate capillary network, and small, regular nuclei. Conversely, the two tumours with low predicted *PAX8* had largely lost this pattern. They appeared as solid sheets of cells with eosinophilic or granular cytoplasm, enlarged pleomorphic nuclei and prominent nucleoli, features of high WHO/ISUP grade^136^. In the same cohort, these tumours were also more than twice as likely to present with distant metastasis (17.7% versus 7.6%; *p* = 0.0030; Fig. 4g). These findings imply that SIGMMA is capable of reading routine H&E from different axes beyond morphology alone, by linking this to molecular state and axis of renal epithelial differentiation to clinical outcome.

### SIGMMA resolves visible and histologically hidden multiscale prognostic niches in kidney cancer

We next moved beyond predicting individual genes to asking whether SIGMMA could reveal how the organisation of cells, together with their molecular context, relates to clinical outcome. In ccRCC, tumours are classified with pathological scoring systems based on microscopic and anatomical features^137^, which report only the features designated as prognostically important by WHO guidelines. Other features, such as immune infiltrates, are readily visible on H&E but not routinely reported. Bulk transcriptomic signatures capturing immune infiltration and angiogenesis have been used to stratify tumours and predict therapeutic response^138–140^, but no tissue-based molecular markers are used in clinical practice. We hypothesised that SIGMMA representations, which combine molecular state and tissue morphology across scales, could identify prognostic tissue structures. These could include both features visible on H&E but not used in current classification and features not apparent from morphology alone.

We analysed 2,843,784 cells from 42 sections of nine treatment-naïve ccRCC patients, previously profiled by Xenium 5000-plex ST followed by H&E^6^ (Fig. 5a), using multiscale embeddings learnt from both modalities. At each scale, we performed unsupervised clustering and derived a gene program from the top 50 significantly upregulated genes in each cluster (adjusted P < 0.05). We then tested the association of each program with overall survival in TCGA-KIRC^134^ (Methods). Roughly half of all clusters from this analysis were significantly associated with overall survival (FDR < 0.05; HR 0.55–3.60; 5-year follow-up; Methods) at macroscale (90/184 clusters), mesoscale (FOV: 64 x 64 µm 99/198 clusters) and microscale (FOV: 32 x 32 µm, 81/172 clusters). Clusters with survival-associated hazard ratios in the same direction occupied contiguous territories of the embedding, rather than being scattered (Fig. 5b,c; Fig. S4a). We term these territories ’prognostic islands’, associated with better (B) or worse (W) survival. This yielded 10 prognostic islands at macroscale (3 x W, 7 x B), 11 at the mesoscale (3 x W, 8 x B) and 7 at the microscale (1 x W, 6 x B), respectively. Islands mapped back to defined regions of tumour or adjacent kidney (Fig. 5d,e), so that each patient could be described by the islands present in their tissue (Fig. 5f; Fig. S4c).

**Fig. 5.**
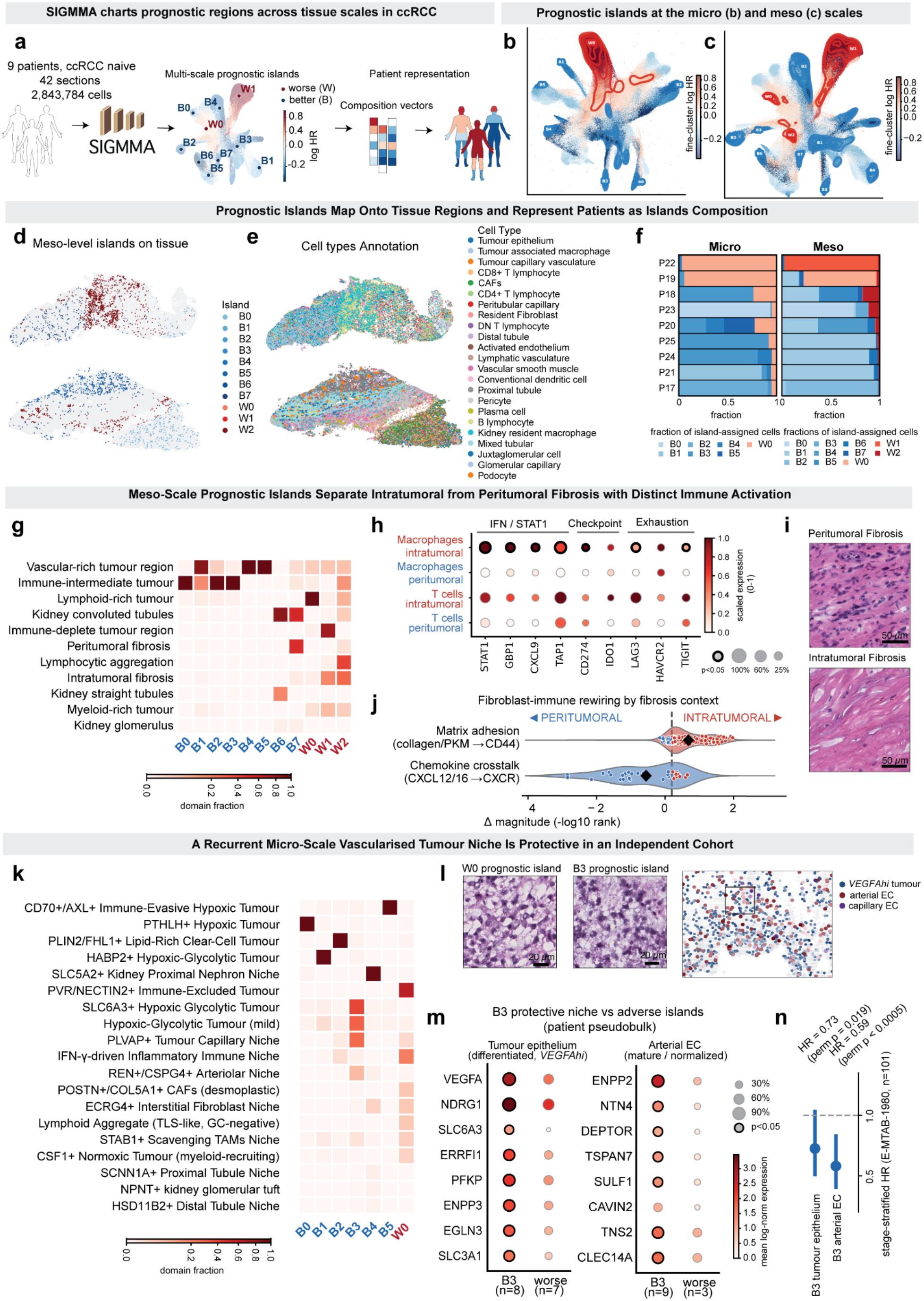
SIGMMA charts prognostic regions across tissue scales in ccRCC. **a.** SIGMMA learns spatial representations at three scales (micro, meso, macro) for 2,843,784 cells from 42 sections of nine treatment-naïve ccRCC patients. Gene signatures of high-resolution clusters in each embedding were scored against overall survival in TCGA-KIRC, and contiguous regions sharing a significant direction of effect were defined as prognostic islands (better, B, blue; worse, W, red). Each patient is then represented by its composition over these islands. **b, c.** Micro-scale (b) and meso-scale (c) SIGMMA embeddings coloured by cluster log hazard ratio (natural log; univariable Cox regression on overall survival in TCGA-KIRC). Log HR > 0 indicates an unfavourable association (HR > 1) and log HR < 0 a favourable association (HR < 1). Contours and labels mark prognostic islands. **d, e.** Meso-scale prognostic islands (d) and annotated cell types (e) on two representative sections. Cells outside islands are shown in grey. **f.** Patients represented as prognostic-island compositions at the micro (left) and meso (right) scales, computed on a 300,000-cell sketch. Bars show the fraction of each patient’s island-assigned cells in each island and reflect relative composition. **g.** Composition of independently annotated spatial domains within meso-scale prognostic islands. Colour indicates the fraction of island cells assigned to each domain. **h.** Expression of *IFN-γ/STAT1* response, checkpoint and exhaustion genes in macrophages and T cells from intratumoral versus peritumoral fibrosis. Cells were matched for sequencing depth between compartments. Dot size, fraction of expressing cells; colour, mean expression scaled per gene (0–1); black outline, P < 0.05 (Mann–Whitney U test on patient pseudobulks). **i.** Representative H&E images of peritumoral fibrosis from meso-scale island B7 (top) and intratumoral fibrosis from meso-scale island W1 (bottom). Scale bars, 50 µm. **j.** Change in fibroblast-to-immune ligand–receptor interaction strength between intratumoral and peritumoral fibrosis. Each dot represents a ligand–receptor pair between fibroblasts and immune cells. Pairs are grouped into matrix adhesion (collagen/*PKM*→*CD44*, 135 ligand–receptor pairs) and chemokine crosstalk (*CXCL12/CXCL16*→*CXCR*, 33 ligand–receptor pairs). Violins show the distribution of each group and diamonds the mean. Δ magnitude is the difference in −log₁₀ interaction rank (intratumoral minus peritumoral; LIANA+, cell numbers equalised between compartments, five subsamplings). Positive values indicate stronger interactions in intratumoral fibrosis and negative values stronger interactions in peritumoral fibrosis. **k.** Composition of independently annotated spatial domains within micro-scale prognostic islands. Colour indicates the fraction of island cells assigned to each domain. **l.** Representative H&E images of micro-scale islands W0 (left) and B3 (middle), and B3 on a representative section (right). The spatial map shows *VEGFA*-high tumour cells (n = 3,634), arterial endothelial cells (EC; n = 1,243) and capillary EC (n = 164). The boxed region marks the area shown in the B3 H&E image. Scale bars, 20 µm. **m.** Genes higher in B3 than in adverse islands in tumour epithelium (left) and arterial EC (right), from patient pseudobulks; n, number of patients. Dot size, fraction of expressing cells; colour, mean log-normalised expression; black outline, nominal P < 0.05 (Mann–Whitney U test). **n.** Hazard ratios of the B3 tumour-epithelium and B3 arterial-EC signatures for overall survival in E-MTAB-1980 (n = 101), from Cox models stratified by pT stage (error bars, 95% CI). HR < 1 indicates a favourable association. *P* values test the null hypothesis that the signature score is unrelated to survival within stage. Scores were permuted across patients 2,000 times and the stratified Cox model refitted each time. P is the fraction of permutations giving an HR at least as low as the observed one (one-sided, as B3 was defined as protective in the discovery data).

We next tested island signatures in independent cohorts. The first comprised 101 treatment-naïve patients with primary ccRCC treated by nephrectomy (E-MTAB-1980^141^; 22 with pT3–pT4 tumours, 12 with metastases at diagnosis; 23 deaths over a median follow-up of 67 months; Methods). Within tumour stage, the combined signatures of worse islands were associated with shorter overall survival at every scale (HR 2.14-2.19; permutation *p* = 0.016-0.023), and those of better islands with longer survival (HR 0.51-0.58; permutation *p* = 0.007-0.017; Fig. S5a). In advanced ccRCC, we used pre-treatment RNA-seq from 311 patients in CheckMate 009, 010 and 025 (181 nivolumab, 130 everolimus)^142^. Island signatures retained their direction of association with survival under everolimus (24 of 28 signatures; sign test P = 9 × 10⁻⁵) but not under nivolumab, and did not identify patients who benefited from nivolumab (AUC 0.44–0.49; Fig. S5b–e). This is consistent with islands capturing disease prognosis rather than response to checkpoint blockade. Islands composed almost entirely of tumour epithelial cells, such as *PTHLH+* hypoxic or *PLIN2/FHL1+* lipid-rich tumour, were largely patient-specific. In contrast, islands enriched for stromal, vascular or immune cells recurred across patients (Fig. S4b,d), and we therefore focused on the latter. Each scale partitioned the tissue differently. Macroscale embeddings (FOV: 128 x 128 µm) broadly separated tumour parenchyma from adjacent kidneys (Fig. S4b), whereas meso- and microscale islands resolved multicellular structures within the tumour, which we examined in turn.

At the *mesoscale* (FOV: 64 x 64 µm), islands resolved tumour regions that differed in vascularity, immune enrichment and fibrosis (Fig. 5g). Intratumoral fibrosis was enriched in adverse islands (*W1*, *W2*), whereas peritumoral fibrosis at the tumour edge contributed to the protective island *B7*. Fibroblasts from both locations lay along a shared trajectory from *NR4A1*+ resident fibroblasts through *LTBP2*+ intermediates to *POSTN*+ CAFs, without clear segregation by location. Only the late *POSTN*+ CAF end was enriched in intratumoral fibrosis (Fig. S6a). The compartments differed more markedly in immune content (27.7% vs 6.6% immune cells; Fig. S6b). Intratumoral macrophages expressed higher levels of interferon-γ response genes (*STAT1*, *GBP1*, *CXCL9*, *TAP1*), *PD-L1* and *IDO1*, and intratumoral T cells expressed higher levels of the exhaustion-associated genes *LAG3* and *TIGIT* (Fig. 5h). Fibroblast-to-immune interactions, pooled across receiver types (T cells, B and plasma cells, macrophages; Methods), were dominated by collagen/*PKM*–*CD44* matrix adhesion intratumorally and by CXCL12–CXCR4 chemokine signalling peritumorally (Fig. 5j). Intratumoral fibrosis thus resembles the extracellular-matrix-remodelling fibroblast–macrophage niche associated with poor prognosis that we recently described^69^, and matrix-producing CAFs have been linked to poor survival in ccRCC^143,144^. These data suggest that the prognostic associations of the two compartments reflect the immune communities they host, with intratumoral fibrosis retaining immune cells in an inflamed, immunosuppressive niche. The compartments were also distinguishable on H&E, with a cellular stroma at the tumour edge and dense, hypocellular collagen within the tumour (Fig. 5i). Here, SIGMMA links outcome to a visible histological feature that is not used in current grading.

At *microscale* (FOV: 32 x 32 µm), most islands were dominated by a single tumour or tubular epithelial state (Fig. 5k), while few islands spanned several domains. Among these, *B3* recurred in seven of nine patients (Fig. S4d) and combined hypoxic-glycolytic tumour with *PLVAP*+ capillary and *REN*+/*CSPG4*+ arteriolar niches (Fig. 5k). Arterial and capillary endothelial cells were enriched in B3 relative to the rest of the tissue in all eight patients with sufficient B3 cells (paired Wilcoxon P = 0.0078; Fig. S6c–e), and in situ B3 comprised tumour nests interleaved with arterial and capillary endothelium (Fig. 5l). Compared with adverse islands, *B3* tumour epithelium expressed higher levels of HIF targets (*VEGFA*, *NDRG1*, *EGLN3*) and *SLC6A3*^145,146^, indicative of a hypoxic and glycolytic state. *B3* arterial endothelium expressed *ENPP2*, *NTN4*, *DEPTOR*, *TSPAN7* and *CLEC14A*, genes associated with angiogenic remodelling^147–149^ (Fig. 5m). In E-MTAB-1980^141^, the *B3* arterial-endothelial gene program was associated with longer survival within tumour stage (HR = 0.59; permutation P < 0.0005). The *B3* tumour-epithelial program showed a weaker association in the same direction (HR = 0.73; permutation P = 0.019; Fig. 5n). *B3* thus localises the favourable angiogenic phenotype of ccRCC to a niche in which HIF-active tumour cells are organised around arterial vasculature. Unlike fibrosis, however, this niche is not apparent on H&E. *B3* and the adverse island *W0* both show nests of tumour cells with cleared, vacuolated cytoplasm and atypical nuclei, the typical histological appearance of ccRCC^150^ (Fig. 5l), and are distinguished by their cellular composition and gene expression rather than by morphology.

Together, these results show that SIGMMA embeddings, learned without survival information, organise ccRCC tissue into multicellular domains that carry prognostic information at the scale at which they are organised. These domains include features visible on H&E but not used in current grading, such as the location of fibrosis at the mesoscale, and features hidden from morphology, such as the vascularised B3 niche at the microscale, whose arterial endothelial program was prognostic in an independent cohort.

### SIGMMA recapitulates macroscale tissue architecture and histologically hidden microscale cytotoxicity niche in primary sclerosing cholangitis

Finally, we applied SIGMMA to primary sclerosing cholangitis (PSC), a chronic immune-mediated liver disease in which inflammation and scarring of the bile ducts progresses to cirrhosis, and for which transplantation remains the only definitive treatment^151,152^. We generated a new Xenium 5000-plex dataset from the explanted livers of four patients transplanted for PSC: four sections with paired H&E and approximately 1.5 million cells, resolved into 15 broad and 30 fine cell types including hepatocytes, cholangiocytes, Kupffer cells and hepatic stellate cells (Fig. S10a-b). To our knowledge this is the first single-cell-resolution spatial dataset of human PSC. Only livers scored by a pathologist as Ishak fibrosis stage 6 were included, denoting established cirrhosis, to increase the power to detect recurrent spatial domains across patients^153^.

The healthy liver is organised into lobules through which blood flows from portal tracts to a central vein, and gradients along this axis partition hepatocytes into functional zones^154,155^, with immune cells concentrating around the portal tracts^156^. In cirrhotic PSC liver this architecture is replaced by fibrous septa enclosing nodules of hepatocytes, and by a ductular reaction at the interface between portal tracts and parenchyma^157^, thought to be the principal site at which immune cells engage cholangiocytes and drive the inflammation underlying portal fibrosis^158^. The immune infiltrate is distinctive: CD8⁺ T cells are the most abundant tissue-resident lymphocytes in the PSC biliary tree, many producing IL-17^159^, and Th17 responses are more prominent than in the other major immune mediated cholestatic liver disease, primary biliary cholangitis (PBC), in which Th1 responses predominate^151,159,160^. Spatial profiling of mouse cholangitis models has described immune niches around injured bile ducts^161^, but human PSC studies to date have analysed histology and ST separately^162–164^. Because SIGMMA represents both modalities in a shared space, we asked whether it could relate pathological structures to the states of the immune cells within them, and reveal structures not apparent on routine examination.

We generated SIGMMA embeddings from the data at macroscale, mesoscale and microscale (Fig. 6a). At macroscale, SIGMMA recovered the architecture of the cirrhotic liver (Fig. 6b). Its spatial domains matched regions annotated independently by a liver pathologist on H&E, including bile ducts, the ductular reaction, portal vasculature (portal vein and hepatic artery), fibrous septa, lymphoid aggregates, hepatic sinusoids and lobular parenchyma (Fig. S10c, Fig. 6c). These spatial domains formed two compartments that correspond to the disrupted functional units of the liver. The portal/septal compartment comprises the portal tracts and fibrous septa in-between, containing bile ducts, vasculature, stroma, the ductular reaction and lymphoid aggregates. The intralobular compartment comprised the cirrhotic nodules enclosed by fibrous septae, featuring the lobular parenchyma and the hepatic sinusoids. Using the boundary between these compartments as a reference, we measured where each lymphocyte population was located. CD4⁺ T-cell subsets, including regulatory, Th17 and effector memory T cells, were consistently enriched on the portal/septal side in all four sections (median log2 enrichment −2.2, intralobular versus portal/septal), whereas NK cells showed the reciprocal pattern (median +2.2, 4/4 sections; Fig. 6d; Fig. S11a). Thus, while the portal-to-central axis that zonates the healthy lobule is disrupted in cirrhosis, lymphocytes in the PSC liver are segregated along a different axis, defined by the septa and nodules that replace it.

**Fig. 6.**
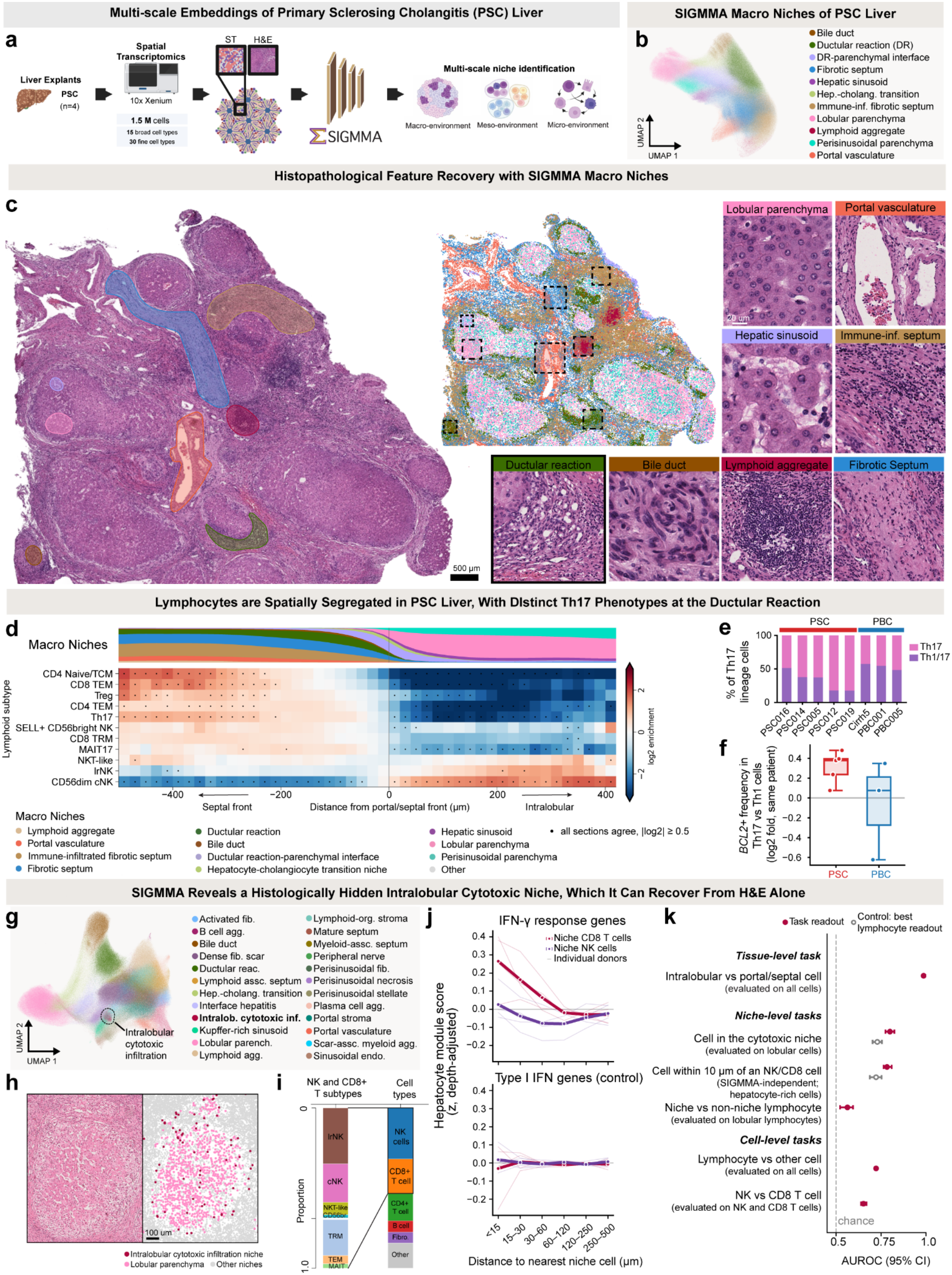
SIGMMA resolves multiscale niche architecture in primary sclerosing cholangitis liver. **a.** Study design. Four sections of liver from PSC explants (Xenium 5K, 1.5 M cells) were analysed with SIGMMA to learn macro-, meso- and micro-scale niche embeddings. Created in BioRender. Sun, J. (2026) https://BioRender.com/v668210 **b.** UMAP of macro-niche embeddings, coloured by macro niche. **c.** Histopathological recovery of macro niches in PSC. Left: H&E of one PSC section with manually annotated regions. Middle: the same section coloured by SIGMMA macro niche; dashed boxes mark the regions shown on the right. Right: H&E crops of those regions, each corresponding to a macro niche and a recognised liver structure. Crop frame colours match the annotated regions on the H&E. The black box outline highlights the ductular reaction niche. Scale bar, 500 µm (section). **d.** Lymphoid-subtype enrichment along the portal-to-lobular axis. The portal/septal front is the boundary between the portal/septal macro niches (bile duct, ductular reaction, portal vasculature and stroma, fibrotic septa, lymphoid aggregates) and the intralobular macro niches (lobular and perisinusoidal parenchyma, hepatic sinusoid); see Methods for the full lists. For each cell, a signed depth was computed as the distance to the nearest portal/septal macro niche minus the distance to the nearest intralobular macro niche, so that zero marks the interface, negative values lie within portal tracts or septa, and positive values lie within the parenchyma. Top: macro-niche composition in sliding windows (100 µm wide) along this axis. Bottom: log2 enrichment of each lymphoid subtype in the same windows, as the median across the four sections. Dots mark windows where all sections agree in direction with |log2| ≥ 0.5. **e.** Composition of the Th17 lineage per patient (scRNA-seq, Andrews et al. and Ramachandran et al.), as the proportion of CD4 T cells gated as Th17 (*CCR6*⁺ with *RORC*⁺ or *KLRB1*⁺, *CXCR3*⁻*TBX21*⁻) and Th1/17 (the same, with *CXCR3*⁺ or *TBX21*⁺), in PSC and PBC livers. **f.** Within-patient ratio of the percentage of *BCL2*⁺ cells among Th17 versus Th1 CD4 T cells (scRNA-seq), in PSC and PBC. Each point is one patient, with ≥10 cells of each state; boxes show median and interquartile range, whiskers the range. **g.** UMAP of micro-niche embeddings, coloured by micro niche. The intralobular cytotoxic infiltrate niche is circled. **h.** A lobular region shown in H&E (left) and by SIGMMA micro niche (right), showing the infiltrate of the cytotoxic niche within the lobular parenchyma. Scale bar 100 µm. **i.** Composition of the intralobular cytotoxic niche: cell types as a proportion of niche cells (right; <5% grouped as Other), and NK and CD8⁺ T subtypes as a proportion of subtyped cells of those two lineages (left). **j.** Expression score of IFN-γ-response genes (19 genes) and type I IFN genes (14 genes, control) in hepatocytes outside the niche, against distance to the nearest niche CD8 T cell or niche NK cell. Each curve excludes hepatocytes with a cell of the other lineage within 30 µm, since the two co-localise. Scores were z-scored within section and adjusted for genes detected per cell. Thin lines, individual sections (bins with <50 hepatocytes omitted); bold lines, mean across sections. **k**. H&E-only predictions on a section held out of SIGMMA training (DF1; prediction heads trained on the other three sections), as AUROC with 95% confidence intervals from a spatial block bootstrap (250 µm tiles); 0.5 is chance. Each row is one prediction task, evaluated on the cells indicated. Ground truth came from the spatial transcriptomics of DF1: compartments from macro niches, niche membership from the micro niche in g, and lymphocyte identity and lineage from expression-based annotation. Evaluation subsets (lobular cells, lymphocytes) were selected using the ground-truth labels. Filled points, the readout trained for that task; open points, the strongest control derived from the model’s lymphocyte readout on the same cells (the per-cell lymphocyte probability, or its mean within 10 µm; radii of 10–30 µm were tested). The SIGMMA-independent target (any NK or CD8⁺ T cell within 10 µm, in hepatocyte-rich tissue, defined as ≥50% hepatocytes within 50 µm) was defined from expression-based annotation and chosen by agreement with the niche. Intervals for the tissue and lymphocyte tasks are narrower than the markers.

We next tested whether SIGMMA could relate the state of a single cell type to the structures it occupies. We compared Th17 cells in ductular reaction domains (ductular reaction and ductular reaction-parenchymal interface) with Th17 cells in lymphoid domains separately resolved by SIGMMA in the same livers (lymphoid aggregate and immune-infiltrated fibrotic septum). Th17 cells at the ductular reaction expressed higher levels of anti-apoptotic gene BCL2 (log2 fold change 1.12, adjusted p = 0.004, higher in all three sections with at least 20 Th17 cells in each domain; Fig. S11c), which supports the survival programme sustaining tissue-resident lymphocytes during chronic inflammation^165–167^. TGFB3, linked to a pathogenic Th17 programme^168^, and IL3, which affects the Th17–Treg balance^169,170^, showed the same direction without reaching significance (log2 fold change 1.37 and 2.53, adjusted p = 0.15 and 0.66; Fig. S11c). Cholangiocytes predicted to receive SEMA4D (CD100) signalling from Th17 cells expressed genes consistent with a reactive cholangiocyte programme, including ITGB6, which is overexpressed by cells of the ductular reaction in human biliary cirrhosis^171^ (Fig. S11d). Ligand–receptor analysis predicted SEMA4D signalling from Th17 cells to PLXNB2, MET and ERBB2 on these cholangiocytes (specificity rank 0.024; Fig. S11e), a pathway previously implicated in cholangiocyte-Th17 crosstalk^172^ (Fig. S11e).

To examine whether the spatially localised *BCL2*+ state identified by SIGMMA is reproducible across patients we turned to independent single-cell RNA-sequencing data from PSC and PBC livers^17,173^. These dissociated single cell data cannot test domain localisation, instead we asked whether *BCL2* distinguishes Th17 cells from the other main CD4+ helper population, Th1 which in our data predominates in lymphoid domains. As expected from previous reports^151,159,160^, the type-17 lineage comprised a greater Th17 and smaller Th1/17 share in PSC than in PBC (median Th17 share 62.2%, range 45.8–78.9, n = 6, versus 46.0%, range 43.9–48.1, n = 2; Mann–Whitney p = 0.14). Because *BCL2* is detected in a minority of cells in dissociated data, we compared the proportion of *BCL2*⁺ cells between states within each patient rather than mean expression; both measures gave the same direction in every patient. *BCL2*⁺ cells were more frequent among Th17 than Th1 cells in all five PSC patients (median 1.7-fold, sign test p = 0.008; Fig. 6f). The *BCL2*+ Th17 states that SIGMMA located at the ductular reaction is therefore a reproducible feature of Th17 cells in the PSC liver.

In contrast to the portal/septal structures, which a pathologist can annotate, the intralobular enrichment of NK cells (Fig. 6d) had no histological counterpart. We therefore examined the microscale embeddings, in which SIGMMA resolved an intralobular cytotoxic infiltrate (Fig. 6g): scattered NK and CD8⁺ T cells distributed through lobules that appeared unremarkable on H&E (Fig. 6h). The infiltrate was present in all four livers, comprising 2.7–4.3% of intralobular cells, and was composed predominantly of NK cells (33%) and CD8⁺ T cells (30%), mainly lrNK, CD56dim cNK and CD8 TRM (Fig. 6i). NK and CD8⁺ T cells are major sources of interferon-γ (IFN-γ), which is elevated in PSC^174^. Hepatocytes within 15 µm of infiltrating CD8⁺ T cells showed increased IFN-γ-response gene expression, declining to baseline by 60 µm (+0.27 z at <15 µm; +0.23 near versus far after adjusting for local immune-cell density, 4/4 sections), whereas the increase near NK cells was smaller (+0.03) and type I IFN genes were unchanged (Fig. 6j). The effect held for response genes not expressed by neighbouring immune cells, such as *UBD*^175,176^ and *APOL1*^175^, excluding transcript spillover from adjacent cells (Fig. S11f). The infiltrate also colocalised with *CXCL16*⁺ sinusoidal endothelium, which increased from the portal/septal front into the lobule and marked central-vein-type LSECs in dissociated data, consistent with *CXCL16*-mediated retention of *CXCR6*⁺ resident lymphocytes^177^ (Fig. S11g–i).

Because the infiltrate niche is not readily visible to a pathologist, we finally asked whether SIGMMA could locate it from H&E alone. The model was given only the H&E of a section held out of training and was tasked with predicting cell labels defined from that section’s spatial transcriptomics (Fig. 6k). SIGMMA identified cells to the correct tissue compartment (intralobular vs portal/septal) (AUROC 0.99) and identified intralobular cells belonging to the cytotoxic infiltrate niche (AUROC 0.80, 95% CI 0.77–0.82;AUPRC 5.3-fold above prevalence; Fig. S11j). This was not just lymphocyte detection, niche prediction outperformed a control based on the model’s own lymphocyte predictions on the same cells (AUROC difference 0.070, 95% CI 0.056–0.085). This advantages remained for an independent target defined purely from gene expression, cells adjacent to NK or CD8⁺ T cells (0.061, 95% CI 0.045–0.081), indicating that the prediction captures more than local lymphocyte density. Among intralobular lymphocytes, H&E only weakly predicted niche membership (AUROC 0.56), and poorly distinguished NK from CD8⁺ T cells (AUROC 0.65). Routine H&E therefore reveals where this transcriptomically defined niche lies, but not which cells form it. SIGMMA could therefore be applied to direct targeted molecular profiling to the regions where it matters.

Together, SIGMMA related the pathological structures of the PSC liver to the immune cells within them. Lymphocytes segregate along the septa and nodules that replace the lobular axis, Th17 cells at the ductular reaction adopt a distinct *BCL2*⁺ state, and a cytotoxic infiltrate not identified on histology leaves an IFN-γ footprint on adjacent hepatocytes. Once learned from paired data, this infiltrate can be localised from routine H&E alone, bringing a niche discovered by spatial transcriptomics into reach of standard histology.

## Discussion

For centuries, pathologists have read tissue across spatial scales, zooming out from the nuclei and organelles within individual cells to the architecture of an organ, yet the molecular states that underlie histological assessment remain largely invisible through H&E staining alone. Here, we present SIGMMA, a deep learning model which learns shared representations from H&E and single-cell ST data across three nested, biologically grounded spatial scales. Our assessment of SIGMMA is based on a 76 million cell dataset of paired H&E and ST data, and we further release the full model trained on a corpus of 141 million cells across 17 tissues and 22 conditions spanning human development, physiological homeostasis and disease. SIGMMA is applicable from either modality, improving what can be read from H&E at the level of individual cells to multicellular spatial domains, retrieving tissue structures and shared molecular states across patients, tissues and developmental time. It successfully inferred the expression of clinically relevant diagnostic and prognostic genes in ccRCC, and went beyond this to resolve multiscale spatial domains associated with prognosis in ccRCC. Finally, it resolved immune organisation in the cirrhotic liver, including *microscale* spatial domains that would otherwise be invisible to manual microscopic assessment. Together, these results illustrate how a broadly trained, cross-modal foundation model interlinks ST data with routine histology to provide biological inference beyond what would be possible with either modality alone.

SIGMMA joins a rapidly growing set of approaches that connect histology to molecular measurements, each suited to different biological or clinical questions. Pathology foundation models provide invaluable, general representations of morphology^42,43,45,46^, and SIGMMA builds directly on one of them^42^. Virtual staining models can predict multiplexed protein expression at cellular resolution and are applicable to thousands of patients^62,63^. Models trained on paired H&E and ST data extend predictions to hundreds and even thousands of genes^73,75,77,80,84^. SIGMMA is capable of such tasks, but critically, it learns reusable multiscale representations, linking histology to cell-resolved molecular states and can draw inferences in both directions. This uniquely positions SIGMMA to support gene expression prediction from H&E images at single-cell resolution, FOV retrieval from either modality, and unsupervised discovery of multicellular structures at three hierarchical spatial scales. Our benchmarking revealed that cross-modal methods trained on the same paired H&E-ST dataset did not improve appreciably over unimodal pathology foundation models, whereas SIGMMA did, suggesting that single-cell resolved spatial data is paramount for how H&E is informed by molecular context. As SIGMMA is built on pretrained encoders that can be exchanged, advances in pathology and spatial foundation models^66–69^ can be transferred directly.

Retrieval by example, as has been implemented in image searches of pathology archives^46,178,179^, offers a way to interrogate tissue without pre-defining cells or genes in a biased manner. This has applications for supporting the diagnosis of rare or ambiguous cases, identifying comparable patients in research cohorts or capturing similar histopathological mechanisms for drug repurposing. SIGMMA extends retrieval tasks in two complementary ways. It facilitates matches in a molecularly informed space without necessitating further ST profiling and, in paired H&E-ST reference datasets, each match carries ST that can be used to explain what was retrieved. Using a validated TLS region^6^ from ccRCC as a query, SIGMMA prioritised sections containing lymphoid aggregates, and went a step further to identify plasma cells and resolve their spatially informed molecular heterogeneity. Beyond solid tumours where TLS maturity is associated with prognosis and response to immunotherapy^27,105–108^, this is particularly relevant for ccRCC where evidence supports the ability of TLS to generate antibody-producting plasma cells *in situ*^28^. Whereas plasma cells with distinct states look identical on H&E, SIGMMA resolves this transcriptional heterogeneity, only requiring ST data to validate our findings. Further extending the applications into dissecting tumour biology, SIGMMA illustrated the concept of oncofetal reprogramming, in which tumours reactivate gene programs observed during embryonic development^33,109^. Querying H&E sections of developmental-like spatial domains in GBM, which were defined independently from paired ST data^31,112^, resulted in mapping to hindbrain and associated neurodevelopmental niches within a human embryo ST reference^13^. In this way, cross-modal retrieval allows the growing collection of spatial reference atlases^12,15,16,180^ to be queried directly from routine histology to identify shared developmental, physiological or pathological mechanisms across tissues and contexts without necessitating further ST profiling.

Predicting gene expression from H&E allows molecular readouts to be applied to large, archived tissue banks of clinical cohorts with clinical follow-up data available, in which molecular profiling at scale would be both impractical and infeasibly expensive. Although SIGMMA outperformed other methods in gene expression prediction from histology, all methods, including SIGMMA, exhibit modest performance, reflecting the difficulty of inferring individual transcripts from unseen tissue morphologies. Nevertheless, our analysis of ccRCC showed that predicted gene expression can carry clinically meaningful information. *CA9*, a canonical HIF target induced after loss of *VHL* ^126,127,181^, was localised to tumour epithelium in an independent, unseen cohort. Similarly, *PAX8* expression predicted by SIGMMA recapitulated the known expression pattern of the renal lineage identity marker^131,132,135^, but its low expression within tumours was associated with high nuclear grade, shorter disease-specific survival and more frequent metastasis in a historical cohort, a distinction not made by the same predictor built on a unimodal pathology foundation model. *PAX8* is considered a lineage factor required for oncogenic signalling in ccRCC^130,133^. Our results support the notion that predicted *PAX8* expression may indicate transcriptional similarity to renal epithelial identity; and loss of lineage identity is a ubiquitous property of tumour progression and therapeutic resistance^182^, and regions of low predicted *PAX8* expression in our ccRCC cohort were enriched for histological features associated with the worst clinical outcomes^136,183^. Earlier tissue markers, such as *CA9*, lost prognostic value when nuclear grade was taken into account^184^, and instead, prognosis in localised ccRCC is estimated from clinicopathological scores rather than molecular markers, albeit recent trials have begun incorporating and validating tumour transcriptional profiles into clinical decision making^138^.

Beyond the prediction of individual genes, SIGMMA’s multiscale representations organised tissue into multicellular domains informed by molecular context. In ccRCC, linking these domains to outcome revealed prognostic islands: contiguous regions of the embedding whose gene programs were associated with survival and reproduced in an independent cohort, although no survival information was available to SIGMMA during training. At the *mesoscale*, SIGMMA separated fibrosis by its location, a feature visible on H&E but not part of routine grading. Fibrosis within the tumour, rich in interferon-stimulated macrophages and T cells with features of exhaustion, fell in adverse islands. This is consistent with the association of immune-rich, interferon-stimulated microenvironments with PD-L1+ myeloid cells, T-cell dysfunction and worse outcome in ccRCC^185,186,187–189^, and with the link between matrix-producing CAFs and poor survival^143^. Histological studies have associated intratumoral fibrosis with higher grade, necrosis and an immunosuppressive microenvironment, although not significantly with survival^190,191^. By contrast, fibrosis at the tumour edge fell in a protective island, akin to the tumour pseudocapsule, whose integrity and thickness are associated with longer survival^187–189^. Together, these observations suggest that the prognostic value of fibrosis depends on the immune community it hosts, which may explain why fibrosis alone has been an inconsistent marker. At the *microscale*, SIGMMA resolved a favourable niche, not apparent on H&E, in which HIF-active tumour cells lie adjacent to arterial endothelium. Angiogenic states have been associated with favourable prognosis^139^ and with response to VEGF receptor tyrosine kinase inhibitors in bulk transcriptomic analyses^140,192,193^, and SIGMMA localises this phenotype to a defined multicellular arrangement. Testing these domains alongside established prognostic factors such as grade and stage in larger cohorts will establish their added clinical value. More broadly, they suggest that models such as SIGMMA could yield tissue-based cellular and molecular markers to aid clinical decision making in tumours such as ccRCC, where such markers are not used in routine practice.

In the explanted livers of patients with PSC, SIGMMA related the structures that replace the liver’s healthy architecture to the states of the immune cells within them. Despite the cirrhotic transformation, lymphocyte populations remain organised relative to the pathological structures. At the ductular reaction, a recognisable histological structure thought to be the inflammatory nidus of portal fibrosis^158^, Th17 cells expressed a distinct signature, including enrichment for *BCL2*, compared with Th17 cells in the lymphoid-rich domains of the same livers; in independent single-cell data, *BCL2* likewise distinguished Th17 from Th1 cells in PSC. Beyond recognisable structures, SIGMMA’s microscale representations resolved a dispersed infiltrate of NK cells and CD8⁺ tissue-resident memory T cells within the lobule. This infiltrate was not readily visible on H&E and not captured by dissociation-based or spot-based studies of PSC^162,173^, yet it was accompanied by a localised IFN-γ response in neighbouring hepatocytes. This places a putatively active immune process in the hepatocyte compartment of a disease conventionally profiled through its bile duct pathology^151,159^. IFN-γ signalling may impair hepatocyte regeneration^194,195^ or limit fibrosis^196^. The response decayed within ∼60 µm, much shorter than the distances over which T cell-derived IFN-γ acts in tumours^197,198^, suggesting that cytokine signalling is tightly constrained in the liver; *CXCL16* on central-vein-type sinusoidal endothelium, which retains *CXCR6*⁺ resident lymphocytes^159,177^, may help to keep these cells within the lobule. Once learned from paired data, the infiltrate could be localised from H&E alone on unseen tissue, better than prediction from lymphocyte density alone, although its cellular composition could not be deconvolved. Because Ishak stage 6 explants represent end-stage disease, the infiltrate may reflect either ongoing injury or the residue of earlier activity. Applying the H&E-based readout to archival biopsies across fibrosis stages, after validation beyond the end-stage tissue in which it was trained, offers a route to establish whether it represents ongoing disease activity.

Several developments will extend models such as SIGMMA towards further biological discovery and, eventually, clinical application. First, SIGMMA currently operates on regions up to 128 µm, smaller than functional units such as glomeruli or hepatic lobules. Extending its hierarchy to whole slides, as pathology foundation models now do^45,46^, would capture organisation at the scale of entire tumours and organs. Second, the molecular layers that SIGMMA aligns with histology can be broadened. Imaging platforms are emerging that measure the whole transcriptome at single-cell resolution, removing the constraints of targeted gene panels. Multiplexed protein imaging^57,62–64^ would add a complementary layer. Proteins, rather than transcripts, are the functional effectors of cell state, their abundance correlates only partly with mRNA levels^199^, and the markers that guide treatment decisions in pathology are measured as proteins. Beyond expression, spatially resolved genotyping now maps cancer clones directly in tissue^200^, and spatial sequencing of T and B cell receptors maps lymphocyte clones within their microanatomical domains^201^. Aligning these layers with histology would allow models to relate clonal genotypes, such as the driver events that shape ccRCC evolution and how the tumour microenvironment shapes this^121,122,202^, or lymphocyte antigen or antibody specificity, to the tissue organisation they result in. Third, because SIGMMA requires only H&E at inference, it can be applied retrospectively to archival material from completed clinical trials, provided that it is prospectively validated and robust to differences in tissue processing and scanning between institutions^203,204^. Ultimately, H&E represents a “Rosetta Stone” of tissue biology. It is a universal record of tissue morphology that indirectly reflects aspects of the underlying genotype and molecular state, but each requires the right tools to unlock their insights. By learning to read molecular organisation from this record, models such as SIGMMA could turn the world’s archives of routine histology into molecular and clinically-actionable atlas of human health and disease.

SIGMMA builds its cell graphs from segmentation, so its performance depends on segmentation quality, which varies in complex tissues^70^. Training and evaluation were confined to Xenium data, and robustness on other single-cell-resolution platforms and across institutions, staining protocols and scanners remains to be established. SIGMMA’s training objective emphasises information shared between modalities, so features present in only one, such as morphology without a transcriptional correlate, may be under-represented. SIGMMA currently operates on regions of up to 128 µm, although its hierarchical design could extend to whole slides. Several of our present analyses rest on small cohorts, including nine ccRCC patients, four patients with PSC and two with GBM. Prognostic associations were inferred from treatment-naive bulk cohorts, so they are correlative and prognostic rather than predictive of treatment response. The association between predicted *PAX8* and survival was not adjusted for stage or grade and required prospective validation. Our retrieval tasks are limited by the composition of the reference data, which for the embryo represents a single stage during human development. All PSC livers were at end-stage cirrhosis, so we cannot determine whether the identified spatial domains drive ongoing injury or persist after injury has already occurred. Finally, ligand-receptor analyses predict rather than demonstrate cell-cell interactions within spatial domains of interest, and the mechanisms our findings suggest will require functional validation using *in vitro* or *in vivo* methods.

## Acknowledgments

We acknowledge core funding from the Wellcome Trust (WT220540/Z/20/A) and a program grant from the Medical Research Council (APP73647). M.H. is funded by Wellcome (WT107931/Z/15/Z) and the CIFAR MacMillan Multiscale Human program. M.L. and M.H. acknowledge support and funding from Open Targets. T.M. and A.R are supported by Krishnan-Ang Philanthropy. D.J.J. acknowledges support from a Wellcome Trust Accelerator Award (314710/Z/24/Z), a Kidney Research UK Project Grant (SG_MNRP_006_20250929) the NIHR Biomedical Research Centre at Great Ormond Street Hospital for Children NHS Foundation Trust and University College London and the Integrated Clinical Academic Training programme at the University of Liverpool. S.W. is funded by the Royal Society (CDF/R1/241008), and supported by the NIHR and Newcastle Biomedical Research Centre. L.S. is supported by a Wellcome Clinical Research Training Fellowship and Trinity Internal Graduate Studentship. G.D.S is supported by a NIHR Senior Investigator Award (NIHR507773), The Mark Foundation for Cancer Research (RG95043), the Cancer Research UK Cambridge Centre (C9685/A25177 and CTRQQR-2021\100012) and NIHR Cambridge Biomedical Research Centre (NIHR203312). The Human Tissue Research Bank is supported by the NIHR Cambridge Biomedical Research Centre (NIHR203312). The views expressed are those of the author and not necessarily those of the NIHR or the Department of Health and Social Care. The Francis Crick Institute receives its core funding from Cancer Research UK (CC2256), the UK Medical Research Council (CC2256), and the Wellcome Trust (CC2256). J.J.S. is supported by an MRC Clinical Research Training Fellowship (UKRI3629) and previously by a King’s Health Partner’s Centre for Translational Medicine Pre-doctoral Clinical Research Excellence Fellowship and F.J.R. is supported by an MRC Clinician Scientist Fellowship (MR/X019500/1). The content and views expressed are the responsibility of the authors and do not necessarily reflect the official view of nPOD. Organ Procurement Organizations (OPO) partnering with nPOD to provide research resources are listed at https://npod.org/for-partners/npod-partners.

## Author Contributions

D.J. and M.L. conceived the project. D.J. designed the method with contributions from M.L and A.V..; D.J. implemented the method and M.M., K.L, and A.V. validated the implementation; Y.C. and A.B. curated and harmonized the datasets for model training. D.J. ran the benchmarks. D.J. performed virtual phenotyping analysis for kidney with feedback from T.M., C.L, H.LS, and M.L.; C.L. performed the prognostic niche analysis for kidney with feedback from A.B., T.M. and D.J.J, and M.L..; M.S, Y.C, S.S, C.L. performed the cross-tissue analyses of glioblastoma with feedback from M.L. and O.A.B; C.L, Z.H, and J.J.S. performed the liver analysis with feedback from J.M. and F.J.R.; J.J.S., Y.Z., N.Z., N.B., T.D., F.M., T.G., NJ.C., J.T.H.L., C.A.P, A.M.R., L.S., V.B.MS. C.RS., A.R.F., L.GA., J.M.B., C.K., J.O.J. B.R., M.P., J.H., H.M.C. H.S., K.R., A.L.T., E.T., S.R., S.W., A.R., D.A., A.N., G.D.S. contributed to sample collection, experimental work, and data generation and processing. H.M., R.VT. A.A., R.R. O.AB., M.H., F.J.R., T.M and M.R.C., provided data and resources. D.J, C.L, M.S., Z.H, Y.C., S.S, J.J.S., D.J.J., A.B. wrote the manuscript. M.P. and T.L provided support for D.J., Y.C., and C.L.; O.AB., M.H., F.J.R., T.M. and M.L. provided supervision. M.L. designed the overall experiments and scientific direction. All authors read and approved the final manuscript.

## Methods

### Human H&E–Spatial Transcriptomics Corpus

#### Data collection and sources

We collected paired H&E images and spatial transcriptomics data from 641 sections spanning 17 human tissue types, combining in-house data with publicly available data from HEST-1k^205^ (Fig. 1b). To establish spatial correspondence between tissue morphology and cell-resolved transcriptomic measurements, whole-slide H&E images were registered to the Xenium immunofluorescence (IF) image with Palom^206^, a piecewise registration framework for layers of mosaics. We used the DAPI channel from IF and the green channel of the H&E image and coarse affine transform was initialised from 4,000 keypoints and refined by local shift estimation and constrained optimisation. The registered H&E image was reconstructed with a blockwise affine transform and resampled to 0.5 µm per pixel (20×). Xenium ST data were processed using the standard 10x Genomics analysis pipeline^58^, which provides built-in cell segmentation and outputs cell-resolved features by default.

#### Quality control and image preprocessing

For samples containing multiple tissue sections, section boundaries were defined by polygons in Xenium coordinates and processed separately. Registered H&E images were stored as Zarr arrays. Tissue masks were generated using an intensity-based segmentation method adapted from Schreiber et al.^207^, combining RGB channels to enhance stained tissue, followed by adaptive thresholding, morphological operations and area-based contour filtering. Registrations and tissue masks were visually inspected, Sections exhibiting visible stitching artefacts or image blurring were excluded. A non-overlapping grid of 256 × 256 pixel tiles (128 × 128 µm) was generated for each section, retaining tiles containing at least 20,000 tissue pixels (approximately 30% of the tile area)

#### Spatial transcriptomics preprocessing and feature extraction

Cells lacking x/y centroid coordinates or nuclear area measurements were excluded. For multi-section slides, cells were assigned to sections using their centroids and section polygons, retaining both section-relative and original coordinates.Raw counts were harmonised to human protein-coding and miRNA genes using Ensembl release 111. Genes without matching Ensembl identifiers, cells expressing fewer than 10 genes and genes detected in fewer than 10 cells were excluded. Spatial neighbourhood graphs were constructed using Squidpy, connecting each cell to its ten nearest neighbours based on spatial centroid distances. The filtered expression profiles were tokenised and embedded using the pretrained TERRA spatial transcriptomics foundation model^69^ (batch size 128), generating cell-level and neighbourhood-level embeddings.Each H&E section was stored once as a single Zarr array chunked into 256 × 256-pixel blocks aligned with the tiling grid. Tiles were recorded in a separate lightweight index holding each tile’s top-left pixel coordinates and the number of tissue pixels it contains according to the tissue mask. This design avoids the I/O overhead of storing tiles as large numbers of small files. It also allows alternative tile sizes, strides or tissue criteria to be applied by rebuilding only the index. Because both modalities are retrieved from the same index entry, H&E patches and their cells stay spatially matched. Tiles with less than ∼30% tissue coverage (20,000 of 65,536 pixels), which consist mainly of non-tissue regions, were excluded. On the ST side, cell embeddings from the spatial transcriptomics foundation model TERRA^69^ were stored in an AnnData object together with cell centroid coordinates.

### Dataset construction

#### Data partitioning and model training

The complete data corpus comprises 141 million cells and was assembled in two stages: an initial collection of 76 million cells, followed by the addition of subsequently acquired datasets processed using the same preprocessing pipeline. SIGMMA development and benchmarking were conducted using the initial 76M corpus version to maintain consistent training and evaluation conditions. The same SIGMMA checkpoint, trained exclusively on the training partition of this version, was used throughout the study, including for all benchmarks.

The 76M corpus comprises 450 in-house tissue sections spanning 11 tissue and disease groups and 11 public tissue sections spanning four groups. To approximate real-world deployment, the in-house datasets were partitioned into training, validation, and test sets at the tissue-section level, whereas all public sections were reserved for testing (Fig. S2). To prevent data leakage, all benchmarks were performed exclusively on held-out test sections, comprising the in-house test sections and the public sections, none of which were used for training or validation.

To provide a checkpoint trained on the largest available corpus, we additionally trained SIGMMA on the expanded 141M corpus, combining all sections from the original 76M training, validation, and test sets with subsequently acquired datasets. This checkpoint is provided for future research and was not used for any performance evaluation reported in this study. All reported performance results are based on the original checkpoint trained exclusively on the training partition of the 76M corpus.

#### H&E–ST tile pair construction

All H&E sections are tessellated into 256×256 pixel-sized tiles. Tiling was performed after section-level data partitioning, ensuring that all tiles derived from a given section remained within the same split. We extracted ST tiles corresponding to the same spatial region as each H&E tile and constructed a graph representation of each ST tile; we constructed cell graphs using squidpy.gr.spatial neighbors^208^ with default parameters, which constructs a 6-nearest-neighbor graph from Euclidean coordinates, encoding local spatial proximity among neighboring cells.

##### Analysis datasets

Selected datasets were used for in-depth downstream analyses to investigate the biological relevance and applicability of SIGMMA across tissue and disease contexts. Details of these datasets and analyses are provided below, with per-dataset provenance listed in the Data Availability section.

##### TCGA-KIRC

All 519 open-access FFPE diagnostic slides (513 patients) were processed without slide-level exclusion. Slide manifests for open-access FFPE diagnostic slides were retrieved through the GDC API and downloaded with the GDC Data Transfer Tool (June 2026). Clinical covariates (age, AJCC stage) and survival endpoints (OS, DSS) were taken from the TCGA Pan-Cancer Clinical Data Resource^34^, linked to slides by patient barcode.

##### TCGA-LUAD

Of the 541 open-access FFPE diagnostic slides (478 patients), 531 were processed. The other 10 slides, all from tissue source site TCGA-05, were excluded because their SVS files lacked micron-per-pixel metadata. One more slide (TCGA-50-5066-02Z-00-DX1) was removed from downstream analyses. It was a recurrent-tumour slide of a right adrenal metastasis resected after chemotherapy, so it was not lung tissue. This left 530 primary-tumour slides from 468 patients. Slide manifests for open-access FFPE diagnostic slides were retrieved through the GDC API and downloaded with the GDC Data Transfer Tool (October 2026).

##### E-MTAB-1980

We used bulk expression and clinical data from 101 treatment-naive primary ccRCC nephrectomy specimens profiled by Sato et al.^141^ (ArrayExpress accession E-MTAB-1980). Gene expression was measured on an Agilent microarray (array design A-MEXP-2183). We used the authors’ normalised expression data (log2-transformed and quantile-normalised). Because the array probes are annotated with RefSeq identifiers rather than gene names, we converted them to gene symbols using MyGene.info^209^. Probes without a gene symbol were removed. When several probes measured the same gene, we kept the one with the highest variance across samples. The final dataset contained 19,572 genes across 101 samples. Clinical annotations were obtained from Supplementary Table 1 of Sato et al.^141^ and matched to expression profiles by sample identifier. Overall survival was defined as the reported observation period in months, with death from any cause as the event (23 events). Pathological T stage (pT1 to pT4) was parsed from the TNM stage at diagnosis and used as the stratification variable in Cox models.

##### Human kidney

63 samples from clear cell renal cell carcinoma nephrectomy specimens (16 patients) were sectioned and profiled with 10x Xenium Prime 5K, and subsequently H&E staining and imaging (40x objective). Replicate sectioning and profiling was performed for 8 samples as part of quality control, resulting in a total of 73 sections profiled. Specimens were acquired as part of the ARTIST study (NCT04060537; UK ethical approval REC reference 20/EE/0200), whose infrastructure is part-funded by the NIHR Cambridge Biomedical Research Centre (BRC-1215-20,014) and CRUK Cambridge Center Urological Malignancies Virtual Institute (Cancer Research UK Major Center Award C9685/A25117). Samples were processed under the study “Characterising the genetic alterations that underpin the development of benign and malignant urological conditions” (UK ethical approval REC reference 21/NE/0224).

##### Human liver

Liver tissue collection and processing was carried out under ethics approval by the Health Research Authority (REC22/LO/0766). Samples were collected from the Institute of Liver Studies, King’s College Hospital, via the King’s College Hospital Adult Liver Research Biobank (REC 23/LO/0708). Patients provided written informed consent for the storage and use of donated samples for research. Archived 1 cm^3^ formalin-fixed paraffin-embedded (FFPE) blocks of explanted liver tissue were obtained from four patients undergoing transplantation for primary sclerosing cholangitis (PSC). Representative areas were identified by a liver pathologist and sections scored using the Ishak fibrosis staging system. Recognisable histological features were annotated by the pathologist. The paraffin melted, tissue trimmed and re-embedded to fit within the Xenium window. RNA integrity was checked with DV200 as per 10x guidelines.

##### Human Glioblastoma (GBM)

Tissue from two patients (AT10 and AT15) undergoing 5-ALA fluorescence-guided resection for suspected glioblastoma was profiled using 10x Genomics spatial transcriptomics. During tumour debulking, regions of high 5-ALA fluorescence were identified, their spatial location was recorded, and tissue was collected and OCT-embedded. Fresh-frozen 10 µm cryosections from both patients were profiled with Visium Spatial Gene Expression (2 sections), and one section from AT10 was profiled with Xenium Prime 5K with cell segmentation. Adjacent sections were H&E-stained and imaged for histological assessment. For Visium, permeabilisation conditions were optimised per tissue using the Visium Tissue Optimisation slide (most blocks 12-24 min). Libraries were sequenced on a NovaSeq 6000 to a minimum of 50,000 read pairs per spot. Patients were consented pre-operatively at Cambridge University Hospitals NHS Foundation Trust in accordance with the Declaration of Helsinki, and ethical approval was granted by the Cambridge Local Research Ethics Committee (REC 18/EE/0172).

##### Whole embryo

For the GBM developmental-like niches retrieval task we used a whole embryo Xenium dataset^13^. Authors fine grained niches were grouped here into major anatomical compartments as shown in Fig. 5i.

##### Kidney TLS

Paired H&E and Xenium data from six sections from five patients in the in-house ccRCC cohort were used. TLS-associated crops were manually selected based on spatial transcriptomic expression of a TLS-associated lymphoid-aggregation signature. One crop supplied 176 query tiles, and five reference crops contained 981 eligible crop-positive tiles. The reference corpus comprised 651,996 tiles from 350 acquisitions across 12 tissue datasets. The query section was excluded.

### Proposed method

We consider paired H&E images and ST profiles from the same tissue section, (*I*, *S*), tessellated into m×m tiles 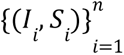 where m is the size of tile, 256 pixels which spans 128um. We train an H&E encoder ƒ(ᐧ) and an ST encoder *g*(ᐧ) producing 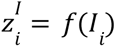 and 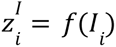, jointly optimized so that paired embeddings align in a shared latent space. SIGMMA consists of three components: (i) a multi-scale H&E encoder, (ii) a multi-scale ST encoder, and (iii) multi-scale contrastive alignment.

#### Multi-scale H&E encoder

For each H&E image tile, we extracted a hierarchy of tissue representations spanning fine to coarse microenvironment-level context. Each tile was resampled to 224 × 224 pixels and processed by a pretrained histology foundation model (UNI2-h, ViT-H architecture with 1,536-dimensional features). We fine-tuned the backbone using low-rank adaptation (LoRA), keeping the pretrained weights frozen while training low-rank adapters applied to the attention query-key-value and output projection layers (rank 16, scaling factor 32, dropout 0.05). The LoRA-adapted backbone produced a 16 × 16 grid of patch embeddings in a single forward pass.

At each scale, the patch grid was average-pooled into a coarser mesh of tissue regions, from a 4 × 4 mesh preserving local cellular organization, through 2 × 2, to a single 1 × 1 region capturing the whole tile. Within each scale, a learnable query and multi-head cross-attention pooling (8 attention heads) aggregated the regions into a 1,536-dimensional descriptor. A scale-specific projection network (layer normalization, followed by a 1,536-to-2,048 linear layer, GELU activation, and a 2,048-to-512 linear layer) then mapped each descriptor into a shared 512-dimensional embedding space, followed by unit-length normalization. This yielded three scale-resolved histology embeddings per tile, each aligned with the corresponding spatial-transcriptomic scale during cross-modal training. All scales shared the same LoRA-adapted backbone, while scale-specific attention pooling and projection heads were trained independently, enabling efficient multi-scale representation learning.

#### Multi-scale ST encoder

We represent the Xenium spatial transcriptome measurement as a cell-level graph, where nodes correspond to segmented cells initialized with 384-dimensional pretrained ST foundation model, TERRA^69^ cell embeddings and edges are instantiated from the spatial neighborhood graph using `squidpy.gr.spatial_neighbors`^208^ which connects spatially adjacent cells. To explicitly control the spatial extent of graph interactions, we partition each FOV into an 8 × 8 grid of 32 × 32-pixel sub-FOVs. Edges connecting cells within the same sub-FOV are retained as anchored local connections, whereas edges crossing sub-FOV boundaries are initially removed. Starting from this local graph, the encoder progressively expands connectivity over three scales by allowing new cross-sub-FOV edges only between cells within the same 2 × 2, 4 × 4, and 8 × 8 sub-FOV blocks, corresponding to spatial extents of 64, 128, and 256 pixels (32, 64, and 128 µm), respectively. At each scale, the spatial blocks defining permitted graph connections coincide with the regions used for image pooling. Cells can therefore exchange information through graph connections only within the corresponding image pooling region. Each scale-specific readout subsequently pools all cells within the full FOV, producing an embedding whose node features reflect the connectivity permitted at that scale.

In conventional GNNs, the receptive field grows implicitly with network depth and does not necessarily correspond to the fixed spatial extent of the paired H&E ROI (Fig. S1). To address this mismatch, we introduce hierarchical sparse graph expansion, in which the boundaries of the image pooling regions determine where graph connections are permitted at each scale. At each scale, node features are first transformed by an MLP and updated by GraphSAGE message-passing over the current graph. The structure-learning module then proposes cross-sub-FOV connections among cells permitted by the scale-specific spatial block. Candidate edges are identified from feature similarity and restricted to the top-K neighbors above a similarity threshold, after which a learned attention function assigns each candidate an edge score. Sparse connectivity is selected through differentiable relaxed-Bernoulli sampling with a straight-through estimator, allowing discrete edge decisions in the forward pass while retaining end-to-end optimization. Accepted edges are added to the existing graph and carried forward to the next scale, producing a nested sequence of increasingly contextualized graphs from micro to meso to macro scales. After each scale block, gated global attention pooling aggregates the resulting node states into a 512-dimensional, L2-normalized FOV representation, which is contrastively aligned with the corresponding scale-specific H&E representation using symmetric InfoNCE loss^210^.

#### Multi-scale contrastive alignment

SIGMMA aligns H&E and ST representations at three spatial scales. At each scale, image pooling regions and the spatial blocks constraining ST graph connectivity have matching boundaries. The encoders produce FOV-level representations, which are aligned using a symmetric contrastive loss between co-registered H&E–ST pairs. The losses from the three scales are then averaged. Mini-batches were formed by uniformly sampling tiles at random from the pooled training set, so each batch contains tiles from multiple sections, tissues and gene panels. Using gradient accumulation with cached embeddings, the contrastive similarity matrix was computed over 1,280 pairs per GPU (128 × 10 accumulation steps); embeddings were not gathered across GPUs. Conventional InfoNCE-based multimodal learning treats co-registered pairs as positives and all other within-batch pairs as negatives. However, this assumption overlooks molecular similarities between distinct tissue regions, potentially pushing biologically similar representations apart. To address this, we use gene-expression similarity to introduce soft positives within each batch.

For each FOV, we compute a pseudobulk expression profile, apply library-size log normalization and z-scoring, and calculate pairwise cosine similarities. Negative similarities are set to zero and the diagonal is excluded. For each anchor, the (k = 5) most similar FOVs are then assigned soft-positive weights using a softmax with temperature τ = 0. 1, yielding the gradient-detached target *Q_GEX_*. The final contrastive target is *Q* = (1 − α)*I* + α *Q_GEX_*. Thus, the co-registered H&E–ST pair remains the main positive with weight 1 − α, while transcriptionally similar FOVs receive a total soft-positive weight of α. All other FOVs remain negative. The same target (Q) is used at all three spatial scales. At each scale, we average the image-to-ST and ST-to-image soft cross-entropy losses, using a contrastive temperature of τ and then average across scales. Because expression profiles from different gene panels are not directly comparable, *Q_GEX_* is computed only among FOVs measured with the same panel. FOVs from different panels do not receive soft-positive weight but remain in the contrastive denominator as negatives. If an FOV has no same-panel partner in the batch, we use the standard one-hot target for that FOV.

#### Optimization

Model parameters were optimised with AdamW (learning rate 1 × 10⁻⁴, weight decay 1 × 10⁻³) with 50 steps of linear warm-up followed by cosine decay to 1 × 10⁻⁶. Each optimiser step accumulated 10 micro-batches of 128 FOVs per GPU, so the contrastive loss and the soft-positive targets were computed over 1,280 FOVs per GPU. Training ran for 2,000 optimiser steps with distributed data parallelism on 2 NVIDIA 80 GB GPUs (about 22 h). Validation contrastive loss on 2,048 validation FOVs was evaluated every 500 steps; the last checkpoint was used for all evaluations. Of 742 million parameters, 60.7 million (8.2%) were trainable.

### Benchmark analysis

#### Baselines

We compared SIGMMA with three groups of methods. All learned baselines used the same training, validation and test splits as SIGMMA. Unimodal pathology foundation model UNI2-h^42^ was frozen, without any ST supervision. It isolates the gain from cross-modal alignment, since SIGMMA starts from the same weights. Cross-modal alignment methods. CLIP^82^, PLIP^44^, BLEEP^83^ and OmiCLIP^84^ were retrained on our training split. To reduce differences attributable to the choice of image encoder, we replaced the native image encoder of each baseline with UNI2-h. For the baselines, UNI2-h was fully fine-tuned together with a linear projection into the respective embedding space. CLIP, PLIP and OmiCLIP represent ST as text: each FOV was converted into a sentence of its 50 genes with the highest mean expression, following Loki^84^, and encoded by the method’s pretrained text tower (CLIP ViT-B/32 and PLIP text encoders, 77 tokens; OmiCLIP CoCa ViT-L/14 text encoder from the Loki checkpoint), which was fine-tuned. BLEEP aligns the image with an ST vector, here the mean cell embedding of the FOV’s cells, through its projection MLP (256-d, dropout 0.3). All four used a symmetric InfoNCE loss (temperature 0.07; BLEEP used its own loss with temperature 1.0), AdamW (learning rate 5 × 10⁻⁶, weight decay 0.01), 50-step warm-up with cosine decay, and the same batch scheme and 2,000-step budget as SIGMMA. Headline results use the step-2,000 checkpoints. Dedicated H&E-to-expression predictors. ST-Net^80^, HisToGene^81^ and DeepPT^56^ were trained end-to-end on the same split to predict the same 14 × 14 binned expression maps following the training recipe of the original repo. They were used only for the gene-expression benchmark.

#### Evaluation metric

All tasks were evaluated on held-out sections. Unless stated otherwise, the encoder was frozen and only a light task head was trained. For SIGMMA, frozen UNI2-h and the fine-tuned baselines, every head read the same representation, the 16 × 16 grid of image-encoder patch tokens of a 256-pixel (128 µm) FOV (8 µm per token), so that only the encoder weights differ between rows. Cross-modal retrieval used the projected joint embeddings.

Each test FOV was embedded in both modalities with the macro-scale (128 µm) joint embedding, and cosine similarity was computed between each query in one modality and every candidate in the other. The candidate pool was all FOVs of the in-house test sections pooled. Mean reciprocal rank (MRR) was computed as the average, over all queries, of the reciprocal rank of the ground-truth co-registered partner among all candidates, computed separately for the H&E-to-ST and ST-to-H&E directions. MRR ranges from 0 to 1, with higher values indicating better retrieval.

Targets were spatially resolved expression maps. Transcripts with quality value ≥ 20 of the 94 spatially variable genes of the largest gene panel (336 sections, 3,132 shared genes) were counted on a 14 × 14 grid per FOV (about 9 µm bins) and log1p-transformed; bins outside tissue were masked. Patch tokens were bilinearly resized to the 14 × 14 grid and mapped to the 94 genes by a per-bin linear head (1 × 1 convolution) trained with masked mean squared error. Following DINOv2 linear probing^211^, seven heads with learning rates log-spaced between 10⁻³ and 1 were trained in parallel with SGD (momentum 0.9, cosine schedule, 2,000 steps, batch size 64). The dedicated predictors were evaluated on the same bins. Metrics were computed per test section: the median over genes of the per-gene Pearson correlation across all tissue bins of the section, the median over genes of the per-gene mean squared error after min–max standardisation of each FOV map^75^, and the structural similarity (SSIM) of slide-level stitched maps.

Per-cell labels were rasterised onto the 16 × 16 token grid of each FOV (majority label of the cells in each 8 µm token). A linear per-token classifier was trained on frozen patch tokens with masked cross-entropy (learning rate 10⁻³, weight decay 10⁻⁴, batch size 64, at most 8 epochs with early stopping, patience 2, on a 10% hold-out of training FOVs). Each cell was assigned the class with the highest area-weighted mean of token logits under its segmentation polygon, falling back to the centroid token when the polygon was empty. The probe was trained on training sections and evaluated on validation and test sections. Because classes are imbalanced, we report the Matthews correlation coefficient (MCC) and the support-weighted F1 score per section.

Segmentation was evaluated on MoNuSAC using the EVA benchmark^92^ framework. Images were resized to 224 × 224 pixels and ImageNet-normalised. A ConvDecoderWithImage head, which upsamples the patch-token map, concatenates it with the input RGB image and applies three convolutional blocks, was trained on the frozen encoder with a softmax Dice loss over five classes (ambiguous pixels ignored), AdamW (learning rate 2 × 10⁻³), batch size 32, 2,000 steps and random resized crop plus horizontal flip augmentation. Instances were obtained by thresholding the nuclear probability at 0.5, removing objects under 32 pixels and splitting touching nuclei by distance-transform watershed (minimum seed distance 7 pixels). Ground-truth instances were the MoNuSAC annotation polygons. We report foreground Dice, aggregated Jaccard index (AJI) and panoptic quality (PQ, matching at IoU > 0.5). Each configuration was trained with 5 different seeds. Bars show the mean over seeds of the per-seed mean over the 85 test images, with the standard deviation over seeds.

#### Ablation

##### Component ablation

Three ablated models were each compared with a full SIGMMA model retrained with the same data, split, hyperparameters and seed. ‘w/o graph’ replaced the spatial encoder with the mean cell embedding per field of view (FOV), at a single scale. ‘w/o multi-scale’ replaced the hierarchical encoder with one GraphSAGE layer on the FOV neighbour graph and a single 256-px image scale, without hierarchical pooling or learned edge sparsification. ‘w/o fine-tuning’ froze UNI2-h (no LoRA). Because ‘w/o graph’ is also single-scale, the graph effect alone is the difference between ‘w/o multi-scale’ and ‘w/o graph’.

### Downstream analyses

#### Clinical analysis

For each encoder, a linear ridge regression probe (RidgeCV, regularisation selected by generalised cross-validation) was trained on 18 in-house ccRCC Xenium sections to map frozen per-cell image embeddings to per-cell *PAX8* expression (log1p-CP10k). For SIGMMA, the micro-, meso- and macro-scale embeddings were concatenated (3 × 512 = 1,536 dimensions) and standardised; for UNI2-h, the single-scale tile embedding was used. Prediction accuracy was assessed by leave-one-section-out cross-validation, and the final probe, fitted on all sections, was applied without retraining to 519 diagnostic slides from 513 TCGA-KIRC patients. In each slide, ∼8,000 nuclei were randomly sampled from Cellpose-segmented tissue tiles, and per-nucleus predictions were averaged per slide and then per patient. To test lineage specificity, the same frozen PAX8 probes were applied to 531 diagnostic slides from 468 TCGA-LUAD patients, a PAX8-negative tumour type, using the same nucleus sampling. Slide-level predictions were compared between cohorts by AUROC and two-sided Mann–Whitney U test. Patients were classified as predicted PAX8-high (≥ median) or -low at each encoder’s median patient-level prediction across all 513 patients. Survival analyses used disease-specific survival (DSS) and excluded 9 patients without a DSS endpoint and 15 with less than 30 days of follow-up, following the TCGA Pan-Cancer Clinical Data Resource (TCGA-CDR) convention^34^. This left 489 patients (109 DSS deaths; SIGMMA high/low 242/247, UNI2-h 241/248). Groups were compared by log-rank test and Cox proportional hazards regression. Adjusted models included age at diagnosis and AJCC pathological stage (ordinal I–IV) from TCGA-CDR, and the 486 patients (108 DSS deaths) with stage available entered these models.

#### Prognostic islands

SIGMMA represents each cell by its surrounding tissue context at three spatial scales. These range from the immediate cellular neighbourhood (micro), through tissue microenvironments (meso), to the broader tissue architecture (macro). We assume that cells close together in a SIGMMA embedding share a similar tissue organisation at that scale. If some of these organisations are linked to clinical outcome, the cells representing them should occupy coherent regions of the embedding. We call such regions prognostic islands: areas of the embedding enriched for cells whose transcriptional programme is associated with overall survival. Prognostic islands identify tissue structures associated with outcome at each scale and provide a basis for describing each patient by the islands present in their tissue. Prognostic islands were defined separately at the micro, meso and macro scales. Because the spatial cohort comprises only nine patients, survival was not modelled within it. Instead, gene signatures derived from the spatial data were linked to outcome in independent bulk cohorts (TCGA-KIRC for discovery, E-MTAB-1980 for validation). Both bulk cohorts profile primary tumours collected before systemic therapy. We therefore restricted all analyses to treatment-naive samples (9 patients, 42 sections, 2,843,784 cells; normal-adjacent sections excluded), so that the spatial and bulk data describe tumours in the same untreated state.

##### Neighbour graphs and clustering

To obtain fine-grained groups of cells with similar tissue context, which serve as the units tested for association with survival, we built a neighbour graph and clustered cells at each scale. At each scale, SIGMMA cell embeddings were L2-normalised. An exact k-nearest-neighbour graph (k = 30, cosine distance) was then computed for all cells by brute-force search (cuML). Cosine distance was used to match the contrastive training objective of SIGMMA. UMAP embeddings were computed from this graph (n_neighbors = 30, min_dist = 0.5, spread = 1.0) for visualisation and island detection. For clustering, the neighbour graph was converted into a weighted graph with Gaussian kernel weights, 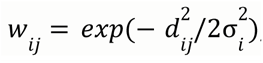, where d_ij_ is the cosine distance between cells i and j and σ_i_ is the median distance of cell i to its neighbours. The weighted graph was symmetrised and clustered with the Leiden algorithm (cuGraph; resolution = 12). This yielded 174, 200 and 184 fine clusters at the micro, meso and macro scales, respectively. A high resolution was chosen so that each cluster would be small enough to be homogeneous with respect to prognosis.

##### Prognostic scoring of fine clusters

Marker genes for each fine cluster were identified by comparing the cluster with all other cells using a Wilcoxon rank-sum test (Scanpy). Expression was normalised to 10,000 counts per cell and log1p-transformed, and each cluster was subsampled to at most max(400, 400,000/number of clusters) cells. Testing was restricted to the 3,440 genes measured both on the Xenium panel and in TCGA-KIRC. Each cluster signature comprised up to 50 genes with positive log fold change and Benjamini–Hochberg (BH)-adjusted P < 0.05; clusters with fewer than five signature genes were not scored.

For each fine cluster, the association between its gene signature and patient outcome was assessed in TCGA-KIRC bulk RNA-seq data (log2(normalised RSEM + 1)), with matched overall survival, obtained from UCSC Xena. Each TCGA sample was scored as the mean expression of the signature genes, and the association of this score with overall survival was tested by univariable Cox proportional hazards regression (lifelines). P values were BH-corrected across clusters within each scale. Clusters with FDR < 0.05 were classified as adverse (hazard ratio (HR) > 1) or protective (HR < 1). In total, 81 of 172 micro, 99 of 198 meso and 90 of 184 macro clusters were significant.

##### Island detection

Each cell was labelled adverse, protective or not significant according to its fine cluster. Islands were identified on a random sketch of 300,000 cells, sampled uniformly without replacement with a fixed seed; the same cells were used at all three scales. The sketch was needed because the neighbourhood-based steps below do not scale to the full dataset, whereas clustering and survival scoring used all cells. Island detection was performed in UMAP coordinates, clipped to the 0.5th–99.5th percentiles to reduce the influence of outliers, in two steps: first, a labelled cell was retained only if at least 60% of its 50 nearest neighbours shared its label. This removed isolated cells and mixed boundary regions. Second, retained adverse and protective cells were clustered separately with DBSCAN. The neighbourhood radius (eps) was 2.5% of the UMAP bounding-box diagonal, and min_samples was max(50, n/150), where n is the number of retained cells with that label. Each DBSCAN cluster was defined as an island, labelled W (worse prognosis) or B (better prognosis); cells classified as noise were left unassigned. This identified 1 worse and 6 better islands at the micro scale, 3 and 8 at the meso scale, and 3 and 7 at the macro scale. Islands therefore group neighbouring fine clusters with concordant prognostic associations, while the prognostic signal itself comes from clusters defined on the full high-dimensional graph.

##### Island characterisation

Island labels are available for sketch cells only. The composition of each island was summarised as the fraction of its cells assigned to each annotated spatial domain. This was computed for islands with at least 200 cells, after excluding technical low-quality cells. Each patient was represented by the fraction of its island-assigned cells belonging to each island, separately for each scale. The extent to which an island was shared across patients was quantified as the normalised Shannon entropy of its cell distribution across the nine patients (0, confined to one patient; 1, evenly distributed across all patients).

##### External validation of prognostic island approach

At each scale, pooled worse and better signatures were derived by comparing cells in worse (or better) islands with non-island cells. This used the Wilcoxon test described above, with up to 133,333 cells per group. Genes with positive log fold change and BH-adjusted P < 0.05 were retained and ranked by test statistic. Signatures were fixed before being applied to external cohorts. In E-MTAB-1980, each patient’s score was the mean of gene-wise z-scored expression across the top 25 signature genes. Associations with overall survival were tested by Cox regression stratified by pathological T stage, with a ridge penalty of 0.1. Significance was assessed by permuting scores across patients 2,000 times, with one-sided P values in the expected direction: HR > 1 for worse and HR < 1 for better signatures. For Kaplan–Meier plots, patients were split at the median score within each stage stratum, using strata with at least four patients.

#### Retrieval of developmental tissue for GBM niches

##### Query tiles

We used two GBM Visium sections, AT10-BRA-5-FO-1_2 and AT15-BRA-4-FO-C2-S27, which are publicly available under these identifiers from the GBM-Space portal (https://www.gbmspace.org/)^31^. Each H&E whole-slide image was resampled to 0.5 µm per pixel. Each spot carries a continuous abundance score for every spatial niche. To assign one niche per spot, we z-scored each niche’s abundance across spots and gave each spot the niche with the highest z-score, provided that z-score was positive. This produced non-overlapping spot sets. For each niche we randomly sampled up to 300 spots (fixed seed). In AT10, the three gliosis sub-niches (Gliosis, Gliosis transition and Gliosis (diffuse)) were pooled into a single gliosis niche. From each sampled spot we cropped a 128 × 128 µm (256 × 256 pixel) H&E tile centred on the spot. Tiles were embedded with the SIGMMA image encoder at the whole-tile (macro) scale and L2-normalised.

##### Reference bank and retrieval

The reference bank contained 45,542 non-overlapping 128 × 128 µm tiles from 20 whole-embryo Xenium sections. Each tile was represented by its SIGMMA spatial-transcriptomics embedding at the same scale, computed with the same checkpoint. Retrieval was cross-modal: each GBM image embedding was used to find the 20 bank tiles with the highest cosine similarity to it among the bank’s transcriptomic embeddings (image-to-ST retrieval).

##### Anatomical annotation of the bank

Eleven of the 20 embryo sections have per-cell spatial-niche annotations. We mapped these annotations to Anatomical_Level_2 categories, and labelled each bank tile on an annotated section by majority vote over the annotated cells inside it. We excluded tiles on unannotated sections, tiles with no annotated cells and tiles labelled with extra-embryonic categories (amnion and umbilical cord). The remaining 23,227 tiles formed the annotated bank. Its tile-level category proportions served as the background distribution.

##### Enrichment

Raw similarity scores differ between niches. We therefore set a separate threshold for each niche: of its retrievals that landed on annotated, non-excluded tiles, we kept those in the top 15% by cosine similarity. Each kept retrieval was counted once, so a bank tile retrieved by several query spots contributed several times. For niche n and anatomical category a, enrichment was defined as

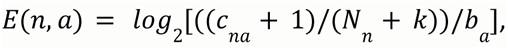

where c_na_ is the number of kept retrievals of niche *n* in category *a*, *N_n_* is the total number of kept retrievals of niche *n*, *k* is the number of categories shown (a pseudocount of 1 per category), and *b_a_* is the proportion of category a in the annotated bank. The categories shown were all those retrieved by any of the analysed niches in either section (K = 16). Niche × category cells with no kept retrievals were shown in grey, because their values come from the pseudocount alone.

#### Cell-cell communication of GBM dev-like populations analysis

We inferred ligand–receptor signalling at single-cell resolution on the Xenium section AT10-BRA-5-FO-1-S45-B1 (343,678 cells, 5,001-gene panel) using LIANA+ (liana-py v1.10.0), following its spatial inflow workflow. Expression values were log-normalised. Cell-type labels were annotated by experts in the Bayraktar lab used as provided, except that endothelial, neuronal and pericyte subtypes were merged into single Endothelial, Neurons and Pericytes classes. This gave nine tumour states and nine tumour-microenvironment (TME) cell types. Spatial connectivities were computed with a Gaussian kernel (bandwidth = 20, weights below 0.1 set to zero, at most 100 neighbours per cell; li.ut.spatial_neighbors). We restricted the analysis to spatially variable genes, defined as genes with Moran’s I > 0.01 and Benjamini–Hochberg-adjusted P < 0.05 (`squidpy.gr.spatial_autocorr,`v1.6.2). This kept 2,939 of 5,001 genes. We then computed inflow scores with li.mt.inflow using the LIANA consensus ligand–receptor resource. For each cell and each sender cell type–ligand–receptor triplet, the inflow score is the receptor expression in the receiving cell multiplied by the spatially weighted mean ligand expression of neighbouring cells of the sender type. Inflow features were filtered again for spatial autocorrelation (Moran’s I > 0.01, adjusted P ≤ 0.05), which kept 13,062 of 14,354 triplets. To test whether each interaction was specific to a receiver cell type, we used li.mt.compute_global_specificity. This calculates the mean inflow score per receiver cell type (lr_mean) and a one-sided permutation *p*-value from 1,000 permutations of the cell-type labels (seed 1337), calculated as (k + 1)/(n + 1). For the figures, we kept interactions with P < 0.05 whose receivers were developmental-like tumour states (AC-progenitor-like, AC-gliosis-like, OPC-like, OPC-NPC-like, OPC-neuronal-like and NPC-neuronal-like). We considered two sets of senders: the same developmental-like states (tumour→tumour signalling) and TME cell types (TME→tumour signalling). Each ligand–receptor pair was represented by its strongest significant sender→receiver interaction and ranked by lr_mean. Myeloid cells, oligodendrocytes and pericytes are shown as TME senders because they had the highest maximum lr_mean among the nine TME cell types (0.26, 0.21 and 0.10; all others ≤ 0.09; Fig. S9).

#### H&E-to-H&E retrieval of TLS-associated regions

Query and reference tiles were restricted to those containing at least ten cells. Query tiles were selected if they contained at least one matched crop cell annotated as IFN+, LAG3+ IRF1hi IFN-response T cells, CD4+ LGMN+ Treg, IL1B+FCGR2A+, SPP1+GRN+, LAMP1+ perivascular-associated T cells or B lymphocytes. Tiles intersecting crop boundaries were retained when they met this criterion. Retrieval was performed independently using frozen SIGMMA micro-, meso- and macro-scale image embeddings and UNI2-h CLS embeddings, with identical query and reference tile sets. Each reference tile was assigned its maximum cosine similarity across all selected query tiles. Reference acquisitions were ranked by the arithmetic mean of their ten highest-scoring eligible tiles, selected across the entire acquisition irrespective of crop membership. For evaluation, an eligible reference tile was labelled crop-positive if it contained at least one matched cell from a supplied reference crop, irrespective of cell-type annotation. Recall was evaluated at retrieval budgets of 1%, 5%, 10%, 15% and 20% of the eligible reference corpus, with the requested number of tiles rounded up to the next integer. Recall was calculated as the proportion of crop-positive reference tiles recovered. Expected recall under uniform random ranking was the fraction of the corpus retrieved.

##### Cell-level characterisation of retrieved regions

To characterise what the retrieval captured, we mapped retrieved tiles back to the cells they contain. The query was the annotated TLS on section CV1-KID-0-FT-2. The gallery comprised five ccRCC sections from five donors (CV1, CV5, CV6, CV7 and CV9), each with annotated reference regions (crops). Retrieved cell sets were highly concordant across SIGMMA scales (per-section Jaccard index 0.82–0.99), so downstream analyses used the macro-scale model. Retrieval returned a large fraction of each gallery section (53–95% of cells). We therefore ranked retrieved cells by the similarity of their tile to the query. Similarity scores differ in offset between slides, so we z-scored them within each section. “High similarity” was defined as the top third of retrieved cells in a section. As a reference, we included all non-retrieved immune cells and 20,000 randomly sampled non-retrieved, non-immune cells per section. Raw counts were normalised to the median library size and log-transformed.

##### Cell types and B-lineage states

Cell-type composition and spatial neighbourhoods were based on scANVI labels. For each cell type, we compared its fraction among retrieved cells with its fraction in the whole section (log2 ratio, computed per section). For finer analyses, cells were assigned to lineages using marker-gene scores. Each lineage score was the mean z-scored expression of its marker genes present on the panel, and each cell was assigned to its highest-scoring lineage. T cells were split into CD4 and CD8 by the difference between *CD8A/CD8B* and *CD4* expression. Assignments were checked against scANVI labels. B and plasma cells were of the major population retrieved, hence we did additional analysis to characterize them. We selected 1,500 highly variable genes (donor as batch), computed 30 principal components and corrected for donors with Harmony. The resulting embedding was used to build a 20-nearest-neighbour graph, which was clustered with Leiden (resolution 0.8). Subclusters were annotated using scores for B-cell and plasma-cell state programmes, restricted to genes on the panel. Subclusters dominated by markers of other lineages (contamination or transcript spillover from neighbouring cells), or of low quality, were excluded. The remaining cells were grouped into *B cells*, *proliferating B cells* (a germinal-centre proxy), *plasma cells* and *plasmacytoid dendritic cells*. CD4 and CD8 T cells were subclustered in the same way.

##### Lymphoid aggregates and spatial compartments

In each section, lymphoid aggregates were identified by DBSCAN on the coordinates of B, plasma, T and NK cells (eps = 20 µm, min_samples = 8). Aggregates of at least 50 cells were retained and classified by their B-cell fraction as T-dominated (<5%), B-containing (5–20%) or B-rich (≥20%). For every cell, we computed the distance to the nearest aggregate cell. Cells within 75 µm of an aggregate were assigned to the TLS core and cells between 75 and 250 µm to the TLS periphery. Cells further than 250 µm were considered outside TLS and divided into three groups: retrieved with high similarity, retrieved with lower similarity, and not retrieved. To test whether B-lineage cells were enriched in the annotated reference regions, we compared, for each donor, the fraction of each B-lineage state located inside these regions with the fraction of all tissue located inside them (log2 ratio). Local neighbourhoods were described by the cell-type composition of up to 50 nearest cells within 50 µm.

##### Gene programmes in B and plasma cells

To identify gene programmes expressed by TLS-queried retrieved cells from SIGMMA, gene-level analyses were restricted to donors CV1 and CV5, the only gallery sections containing B-rich aggregates. Because spatial transcriptomics can assign transcripts from neighbouring cells to the wrong cell, we used two complementary approaches that both account for this spillover. First, to identify location-associated genes, we compared B cells and plasma cells near aggregates (≤75 µm) with those far from them (>250 µm). For each gene detected in at least 5% of cells, we fitted a linear model of expression on location, log library size and donor. A second model additionally included the gene’s mean expression in the 15 nearest cells to absorb spillover. P values from the adjusted model were corrected using the Benjamini–Hochberg (BH) procedure. Genes were considered location-associated if q < 0.05 and the effect had the same direction when each donor was analysed separately. Genes strongly associated with location before adjustment but not after (|t| > 4 unadjusted and |t| < 2 adjusted) were classified as spillover-driven. Second, to identify compartment markers in plasma cells, plasma cells in each compartment (at least 20 cells) were compared with plasma cells in all other compartments of the same donor using a Wilcoxon rank-sum test. Genes were retained if they had a BH-adjusted P < 0.05, a log2 fold change > 0.25 and detection in at least 10% of cells in the group. A gene was flagged as neighbour-tracking, and not interpreted, if its mean expression in the 15 nearest cells reached at least half of the plasma cells’ own expression and its difference between compartments in neighbouring cells was at least half of the difference in the plasma cells themselves. We also directly compared plasma cells outside TLS with high similarity to the query against plasma cells in the TLS core and against non-retrieved plasma cells.

#### Cross-tissue retrieval and molecular characterisation of GBM niches

Glioblastoma (GBM) spatial niches were defined independently of SIGMMA by non-negative matrix factorisation (NMF) of cell2location-derived cell-state abundances from donor-matched Visium sections. Each spot was assigned to the niche with the highest relative enrichment, and 128 µm H&E crops centred on niche-assigned spots were used as SIGMMA queries. Query embeddings were compared by cosine similarity against 45,542 spatially registered H&E tiles from 20 Xenium sections of a Carnegie stage 17 human embryo. The top 20 reference tiles were retrieved per query without anatomical or molecular restrictions. Macro-scale embeddings were used for tissue-level anatomical comparisons and meso-scale embeddings for all subsequent molecular analyses. For each niche, reference tiles appearing among the top 20 matches of at least 5% of its query spots were retained. All annotated embryonic cells within these tiles were extracted and deduplicated within each niche, while allowing cells to contribute to multiple niche-associated retrieval populations.

To identify retrieval-associated gene signatures, embryonic cells retrieved by each GBM niche were compared with those retrieved by the remaining niches using the Wilcoxon rank-sum test (`scanpy.tl.rank_genes_groups`^212^) on log1p-normalised expression. Genes were ranked by their Wilcoxon test statistics, and the ten highest-ranked significant genes (Benjamini–Hochberg-adjusted p < 0.05) were selected to define each niche-specific signature. Signatures were scored across the original GBM Visium sections using `scanpy.tl.score_genes` on log1p-normalised expression, with expression-matched control genes as background. The resulting spatial score distributions were compared with the original niche annotations.

To characterise retrieval-associated biological programs, Reactome gene sets from MSigDB^213,214^ (C2 canonical pathways, CP; 2026.2.Hs) were scored using AUCell implemented in decoupler. To mitigate sparsity in Xenium expression profiles, embryonic cells were aggregated into non-overlapping metacells of approximately 20 transcriptionally similar cells, constructed separately for each tissue section and niche. Metacells were assembled using nearest-neighbour relationships in the scVI latent space, and raw counts were summed across constituent cells. AUCell scores were calculated from ranked metacell expression profiles without library-size normalisation and assigned to their constituent cells. Reactome activities were independently calculated for GBM Visium spots using the same pathway definitions and the gene universe measured by each assay.

For each niche, Reactome AUCell scores in retrieved embryonic cells were compared with those from the remaining niches using the Wilcoxon rank-sum test (`scanpy.tl.rank_genes_groups`), treating individual cells carrying metacell-derived scores as observations. Significant pathways (Benjamini–Hochberg-adjusted p < 0.05) were ranked by their Wilcoxon test statistics to identify niche-associated biological programs.

To assess cross-tissue pathway concordance, mean Reactome AUCell scores were calculated for each pathway across GBM Visium spots assigned to each niche and, independently, across unique embryonic cells from the corresponding retained meso-scale retrievals, weighting each cell equally. Pathways without Visium scores were excluded. For the developmental-like (dev-like) niche, Pearson correlation coefficients were calculated across pathways (`scipy.stats.pearsonr`) using their mean embryonic and GBM activities. Relationships were visualised using scatterplots with least-squares regression lines. Given the overlapping gene membership of Reactome pathways, correlations were interpreted as descriptive measures of cross-tissue concordance, with nominal *p*-values reported.

#### Multi-scale characterisation of liver niches

##### Samples and data

Four liver explant sections from four patients with primary sclerosing cholangitis, all Ishak stage 6, were profiled with the 10x Xenium 5K panel. Cells were segmented with default segmentation, yielding 1,344,566 cells after quality filtering. Counts were normalised and log1p-transformed. Cell types were annotated at three levels (L2, L3, L4); T and NK cells were subclustered separately, with scVI integration followed by Harmony, to yield the subtypes used throughout *(CD4 Naive/TCM*, *CD4 TEM*, *Th17*, *Treg*, *MAIT17*, *CD8 TEM*, *CD8 TRM*, *Cycling*, *NKT-like*, *lrNK*, *CD56dim cNK*, *SELL*⁺ *CD56bright NK*). Cells labelled as low quality were excluded from all analyses.

##### Expression embedding

For the atlas overview (Fig. S10a,b), the 1,062,705 cells passing quality control were embedded from all 5,001 panel genes. Log-normalised counts were centred and scaled (clipped at 10) and reduced to 50 principal components, which were corrected for section with Harmony; a 30-nearest-neighbour graph was built on the corrected components and projected with UMAP (minimum distance 0.3). All steps were run on an NVIDIA A100 GPU (80 GB) with rapids-singlecell (v0.16.1), cuML (v26.04) and CuPy (v14.2.0).

##### Niche definition

SIGMMA embeddings were computed as described above and clustered at the macro, meso and micro scales, giving the labels corresponding to the embedding they were discovered. Niches were annotated based on review of their cell-type composition, spatial distribution and the matched H&E. H&Es were annotated by a liver pathologist for recognisable histological features.

##### Portal-to-lobular axis

Macro niches were grouped into a portal/septal set (bile duct, ductular reaction, ductular reaction–parenchymal interface, portal vasculature, portal stroma, fibrotic septum, immune-infiltrated fibrotic septum, lymphoid aggregate) and a lobular set (lobular parenchyma, perisinusoidal parenchyma, hepatic sinusoid). For every cell, a signed depth was computed within each section as the Euclidean distance to the nearest cell of the portal/septal set minus the distance to the nearest cell of the lobular set, in µm, so that zero marks the interface, negative values lie within portal tracts or septa and positive values within the parenchyma. Enrichment of lymphoid subtypes was computed in sliding windows of 100 µm, sampled every 20 µm, as the log2 ratio of a subtype’s share of T and NK cells in the window to its share across the section, taken as the median across the four sections. Windows with fewer than 200 cells in a section were excluded for that section; windows were plotted where at least three sections contributed. Consistency dots mark windows in which all contributing sections agreed in direction with |log2| ≥ 0.5. The same windows were used for the *CXCL16*⁺ endothelial and cytotoxic-niche tracks.

##### Th17 states at the ductular reaction

Th17 cells in ductular reaction niches (ductular reaction, ductular reaction–parenchymal interface) were compared with Th17 cells in lymphoid niches (lymphoid aggregate, immune-infiltrated fibrotic septum) by Wilcoxon rank-sum test with tie correction on log-normalised counts. Genes were selected by filtering by *p_adj_* < 0.05 and logFC > 2.0.

##### Ligand–receptor analysis

Predicted interactions between Th17 cells and cholangiocytes were computed with LIANA+ using the consensus resource, restricted to pairs whose subunits are on the Xenium panel; interactions were called by specificity rank ≤ 0.05. For the *CD100* inflow analysis, a Delaunay neighbourhood graph was built per section and edges longer than 50 µm were removed, since 0.1–0.2% of Delaunay edges span tissue gaps of up to 7 mm. A three-hop connectivity graph was derived from the pruned graph, excluding self-connections, and *liana.mt.inflow* was run with *SEMA4D* as ligand and *PLXNB2*, *ERBB2* and *MET* as receptors, with Th17 cells as senders. Cholangiocytes with a non-zero inflow score for any of the three pairs, that is with a *SEMA4D*-expressing Th17 cell within three hops and receptor expression of their own, were classed as Th17-interacting; the remainder of ductular-reaction cholangiocytes as DR Non-Th17. Expression of reactive cholangiocyte genes (*PLEC, KLF5, ITGB4, CCN1, ITGB6, ANXA2, TNFRSF12A, MYC*) was compared between the two ductular-reaction groups by Wilcoxon rank-sum test with tie correction, and per-patient detection differences were used to record how many patients agreed in direction with the pooled estimate.

For the *CXCL16* analysis, endothelial cells were split by *CXCL16* detection (≥1 count) and LIANA+ *rank_aggregate* was run on the niche neighbourhood, defined as cells of the cytotoxic niche together with any cell within 30 µm of a niche lymphocyte, with the four sections pooled, 200 permutations and an expression proportion threshold of 0.05. The *CXCL16*–*CXCR6* panel shows only cell types with a predicted edge.

##### Intralobular cytotoxic niche

Niche composition was computed over all four sections pooled, as the proportion of niche cells per L3 cell type, with types below 5% grouped as Other. NK and CD8⁺ T subtypes are shown as proportions of the subtyped cells of those two lineages; cells assigned to a lineage but not to a subtype were excluded.

##### Hepatocyte interferon response

Hepatocytes outside the cytotoxic niche were scored for an IFN-γ-response module (*STAT1, IRF1, CXCL9, CXCL10, CXCL11, IDO1, GBP1, GBP5, CIITA, TAP1, TAP2, SOCS1, WARS, UBD, APOL1, APOL6, ICAM1, CD274, IL18BP*) and a type I IFN module (*STAT2, IRF7, IFI44L, IFIT1, IFIT2, IFIT3, MX1, OAS1, OAS3, RSAD2, HERC6, DDX58, IFIH1, PLSCR1*) with *scanpy.tl.score_genes*, restricted to the genes present on the panel. Both modules were defined a priori from the literature. Scores were z-scored within the section and then replaced by the residual of a linear model on the number of genes detected per cell, *EEF1G* expression and section, to adjust for transcript capture. Centroid-to-centroid distances were computed within each section to the nearest niche CD8 T cell (*CD8 TRM, CD8 TEM, MAIT17* within the niche) and the nearest niche NK cell (*lrNK, CD56dim cNK, SELL*⁺ *CD56bright NK* within the niche). Because the two lineages co-localise, the CD8 curves use only hepatocytes with no niche NK cell within 30 µm, and the NK curves only hepatocytes with no T cell within 30 µm. Distance bins were <15, 15–30, 30–60, 60–120, 120–250 and 250–500 µm; bins with fewer than 50 hepatocytes in a section were omitted for that section.

Near-versus-far estimates compare hepatocytes at <15 µm with those at ≥120 µm, as the coefficient of a contact indicator in a linear model per section that also includes the log-transformed counts of myeloid, B and, for the CD8 side, non-CD8 T cells within 30 µm, with 95% confidence intervals from the model. The spillover-filtered hepatocyte subset comprises module genes whose mean expression in each neighbouring cell class (niche CD8 T, niche NK, lobular myeloid, lobular endothelial) was lower than in hepatocytes more than 100 µm from any T or NK cell; two genes met this criterion (*UBD, APOL1*). As a further control, the same near-versus-far estimates were computed with hepatocytes additionally matched on quintiles of a hepatocyte-identity score (*CPS1, BHMT, CYP2C8, CYP2C9, SLC22A1, SLC10A1, HPD, AGXT, APOB, AHSG, ITIH1, SLC2A2, F2, CFHR1, CP, PLG, CFB, SERPINA3*) and of the number of genes detected per cell.

##### Endothelial CXCL16

Endothelial cells were identified from L3 labels (LSEC and other endothelial subsets). The proportion expressing *CXCL16* (≥1 count) was computed in the sliding windows described above. As a control for transcript spillover from Kupffer cells, which also express CXCL16, the lobular-versus-portal comparison was repeated in endothelial cells with no Kupffer cell or macrophage within 30 µm.

##### External single-cell data

Published liver single-cell and single-nucleus data were obtained from Andrews et al.^164^ and Ramachandran et al.^17^. Cell-type labels were taken from the original annotations without re-clustering. CD4 memory T cells were gated per cell on raw counts: Th17 as *CCR6*⁺ and *RORC*⁺ or *KLRB1*⁺ without *CXCR3* or *TBX21*; Th1 as *CXCR3*⁺ or *TBX21*⁺ without *CCR6*; Th1/17 as *CCR6*⁺ and *RORC*⁺ or *KLRB1*⁺ with *CXCR3*⁺ or *TBX21*⁺. Naive, regulatory, MAIT and CD8 cells were excluded by their author labels. For Fig. 6e, the Th17 lineage of each patient (Th17 plus Th1/17) was normalised to 100%. For Fig. 6f, the percentage of *BCL2*⁺ cells among Th17 was divided by that among Th1 cells of the same patient, on a log2 scale, for patients with at least 10 cells of each state. For *CXCL16* in LSECs, expression was normalised to 10,000 counts per cell and log1p-transformed, and compared between author-labelled ppLSEC and cvLSEC as the mean per patient, for patients with at least 20 cells of each subtype.

##### H&E-only prediction on a held-out section

Section DF1 was excluded from SIGMMA training and used only for evaluation; prediction heads were trained on DF8, DF19 and DF20. Per-cell labels were defined from the spatial transcriptomics of each section: tissue compartment (portal/septal or intralobular, from the macro niches defined above), lymphocyte identity (T or NK cell), membership of the intralobular cytotoxic micro niche, and lymphocyte lineage (CD4⁺ T, CD8⁺ T, NK or cycling T cell). Lineage was derived from the fine T/NK subtype calls, which were taken as authoritative where they disagreed with the atlas-wide L3 annotation; cells without a subtype call were excluded from the lineage task. A linear classifier (1×1 convolution) was trained on the 16×16 patch-token grid of SIGMMA’s LoRA-adapted UNI2-h encoder using cross-entropy loss. Token labels were assigned by majority vote among cells centred within each token; tokens with no eligible cells were masked from the loss. Per-cell probabilities were obtained by pooling token logits weighted by their overlap area with Xenium cell segmentations, applying softmax and averaging across three random seeds. Each task was evaluated on DF1 only: compartment on all portal/septal and intralobular cells, lymphocyte identity on all cells, niche membership on intralobular cells, and lineage on lymphocytes; these subsets were selected using the ground-truth labels. Performance was summarised as AUROC and as AUPRC relative to the prevalence of the positive class, with 95% confidence intervals from a spatial block bootstrap in which 250 µm tiles were resampled with replacement (200 resamples). NK versus CD8⁺ T cell discrimination used the score p(NK)/[p(NK) + p(CD8⁺ T)].

To evaluate niche prediction against a target independent of SIGMMA, intralobular tissue was redefined as hepatocyte-rich cells (≥50% hepatocytes among cells within 50 µm), and the infiltrate as cells within a given radius of at least one expression-defined NK or CD8⁺ T cell. Among radii of 10–30 µm and thresholds of one or two cells, the definition with the highest Jaccard index with the SIGMMA niche was selected (≥1 NK or CD8⁺ T cell within 10 µm), without reference to model performance. As controls, the model’s lymphocyte probability was used as a score for each niche target, either per cell or averaged over all cells within 10–30 µm; for each target the best-performing control is shown. Task and control scores were compared on identical cells, and the difference in AUROC was assessed with a paired spatial block bootstrap, resampling the same tiles for both scores.

##### Software

Analyses were performed in Python 3.12 using scanpy (v1.12.4), anndata (v0.13.3), squidpy (v1.8.3), LIANA+ (v1.10.0), NumPy (v2.4.6), SciPy (v1.17.1), pandas (v2.3.3), scikit-learn (v1.9.0) and Matplotlib (v3.11.1). GPU-accelerated preprocessing, Harmony integration and UMAP used rapids-singlecell (v0.16.1) with cuML (v26.04), cuDF (v26.04) and CuPy (v14.2.0), on CUDA 12.

## Data Availability

A list of datasets used for pretraining is available at [link](https://docs.google.com/spreadsheets/d/1uESJ-XrOtxi4gHUOfl8RmOtm1BuyowgTFZq8NK7z4PQ/edit?ups=sharing). A subset of curated H&E -ST Corpus 141M corpus will be released upon request.

## Code Availability

SIGMMA is available at PyPI (https://pypi.org/project/sigmma/) and source code is maintained at https://github.com/Lotfollahi-lab/SIGMMA. We additionally provide code used to harmonize and prepare data for pretraining https://github.com/Lotfollahi-lab/SIGMMA_preprocessing, and reproduce our experiments at https://github.com/Lotfollahi-lab/SIGMMA_reproducibility. Our SIGMMA-76M and SIGMMA-141M model checkpoints are released on Hugging Face under https://huggingface.co/lotfollahi-lab/SIGMMA-76M and https://huggingface.co/lotfollahi-lab/SIGMMA-141M.

## References

1. Liu, P. & Li, J. J. A unified framework for defining and analyzing spatial niches in spatial omics data analysis. Nat. Genet. 1–9 (2026).

2. Hickey, J. W. et al. Organization of the human intestine at single-cell resolution. Nature 619, 572–584 (2023).

3. Ma, L., Xiong, B., Liu, M. & Tan, K. Cellular neighborhoods in cancer. *Nat*. Cancer 7, 16–28 (2026).

4. Palla, G., Fischer, D. S., Regev, A. & Theis, F. J. Spatial components of molecular tissue biology. Nat Biotechnol 40, 308–318 (2022).

5. Armingol, E., Officer, A., Harismendy, O. & Lewis, N. E. Deciphering cell-cell interactions and communication from gene expression. Nat Rev Genet 22, 71–88 (2021).

6. Akbarnejad, A. et al. Mapping and reprogramming human tissue microenvironments with MintFlow. bioRxiv 2025.06.24.661094 Preprint at 10.1101/2025.06.24.661094 (2025).

7. Birk, S. et al. Quantitative characterization of cell niches in spatially resolved omics data. Nat. Genet. 57, 897–909 (2025).

8. Varrone, M., Tavernari, D., Santamaria-Martínez, A., Walsh, L. A. & Ciriello, G. CellCharter reveals spatial cell niches associated with tissue remodeling and cell plasticity. Nat Genet 56, 74–84 (2024).

9. Schürch, C. M. et al. Coordinated Cellular Neighborhoods Orchestrate Antitumoral Immunity at the Colorectal Cancer Invasive Front. Cell 183, 838 (2020).

10. Cranley, J. et al. Dynamics of human cardiogenesis and its disruption in trisomy 21. Nature 658, 1260–1271 (2026).

11. Dumoulin, B. et al. Spatial atlas of diabetic kidney disease reveals a B cell-rich subgroup. Nature 653, 1158–1169 (2026).

12. Levinsohn, J. et al. Single-cell spatial mapping of human kidney development implicates the microenvironment in guiding cell fate decisions. Nat. Genet. 58, 1877–1890 (2026).

13. Webb, S. et al. An integrated single cell and spatial omics atlas of human prenatal development. bioRxiv Preprint at 10.64898/2026.03.30.714220 (2026).

14. Stewart, B. J. et al. Spatiotemporal immune zonation of the human kidney. Science 365, 1461–1466 (2019).

15. Lake, B. B. et al. An atlas of healthy and injured cell states and niches in the human kidney. Nature 619, 585–594 (2023).

16. Yakubovsky, O. et al. A spatial atlas of the healthy human liver from live donors. Nature 653, 1148–1157 (2026).

17. Papachristoforou, E. et al. A human single-cell atlas identifies OLR1+ scar-associated macrophages as a potential therapeutic target for chronic liver disease. Nat. Genet. 58, 2550–2565 (2026).

18. Guilliams, M. et al. Spatial proteogenomics reveals distinct and evolutionarily conserved hepatic macrophage niches. Cell 185, 379–396.e38 (2022).

19. Chen, X. et al. A brain cell atlas integrating single-cell transcriptomes across human brain regions. Nat. Med. 30, 2679–2691 (2024).

20. Wang, J. C. et al. Spatial atlas of the human brain vasculature reveals specialized cell ensembles. Cell 189, 6125–6152.e8 (2026).

21. Han, L. et al. Single-cell spatial transcriptomic atlas of the whole mouse brain. Neuron 113, 2141–2160.e9 (2025).

22. Martin, O. P. et al. Single-cell atlas of human liver and blood immune cells across fatty liver disease stages reveals distinct signatures linked to liver dysfunction and fibrogenesis. Nat Immunol 26, 1596–1611 (2025).

23. Kuppe, C. et al. Spatial multi-omic map of human myocardial infarction. Nature 608, 766–777 (2022).

24. Steele, L. et al. Hidden immune memory niches in inflammatory skin diseases. bioRxivorg Preprint at 10.64898/2026.03.20.713219 (2026).

25. Mariathasan, S. et al. TGFβ attenuates tumour response to PD-L1 blockade by contributing to exclusion of T cells. Nature 554, 544–548 (2018).

26. Ghorani, E., Swanton, C. & Quezada, S. A. Cancer cell-intrinsic mechanisms driving acquired immune tolerance. Immunity 56, 2270–2295 (2023).

27. Teillaud, J.-L., Houel, A., Panouillot, M., Riffard, C. & Dieu-Nosjean, M.-C. Tertiary lymphoid structures in anticancer immunity. Nat. Rev. Cancer 24, 629–646 (2024).

28. Meylan, M. et al. Tertiary lymphoid structures generate and propagate anti-tumor antibody-producing plasma cells in renal cell cancer. Immunity 55, 527–541.e5 (2022).

29. Chen, D. S. & Mellman, I. Elements of cancer immunity and the cancer-immune set point. Nature 541, 321–330 (2017).

30. Fridman, W. H., Zitvogel, L., Sautès-Fridman, C. & Kroemer, G. The immune contexture in cancer prognosis and treatment. Nat. Rev. Clin. Oncol. 14, 717–734 (2017).

31. de Jong, G. et al. A spatiotemporal cancer cell trajectory underlies glioblastoma heterogeneity. Nature https://doi.org/10.1038/s41586-026-11234-8 (2026) doi:10.1038/s41586-026-11234-8.

32. Reynolds, G. et al. Developmental cell programs are co-opted in inflammatory skin disease. Science 371, eaba6500 (2021).

33. Sharma, A., Blériot, C., Currenti, J. & Ginhoux, F. Oncofetal reprogramming in tumour development and progression. Nat. Rev. Cancer 22, 593–602 (2022).

34. Liu, J. et al. An integrated TCGA Pan-Cancer Clinical Data Resource to drive high-quality survival outcome analytics. Cell 173, 400–416.e11 (2018).

35. Greene, F. L. & Sobin, L. H. The staging of cancer: a retrospective and prospective appraisal. CA Cancer J. Clin. 58, 180–190 (2008).

36. Naesens, M. et al. The Banff 2024 Kidney Meeting Report: Rejection as a spectrum of phenotypes and focus on differential diagnostic reasoning. Am. J. Transplant 26, 922–936 (2026).

37. Trimarchi, H. et al. Oxford Classification of IgA nephropathy 2016: an update from the IgA Nephropathy Classification Working Group. Kidney Int. 91, 1014–1021 (2017).

38. Mosli, M. H. et al. Development and validation of a histological index for UC. Gut 66, 50–58 (2017).

39. Bulten, W. et al. Automated deep-learning system for Gleason grading of prostate cancer using biopsies: a diagnostic study. Lancet Oncol. 21, 233–241 (2020).

40. Ström, P. et al. Artificial intelligence for diagnosis and grading of prostate cancer in biopsies: a population-based, diagnostic study. Lancet Oncol. 21, 222–232 (2020).

41. Skrede, O.-J. et al. Deep learning for prediction of colorectal cancer outcome: a discovery and validation study. Lancet 395, 350–360 (2020).

42. Chen, R. J. et al. Towards a general-purpose foundation model for computational pathology. Nat Med 30, 850–862 (2024).

43. Vorontsov, E. et al. A foundation model for clinical-grade computational pathology and rare cancers detection. Nat. Med. 30, 2924–2935 (2024).

44. Huang, Z., Bianchi, F., Yuksekgonul, M., Montine, T. J. & Zou, J. A visual-language foundation model for pathology image analysis using medical Twitter. Nat. Med. 29, 2307–2316 (2023).

45. Xu, H. et al. A whole-slide foundation model for digital pathology from real-world data. Nature 630, 181–188 (2024).

46. Ding, T. et al. A multimodal whole-slide foundation model for pathology. Nat. Med. 31, 3749–3761 (2025).

47. Zheng, L. et al. Pan-cancer single-cell landscape of tumor-infiltrating T cells. Science 374, abe6474 (2021).

48. Chu, Y. et al. Pan-cancer T cell atlas links a cellular stress response state to immunotherapy resistance. Nat. Med. 29, 1550–1562 (2023).

49. Bill, R. et al. CXCL9:SPP1 macrophage polarity identifies a network of cellular programs that control human cancers. Science 381, 515–524 (2023).

50. Caronni, N. et al. IL-1β+ macrophages fuel pathogenic inflammation in pancreatic cancer. Nature 623, 415–422 (2023).

51. Coudray, N. et al. Classification and mutation prediction from non-small cell lung cancer histopathology images using deep learning. Nat. Med. 24, 1559–1567 (2018).

52. Kather, J. N. et al. Pan-cancer image-based detection of clinically actionable genetic alterations. *Nat*. Cancer 1, 789–799 (2020).

53. Aswolinskiy, W. et al. Uncertainty-aware triage of microsatellite instability status in colorectal cancer from H&E-stained whole-slide images. *NPJ Precis*. Oncol. https://doi.org/10.1038/s41698-026-01581-0 (2026) doi:10.1038/s41698-026-01581-0.

54. Baumann, E. et al. MSAI-Path: Predicting microsatellite instability from routine histology slides without reinventing the wheel. Mod. Pathol. 39, 100932 (2026).

55. Schmauch, B. et al. A deep learning model to predict RNA-Seq expression of tumours from whole slide images. Nat. Commun. 11, 3877 (2020).

56. Hoang, D.-T. et al. A deep-learning framework to predict cancer treatment response from histopathology images through imputed transcriptomics. Nat Cancer 5, 1305–1317 (2024).

57. Lin, J.-R. et al. High-plex immunofluorescence imaging and traditional histology of the same tissue section for discovering image-based biomarkers. *Nat*. Cancer 4, 1036–1052 (2023).

58. Janesick, A. et al. High resolution mapping of the tumor microenvironment using integrated single-cell, spatial and in situ analysis. Nat Commun 14, 8353 (2023).

59. Ståhl, P. L. et al. Visualization and analysis of gene expression in tissue sections by spatial transcriptomics. Science 353, 78–82 (2016).

60. Goltsev, Y. et al. Deep profiling of mouse splenic architecture with CODEX multiplexed imaging. Cell 174, 968–981.e15 (2018).

61. Chen, K. H., Boettiger, A. N., Moffitt, J. R., Wang, S. & Zhuang, X. RNA imaging. Spatially resolved, highly multiplexed RNA profiling in single cells. Science 348, aaa6090 (2015).

62. Valanarasu, J. M. J. et al. Multimodal AI generates virtual population for tumor microenvironment modeling. Cell 189, 386–400.e19 (2026).

63. Wu, E. et al. ROSIE: AI generation of multiplex immunofluorescence staining from histopathology images. Nat. Commun. 16, 7633 (2025).

64. Andani, S. et al. Histopathology-based protein multiplex generation using deep learning. *Nat*. Mach. Intell. 7, 1292–1307 (2025).

65. Moses, L. & Pachter, L. Museum of spatial transcriptomics. Nat. Methods 19, 534–546 (2022).

66. Tejada-Lapuerta, A. et al. Nicheformer: a foundation model for single-cell and spatial omics. Nat Methods 22, 2525–2538 (2025).

67. Wang, C. et al. scGPT-spatial: continual pretraining of single-cell foundation model for spatial transcriptomics. biorxiv 2025–2002 (2025).

68. Blampey, Q. et al. Novae: a graph-based foundation model for spatial transcriptomics data. Nature Methods 22, 2539–2550 (2025).

69. Birk, S. et al. Multi-scale modeling of human tissues from spatial transcriptomics with TERRA. bioRxiv Preprint at 10.64898/2026.07.29.741565 (2026).

70. Martínez-de-Morentin, X. et al. Benchmarking segmentation methods for spatial transcriptomics. Nat. Methods https://doi.org/10.1038/s41592-026-03272-x (2026) doi:10.1038/s41592-026-03272-x.

71. Jia, Y., Liu, J., Chen, L., Zhao, T. & Wang, Y. THItoGene: a deep learning method for predicting spatial transcriptomics from histological images. Brief Bioinform 25, (2023).

72. Han, J., Zheng, H., Chen, D. Z. & Wang, C. STNet: An End-to-End Generative Framework for Synthesizing Spatiotemporal Super-Resolution Volumes. IEEE Trans Vis Comput Graph 28, 270–280 (2022).

73. Zhang, P. et al. Systematic inference of super-resolution cell spatial profiles from histology images. Nat Commun 16, 1838 (2025).

74. Chen, W., et al. A visual-omics foundation model to bridge histopathology image with transcriptomics. Res Sq Preprint at 10.21203/rs.3.rs-5183775/v1 (2025).

75. Schroeder, A. et al. Scaling up spatial transcriptomics for large-sized tissues: uncovering cellular-level tissue architecture beyond conventional platforms with iSCALE. Nat Methods 22, 1911–1922 (2025).

76. Gurarslan, D. et al. STORM: spatial transcriptomics optimization by resolution via matrix factorization. Brief Bioinform 27, (2026).

77. Fu, X. et al. Spatial gene expression at single-cell resolution from histology using deep learning with GHIST. Nat Methods 22, 1900–1910 (2025).

78. Gao, Z., Gu, C., Xiang, J., Luo, X. & Heng, P.-A. Towards Scalable Context-Aware Single-Cell Spatial Transcriptomics Prediction from Histology Images. arXiv preprint arXiv:2609. 36429 (2026).

79. Tran, M. et al. Pan-cancer virtual spatial transcriptomics from routine histology with Phoenix. bioRxiv 2026–2004 (2026).

80. He, B. et al. Integrating spatial gene expression and breast tumour morphology via deep learning. *Nat*. Biomed. Eng. 4, 827–834 (2020).

81. Pang, M., Su, K. & Li, M. Leveraging information in spatial transcriptomics to predict super-resolution gene expression from histology images in tumors. bioRxiv 2021.11.28.470212 Preprint at 10.1101/2021.11.28.470212 (2021).

82. Radford, A., et al. Learning transferable visual models from natural language supervision. International Conference on Machine Learning Preprint at 10.48550/arXiv.2103.00020 (2021).

83. Xie, R., et al. Spatially resolved gene Expression Prediction from H&E histology images via bi-modal contrastive learning. Conference on Neural Information Processing Systems Preprint at 10.48550/arXiv.2306.01859 (2023).

84. Chen, W. et al. A visual-omics foundation model to bridge histopathology with spatial transcriptomics. Nat Methods 22, 1568–1582 (2025).

85. Voorhees, E. M. & Tice, D. M. The TREC-8 question answering track. in Proceedings of the Language Resources and Evaluation Conference (European Language Resources Association (ELRA), 2000). doi:10.63317/23pge4fs6tdc.

86. Li, X. et al. COCO-CN for cross-lingual image tagging, captioning, and retrieval. IEEE Trans. Multimedia 21, 2347–2360 (2019).

87. Vendrow, E. et al. INQUIRE: A natural world text-to-image retrieval benchmark. in Advances in Neural Information Processing Systems 37 126500–126514 (Neural Information Processing Systems Foundation, Inc. (NeurIPS), San Diego, California, USA, 2024).

88. Li, W. et al. HiST: Histological images reconstruct tumor spatial transcriptomics via MultiScale fusion deep learning. Adv. Sci. (Weinh.) 13, e14351 (2026).

89. Ruiz, D., et al. Completing Spatial Transcriptomics data for gene expression prediction benchmarking. arXiv [cs.CV] Preprint at 10.48550/arXiv.2505.02980 (2025).

90. Mejia, G., Cárdenas, P., Ruiz, D., Castillo, A. & Arbeláez, P. SEPAL: Spatial gene expression prediction from local graphs. arXiv [cs.CV] Preprint at 10.48550/arXiv.2309.01036 (2023).

91. Verma, R. et al. MoNuSAC2020: A multi-organ nuclei segmentation and classification challenge. IEEE Trans. Med. Imaging 40, 3413–3423 (2021).

92. kaiko.ai, Gatopoulos, I., Känzig, N., Moser, R. & Otálora, S. eva: Evaluation framework for pathology foundation models. in Medical Imaging with Deep Learning (2024).

93. Kumar, N. et al. A dataset and a technique for generalized nuclear segmentation for computational pathology. IEEE Trans. Med. Imaging 36, 1550–1560 (2017).

94. Kirillov, A., He, K., Girshick, R., Rother, C. & Dollár, P. Panoptic segmentation. in 2019 IEEE/CVF conference on computer vision and pattern recognition (CVPR) 9396–9405 (Ieee, 2019).

95. Graham, S. et al. Hover-Net: Simultaneous segmentation and classification of nuclei in multi-tissue histology images. Med. Image Anal. 58, 101563 (2019).

96. Matthews, B. W. Comparison of the predicted and observed secondary structure of T4 phage lysozyme. Biochim. Biophys. Acta 405, 442–451 (1975).

97. Chicco, D. & Jurman, G. The advantages of the Matthews correlation coefficient (MCC) over F1 score and accuracy in binary classification evaluation. BMC Genomics 21, 6 (2020).

98. Pedregosa, F. et al. Scikit-learn: Machine Learning in Python. J. Mach. Learn. Res. 12, 2825–2830 (2011).

99. Sautès-Fridman, C., Petitprez, F., Calderaro, J. & Fridman, W. H. Tertiary lymphoid structures in the era of cancer immunotherapy. Nat. Rev. Cancer 19, 307–325 (2019).

100. Schumacher, T. N. & Thommen, D. S. Tertiary lymphoid structures in cancer. Science 375, eabf9419 (2022).

101. Zhang, G., et al. Lymphotoxin β receptor and tertiary lymphoid organs shape acute and chronic allograft rejection. *JCI Insight* 9, e177555 (2024).

102. Ruddle, N. H. Posttransplant tertiary lymphoid organs. Transplantation 108, 1090–1099 (2024).

103. Thaunat, O. et al. Lymphoid neogenesis in chronic rejection: evidence for a local humoral alloimmune response. Proc. Natl. Acad. Sci. U. S. A. 102, 14723–14728 (2005).

104. Jafree, D. J. et al. Organ-specific features of human kidney lymphatics are disrupted in chronic transplant rejection. J. Clin. Invest. 135, e168962 (2025).

105. Cabrita, R. et al. Tertiary lymphoid structures improve immunotherapy and survival in melanoma. Nature 577, 561–565 (2020).

106. Helmink, B. A. et al. B cells and tertiary lymphoid structures promote immunotherapy response. Nature 577, 549–555 (2020).

107. Petitprez, F. et al. B cells are associated with survival and immunotherapy response in sarcoma. Nature 577, 556–560 (2020).

108. Vanhersecke, L. et al. Mature tertiary lymphoid structures predict immune checkpoint inhibitor efficacy in solid tumors independently of PD-L1 expression. *Nat*. Cancer 2, 794–802 (2021).

109. Sharma, A. et al. Onco-fetal reprogramming of endothelial cells drives immunosuppressive macrophages in hepatocellular carcinoma. Cell 183, 377–394.e21 (2020).

110. Neftel, C. et al. An integrative model of cellular states, plasticity, and genetics for glioblastoma. Cell 178, 835–849.e21 (2019).

111. Couturier, C. P. et al. Single-cell RNA-seq reveals that glioblastoma recapitulates a normal neurodevelopmental hierarchy. Nat. Commun. 11, 3406 (2020).

112. Saraswat, M. et al. Decoding the regulatory programs governing glioblastoma plasticity. Nature 1–11 (2026).

113. Kleshchevnikov, V. et al. Cell2location maps fine-grained cell types in spatial transcriptomics. Nat. Biotechnol. 40, 661–671 (2022).

114. AUCell: Analysis of “gene Set” Activity in Single-Cell RNA-Seq Data. R/Bioconductor Package. (2016).

115. Cox, E. T. et al. Developmental regulation of neural cell adhesion molecule in human prefrontal cortex. Neuroscience 162, 96–105 (2009).

116. Ge, W. et al. Human organoid tumor transplantation identifies functional glioblastoma-microenvironment communication mediated by PTPRZ1. Cell Rep. 45, 116848 (2026).

117. Papadimitriou, E. & Kanellopoulou, V. K. Protein tyrosine phosphatase receptor zeta 1 as a potential target in cancer therapy and diagnosis. Int. J. Mol. Sci. 24, 8093 (2023).

118. Tchorz, J. S. et al. Constitutive Notch2 signaling in neural stem cells promotes tumorigenic features and astroglial lineage entry. Cell Death Dis. 3, e325 (2012).

119. Dimitrov, D. et al. LIANA+ provides an all-in-one framework for cell-cell communication inference. Nat. Cell Biol. 26, 1613–1622 (2024).

120. Young, M. D. et al. Single-cell transcriptomes from human kidneys reveal the cellular identity of renal tumors. Science 361, 594–599 (2018).

121. Mitchell, T. J. et al. Timing the landmark events in the evolution of clear cell renal cell cancer: TRACERx renal. Cell 173, 611–623.e17 (2018).

122. Turajlic, S. et al. Deterministic evolutionary trajectories influence primary tumor growth: TRACERx Renal. Cell 173, 595–610.e11 (2018).

123. Jespersen, J., Lindgaard, C., Iisager, L., Ahrenfeldt, J. & Lyskjær, I. Lessons learned from spatial transcriptomic analyses in clear-cell renal cell carcinoma. Nat. Rev. Urol. 22, 726–734 (2025).

124. Stewart, G. D. et al. The multispeciality approach to the management of localised kidney cancer. Lancet 400, 523–534 (2022).

125. Stewart, G. D. et al. Carbonic anhydrase 9 expression increases with vascular endothelial growth factor-targeted therapy and is predictive of outcome in metastatic clear cell renal cancer. Eur Urol 66, 956–963 (2014).

126. Oosterwijk, E. et al. Monoclonal antibody G 250 recognizes a determinant present in renal-cell carcinoma and absent from normal kidney. Int. J. Cancer 38, 489–494 (1986).

127. Liao, S. Y., Aurelio, O. N., Jan, K., Zavada, J. & Stanbridge, E. J. Identification of the MN/CA9 protein as a reliable diagnostic biomarker of clear cell carcinoma of the kidney. Cancer Res. 57, 2827–2831 (1997).

128. Narlis, M., Grote, D., Gaitan, Y., Boualia, S. K. & Bouchard, M. Pax2 and pax8 regulate branching morphogenesis and nephron differentiation in the developing kidney. J. Am. Soc. Nephrol. 18, 1121–1129 (2007).

129. Ng-Blichfeldt, J.-P., Stewart, B. J., Clatworthy, M. R., Williams, J. M. & Röper, K. Identification of a core transcriptional program driving the human renal mesenchymal-to-epithelial transition. Dev. Cell 59, 595–612.e8 (2024).

130. Patel, S. A. et al. The renal lineage factor PAX8 controls oncogenic signalling in kidney cancer. Nature 606, 999–1006 (2022).

131. Tong, G.-X. et al. Expression of PAX8 in normal and neoplastic renal tissues: an immunohistochemical study. Mod. Pathol. 22, 1218–1227 (2009).

132. Barr, M. L. et al. PAX-8 expression in renal tumours and distant sites: a useful marker of primary and metastatic renal cell carcinoma? J. Clin. Pathol. 68, 12–17 (2015).

133. Bleu, M. et al. PAX8 activates metabolic genes via enhancer elements in Renal Cell Carcinoma. Nat. Commun. 10, 3739 (2019).

134. Cancer Genome Atlas Research Network. Comprehensive molecular characterization of clear cell renal cell carcinoma. Nature 499, 43–49 (2013).

135. Gorbokon, N. et al. PAX8 expression in cancerous and non-neoplastic tissue: a tissue microarray study on more than 17,000 tumors from 149 different tumor entities. Virchows Arch. 485, 491–507 (2024).

136. Warren, A. Y. & Harrison, D. WHO/ISUP classification, grading and pathological staging of renal cell carcinoma: standards and controversies. World J. Urol. 36, 1913–1926 (2018).

137. Leibovich, B. C. et al. Prediction of progression after radical nephrectomy for patients with clear cell renal cell carcinoma: a stratification tool for prospective clinical trials. Cancer 97, 1663–1671 (2003).

138. Vano, Y.-A. et al. Nivolumab, nivolumab-ipilimumab, and VEGFR-tyrosine kinase inhibitors as first-line treatment for metastatic clear-cell renal cell carcinoma (BIONIKK): a biomarker-driven, open-label, non-comparative, randomised, phase 2 trial. Lancet Oncol. 23, 612–624 (2022).

139. Brannon, A. R. et al. Molecular stratification of clear cell renal cell carcinoma by consensus clustering reveals distinct subtypes and survival patterns. Genes Cancer 1, 152–163 (2010).

140. Beuselinck, B. et al. Molecular subtypes of clear cell renal cell carcinoma are associated with sunitinib response in the metastatic setting. Clin. Cancer Res. 21, 1329–1339 (2015).

141. Sato, Y. et al. Integrated molecular analysis of clear-cell renal cell carcinoma. Nat. Genet. 45, 860–867 (2013).

142. Braun, D. A. et al. Interplay of somatic alterations and immune infiltration modulates response to PD-1 blockade in advanced clear cell renal cell carcinoma. Nat Med 26, 909–918 (2020).

143. Zhang, C. et al. Regulatory T cells and matrix-producing cancer associated fibroblasts contribute on the immune resistance and progression of prognosis related tumor subtypes in ccRCC. Sci. Rep. 15, 20533 (2025).

144. Wang, M. et al. Cancer-associated fibroblasts in clear cell renal cell carcinoma: functional heterogeneity, tumor microenvironment crosstalk, and therapeutic opportunities. Front. Immunol. 16, 1617968 (2025).

145. Zhao, H., Ji, Y. & Liang, C. Solute carrier family 6 member 3 promotes the development of clear cell renal cell carcinoma by enhancing glycolysis and inhibiting ferroptosis. Cytojournal 22, 65 (2025).

146. Hansson, J. et al. Overexpression of functional SLC6A3 in clear cell renal cell carcinoma. Clin. Cancer Res. 23, 2105–2115 (2017).

147. Mura, M. et al. Identification and angiogenic role of the novel tumor endothelial marker CLEC14A. Oncogene 31, 293–305 (2012).

148. Huang, Q. B. et al. Endothelial Delta-like 4 (DLL4) promotes renal cell carcinoma hematogenous metastasis. Oncotarget 5, 3066–3075 (2014).

149. Ren, R. et al. SUMOylation fine-tunes endothelial HEY1 in the regulation of angiogenesis. Circ. Res. 134, 203–222 (2024).

150. Nezami, B. G. & MacLennan, G. T. Clear cell renal cell carcinoma: A comprehensive review of its histopathology, genetics, and differential diagnosis. Int. J. Surg. Pathol. 33, 265–280 (2025).

151. Cornillet, M., Geanon, D., Bergquist, A. & Björkström, N. K. Immunobiology of primary sclerosing cholangitis. Hepatology 82, 911–926 (2025).

152. Karlsen, T. H., Folseraas, T., Thorburn, D. & Vesterhus, M. Primary sclerosing cholangitis - a comprehensive review. J. Hepatol. 67, 1298–1323 (2017).

153. Ishak, K. et al. Histological grading and staging of chronic hepatitis. J. Hepatol. 22, 696–699 (1995).

154. Halpern, K. B. et al. Single-cell spatial reconstruction reveals global division of labour in the mammalian liver. Nature 542, 352–356 (2017).

155. Ben-Moshe, S. & Itzkovitz, S. Spatial heterogeneity in the mammalian liver. Nat. Rev. Gastroenterol. Hepatol. 16, 395–410 (2019).

156. Gola, A. et al. Commensal-driven immune zonation of the liver promotes host defence. Nature 589, 131–136 (2021).

157. Sato, K. et al. Ductular reaction in liver diseases: Pathological mechanisms and translational significances. Hepatology 69, 420–430 (2019).

158. Gupta, V., Sehrawat, T. S., Pinzani, M. & Strazzabosco, M. Portal fibrosis and the ductular reaction: Pathophysiological role in the progression of liver disease and translational opportunities. Gastroenterology 168, 675–690 (2025).

159. Zimmer, C. L. et al. A biliary immune landscape map of primary sclerosing cholangitis reveals a dominant network of neutrophils and tissue-resident T cells. Sci. Transl. Med. 13, eabb3107 (2021).

160. Xiong, J., et al. Immune cell remodelling and the peribiliary immune niche in primary biliary cholangitis: from initiation to chronicity. eGastroenterology 4, e100526 (2026).

161. Thomann, S. et al. An immunobiliary single-cell atlas resolves crosstalk between type 2 conventional dendritic cells and γδ T cells in cholangitis. Nat. Commun. 17, 3455 (2026).

162. Wang, Y. et al. Macrophages drive a fibrogenic gene program of periductal fibroblasts in pediatric primary sclerosing cholangitis. Immunology Preprint at https://www.biorxiv.org/content/10.1101/2025.08.14.670195v1.full.pdf (2025).

163. Sjöblom, N. et al. Chronic cholestasis detection by a novel tool: automated analysis of cytokeratin 7-stained liver specimens. Diagn. Pathol. 16, 41 (2021).

164. Andrews, T. S. et al. Single-cell, single-nucleus, and spatial RNA sequencing of the human liver identifies cholangiocyte and mesenchymal heterogeneity. Hepatol. Commun. 6, 821–840 (2022).

165. Kouroumalis, E., Tsomidis, I. & Voumvouraki, A. An integrated pathogenetic model of primary biliary cholangitis. Livers 5, 15 (2025).

166. Kielbassa, K. et al. Differential expression pattern of Bcl-2 family members in B and T cells in systemic lupus erythematosus and rheumatoid arthritis. Arthritis Res. Ther. 25, 225 (2023).

167. Rosetti, F., Madera-Salcedo, I. K., Rodríguez-Rodríguez, N. & Crispín, J. C. Regulation of activated T cell survival in rheumatic autoimmune diseases. Nat. Rev. Rheumatol. 18, 232–244 (2022).

168. Lee, Y. et al. Induction and molecular signature of pathogenic TH17 cells. Nat. Immunol. 13, 991–999 (2012).

169. Rani, L. et al. IL-3 regulates the differentiation of pathogenic Th17 cells. Eur. J. Immunol. 52, 1842–1858 (2022).

170. Srivastava, R. K. et al. IL-3 attenuates collagen-induced arthritis by modulating the development of Foxp3+ regulatory T cells. J. Immunol. 186, 2262–2272 (2011).

171. Peng, Z.-W. et al. Integrin αvβ6 critically regulates hepatic progenitor cell function and promotes ductular reaction, fibrosis, and tumorigenesis: Liver Biology/Pathobiology. Hepatology 63, 217–232 (2016).

172. Jiang, X. et al. Cholangiocytes modulate CD100 expression in the liver and facilitate pathogenic T-helper 17 cell differentiation. Gastroenterology 166, 667–679 (2024).

173. Andrews, T. S. et al. Single-cell, single-nucleus, and spatial transcriptomics characterization of the immunological landscape in the healthy and PSC human liver. J. Hepatol. 80, 730–743 (2024).

174. Ravichandran, G. et al. Interferon-γ-dependent immune responses contribute to the pathogenesis of sclerosing cholangitis in mice. J. Hepatol. 71, 773–782 (2019).

175. Wang, D.-P. et al. Apolipoprotein L1 is transcriptionally regulated by SP1, IRF1 and IRF2 in hepatoma cells. FEBS Lett. 594, 3108–3121 (2020).

176. Li, H. et al. Identification and verification of ubiquitin D as a gene associated with hepatitis C virus-induced hepatocellular carcinoma. Intervirology 65, 195–205 (2022).

177. Hudspeth, K. et al. Human liver-resident CD56(bright)/CD16(neg) NK cells are retained within hepatic sinusoids via the engagement of CCR5 and CXCR6 pathways. J. Autoimmun. 66, 40–50 (2016).

178. Hegde, N. et al. Similar image search for histopathology: SMILY. NPJ Digit. Med. 2, 56 (2019).

179. Chen, C. et al. Fast and scalable search of whole-slide images via self-supervised deep learning. *Nat*. Biomed. Eng. 6, 1420–1434 (2022).

180. Kanemaru, K. et al. Spatially resolved multiomics of human cardiac niches. Nature 619, 801–810 (2023).

181. Kaelin, W. G., Jr. The von Hippel-Lindau tumour suppressor protein: O2 sensing and cancer. Nat. Rev. Cancer 8, 865–873 (2008).

182. Quintanal-Villalonga, Á. et al. Lineage plasticity in cancer: a shared pathway of therapeutic resistance. Nat. Rev. Clin. Oncol. 17, 360–371 (2020).

183. Delahunt, B. et al. The International Society of Urological Pathology (ISUP) grading system for renal cell carcinoma and other prognostic parameters. Am. J. Surg. Pathol. 37, 1490–1504 (2013).

184. Leibovich, B. C. et al. Carbonic anhydrase IX is not an independent predictor of outcome for patients with clear cell renal cell carcinoma. J. Clin. Oncol. 25, 4757–4764 (2007).

185. Camp, S. Y. et al. Single-cell epigenetic profiling reveals a tumor-intrinsic interferon response program in ccRCC tied to poor prognosis and BAP1 loss. Sci. Adv. 12, eadv5457 (2026).

186. Braun, D. A. et al. Progressive immune dysfunction with advancing disease stage in renal cell carcinoma. Cancer Cell 39, 632–648.e8 (2021).

187. Yao, J. et al. Pseudocapsule status combined with pathological parameters predicts prognosis in renal cell carcinoma. Front. Oncol. 16, 1779539 (2026).

188. Xi, W. et al. Evaluation of tumor pseudocapsule status and its prognostic significance in renal cell carcinoma. J. Urol. 199, 915–920 (2018).

189. Xi, W., Hou, Y., Hou, J. & Guo, J. Pseudocapsule thickness is positively associated with prognosis in patients with clear cell renal cell carcinoma. BMC Cancer 25, 279 (2025).

190. Joung, J. W., Oh, H. K., Lee, S. J., Kim, Y. A. & Jung, H. J. Significance of intratumoral fibrosis in clear cell renal cell carcinoma. J. Pathol. Transl. Med. 52, 323–330 (2018).

191. Han, S. et al. Intratumoral fibrosis and patterns of immune infiltration in clear cell renal cell carcinoma. BMC Cancer 22, 661 (2022).

192. Motzer, R. J. et al. Molecular subsets in renal cancer determine outcome to checkpoint and angiogenesis blockade. Cancer Cell 38, 803–817.e4 (2020).

193. McDermott, D. F. et al. Clinical activity and molecular correlates of response to atezolizumab alone or in combination with bevacizumab versus sunitinib in renal cell carcinoma. Nat. Med. 24, 749–757 (2018).

194. Sun, R. & Gao, B. Negative regulation of liver regeneration by innate immunity (natural killer cells/interferon-gamma). Gastroenterology 127, 1525–1539 (2004).

195. Horras, C. J., Lamb, C. L. & Mitchell, K. A. Regulation of hepatocyte fate by interferon-γ. Cytokine Growth Factor Rev. 22, 35–43 (2011).

196. Jeong, W.-I., Park, O., Radaeva, S. & Gao, B. STAT1 inhibits liver fibrosis in mice by inhibiting stellate cell proliferation and stimulating NK cell cytotoxicity. Hepatology 44, 1441–1451 (2006).

197. Thibaut, R. et al. Bystander IFN-γ activity promotes widespread and sustained cytokine signaling altering the tumor microenvironment. *Nat*. Cancer 1, 302–314 (2020).

198. Hoekstra, M. E. et al. Long-distance modulation of bystander tumor cells by CD8+ T cell-secreted IFNγ. *Nat*. Cancer 1, 291–301 (2020).

199. Liu, Y., Beyer, A. & Aebersold, R. On the dependency of cellular protein levels on mRNA abundance. Cell 165, 535–550 (2016).

200. Lomakin, A. et al. Spatial genomics maps the structure, nature and evolution of cancer clones. Nature 611, 594–602 (2022).

201. Engblom, C. et al. Spatial transcriptomics of B cell and T cell receptors reveals lymphocyte clonal dynamics. Science 382, eadf8486 (2023).

202. Fernández-Sanromán, Á. et al. Tracking nongenetic evolution from primary to metastatic ccRCC: TRACERx Renal. Cancer Discov. 15, OF1–OF23 (2025).

203. Neidlinger, P. et al. Benchmarking foundation models as feature extractors for weakly supervised computational pathology. *Nat*. Biomed. Eng. 10, 1113–1123 (2026).

204. Howard, F. M. et al. The impact of site-specific digital histology signatures on deep learning model accuracy and bias. Nat. Commun. 12, 4423 (2021).

205. Jaume, G. et al. HEST-1k: A Dataset For Spatial Transcriptomics and Histology Image Analysis. in Advances in Neural Information Processing Systems 37 53798–53833 (Neural Information Processing Systems Foundation, Inc. (NeurIPS), San Diego, California, USA, 2024).

206. Chen, Y.-A. & Watson, C. labsyspharm/palom: v2025.7.1. Zenodo 10.5281/ZENODO.17039386 (2025).

207. Schreiber, B. A. et al. Rapid artefact removal and H&E-stained tissue segmentation. Sci. Rep. 14, 309 (2024).

208. Palla, G. et al. Squidpy: a scalable framework for spatial omics analysis. Nat Methods 19, 171–178 (2022).

209. Wu, C., Macleod, I. & Su, A. I. BioGPS and MyGene.info: organizing online, gene-centric information. Nucleic Acids Res. 41, D561–5 (2013).

210. van den Oord, A., Li, Y. & Vinyals, O. Representation learning with Contrastive Predictive Coding. arXiv [cs.LG] Preprint at 10.48550/arXiv.1807.03748 (2018).

211. Oquab, M., et al. DINOv2: Learning Robust Visual Features without Supervision. Transactions on Machine Learning Research https://openreview.net/forum?id=a68SUt6zFt (2024).

212. Wolf, F. A., Angerer, P. & Theis, F. J. SCANPY: large-scale single-cell gene expression data analysis. Genome Biol 19, 15 (2018).

213. Subramanian, A. et al. Gene set enrichment analysis: a knowledge-based approach for interpreting genome-wide expression profiles. Proc. Natl. Acad. Sci. U. S. A. 102, 15545–15550 (2005).

214. Liberzon, A. et al. Molecular signatures database (MSigDB) 3.0. Bioinformatics 27, 1739–1740 (2011).

