## Supplementary Material for "Multiscale histopathology informed by spatial transcriptomics enables virtual patient and tissue phenotyping"

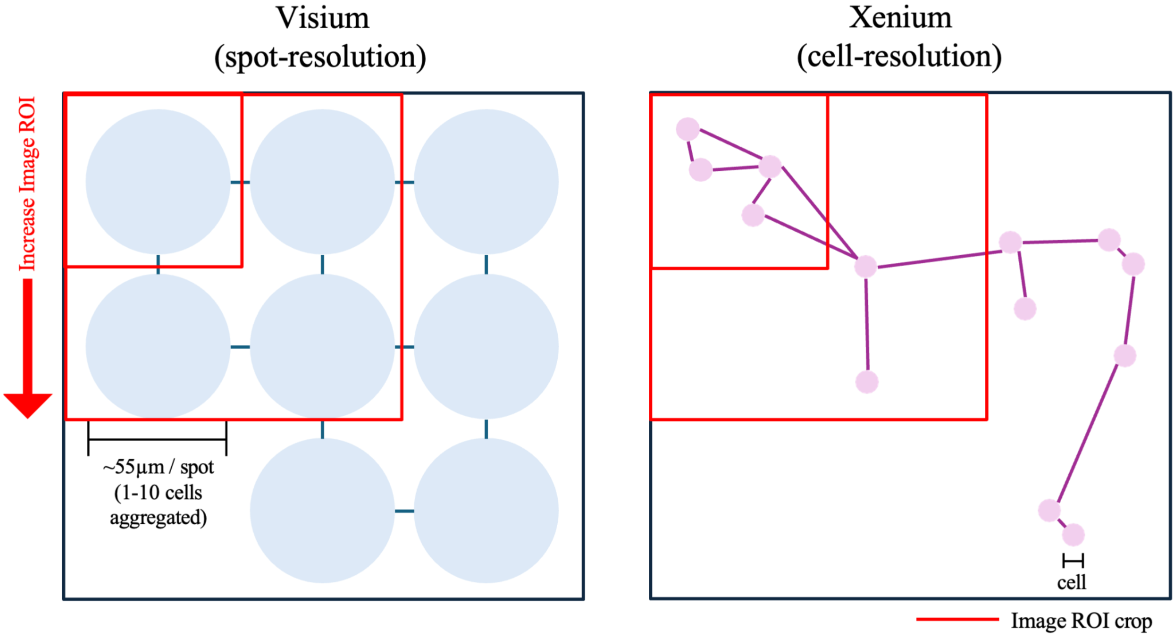



**Fig. S1. | The graph receptive field–ROI mismatch is prominent in cell-resolution spatial transcriptomics.** Multi-scale alignment requires correspondence across ROI granularities, but graph-structured ST complicates this because message passing expands receptive fields through graph connectivity rather than predefined image ROI scales, creating a cross-modal mismatch in spatial scope. In Visium, the fixed hexagonal grid allows GNN receptive field expansion to correspond naturally to image ROI expansion. In Xenium, the irregular spatial distribution of cells causes GNN receptive fields to cross ROI boundaries unpredictably (i.e., increasing the number of graph hops does not correspond to a predictable increase in image crop size), resulting in a systematic mismatch across scales. This is the motivation behind our graph structure learning strategy. ROI, region of interest; GNN, graph neural network.

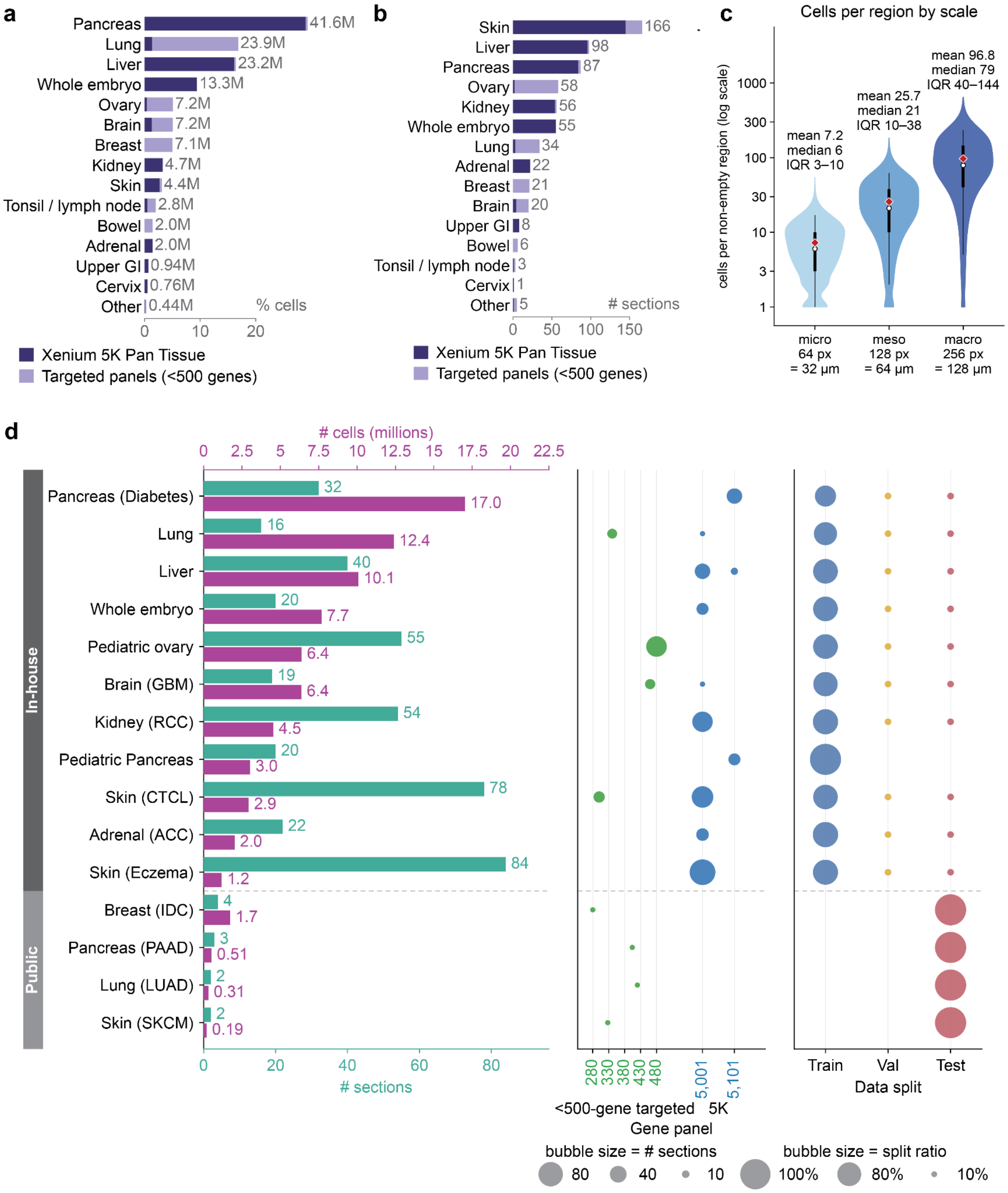


**Fig. S2. | a.** Cell composition of the SIGMMA corpus by tissue. Number of cells per tissue, shown as a percentage of all cells (141.7M cells from 640 Xenium sections: 585 in-house and 55 public HEST-1k sections). Labels give absolute cell counts. Bars are split by gene panel: Xenium 5K Pan Tissue (dark) and targeted panels with fewer than 500 genes (light). "Other" combines bone/marrow, prostate and heart. **b.** Section composition of the SIGMMA corpus by tissue. Number of Xenium sections per tissue in the same corpus, split by gene panel as in a. In total, 476 sections were profiled with the Xenium 5K Pan Tissue panel and 164 with targeted panels. **c.** Violin plot showing the distribution of cell densities across scales. The thick bar marks the interquartile range (IQR), the thin line spans the 5th–95th percentiles, the white dot marks the median and the red diamond marks the mean.Cell density at the three spatial scales encoded by SIGMMA. Distribution of cells per non-empty region at the micro (64 px, 32 µm), meso (128 px, 64 µm) and macro (256 px, 128 µm) scales at 0.5 µm per pixel, pooled across tissues. Each 256-px macro tile was divided into a $4 \times 4$ micro grid and a $2 \times 2$ meso grid. Regions with no cells were excluded (16.5% of micro and 5.9% of meso regions). In total, 10.26M micro, 2.89M meso and 767,387 macro regions were analysed. **d.** Train/test split of SIGMMA evaluation reflects real-world deployment. To approximate real-world deployment, proprietary datasets are split into training, validation, and test sets; SIGMMA is trained only on the training sets and evaluated on held-out proprietary data and public tissue sections

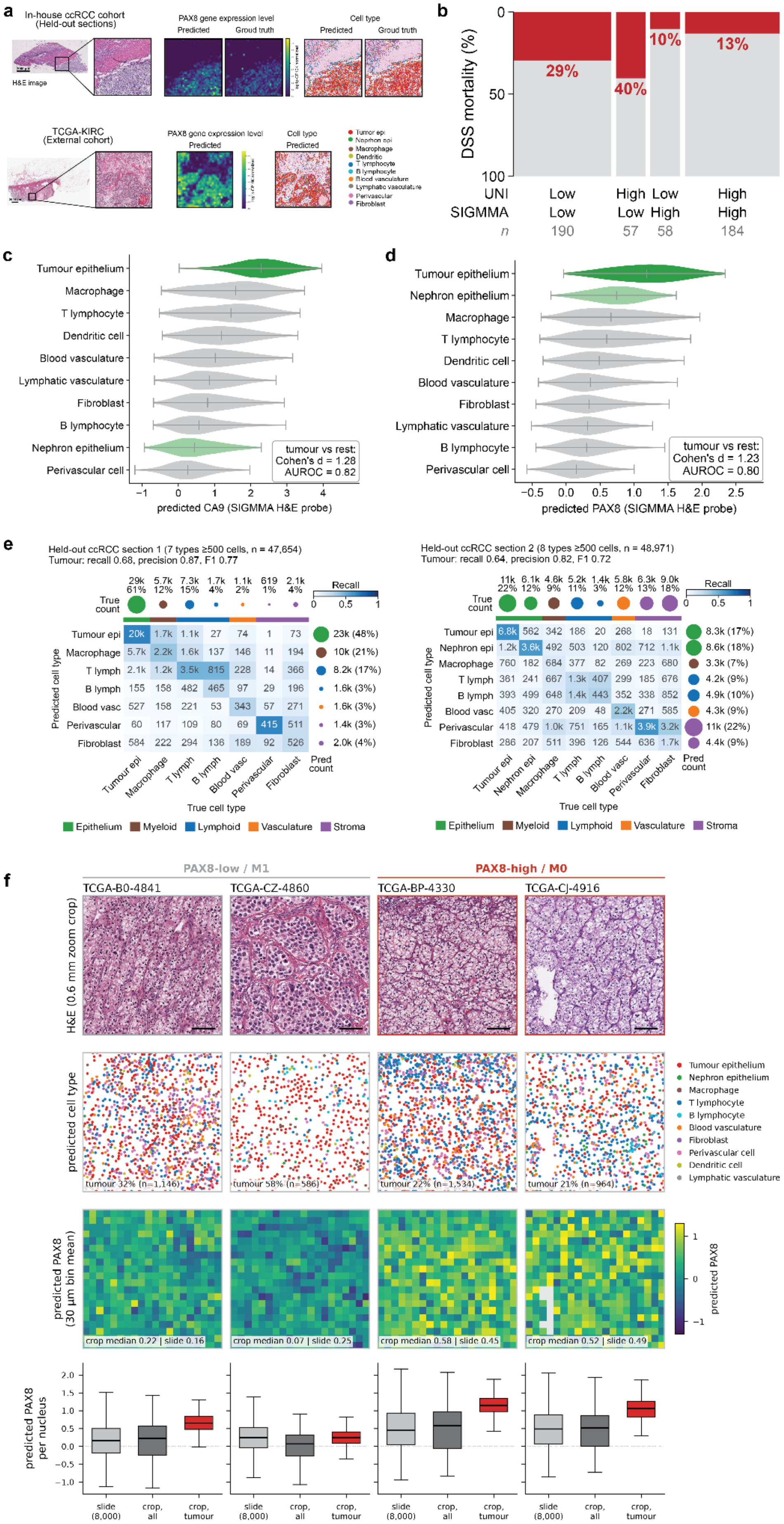

a
In-house ccRCC cohort (Held-out sections)
2000 μm
H&E image
PAX8 gene expression level
Predicted
Groud truth
Cell type
Predicted
Groud truth
TCGA-KIRC (External cohort)
PAX8 gene expression level
Predicted
Cell type
Predicted
Tumor epi
Neprhon epi
Macrophage
Dendritic
T lymphocyte
B lymphocyte
Blood vasculature
Lymphatic vasculature
Perivascular
Fibroblast
b
DSS mortality (%)
0
50
100
29%
40%
10%
13%
UNI Low High Low High
SIGMMA Low Low High High
n 190 57 58 184
c
Tumour epithelium
Macrophage
T lymphocyte
Dendritic cell
Blood vasculature
Lymphatic vasculature
Fibroblast
B lymphocyte
Nephron epithelium
Perivascular cell
tumour vs rest:
Cohen's d = 1.28
AUROC = 0.82
−1 0 1 2 3 4
predicted CA9 (SIGMMA H&E probe)
d
Tumour epithelium
Nephron epithelium
Macrophage
T lymphocyte
Dendritic cell
Blood vasculature
Fibroblast
Lymphatic vasculature
B lymphocyte
Perivascular cell
tumour vs rest:
Cohen's d = 1.23
AUROC = 0.80
−0.5 0.0 0.5 1.0 1.5 2.0 2.5
predicted PAX8 (SIGMMA H&E probe)
e
Held-out ccRCC section 1 (7 types ≥500 cells, n = 47,654)
Tumour: recall 0.68, precision 0.87, F1 0.77
29k 5.7k 7.3k 1.7k 1.1k 619 2.1k
61% 12% 15% 4% 2% 1% 4%
True count
Recall
0 0.5 1
Predicted cell type
Tumour epi 20k 1.7k 1.1k 27 74 1 73 23k (48%)
Macrophage 5.7k 2.2k 1.6k 137 146 11 194 10k (21%)
T lymph 2.1k 1.2k 3.5k 815 228 14 366 8.2k (17%)
B lymph 155 158 482 465 97 29 196 1.6k (3%)
Blood vasc 527 158 221 53 343 57 271 1.6k (3%)
Perivascular 60 117 109 80 69 415 511 1.4k (3%)
Fibroblast 584 222 294 136 189 92 526 2.0k (4%)
Tumour epi Macrophage T lymph B lymph Blood vasc Perivascular Fibroblast Pred count
True cell type
Epithelium Myeloid Lymphoid Vasculature Stroma
Held-out ccRCC section 2 (8 types ≥500 cells, n = 48,971)
Tumour: recall 0.64, precision 0.82, F1 0.72
11k 6.1k 4.6k 5.2k 1.4k 5.8k 6.3k 9.0k
22% 12% 9% 11% 3% 12% 13% 18%
True count
Recall
0 0.5 1
Predicted cell type
Tumour epi 6.8k 562 342 186 20 268 18 131 8.3k (17%)
Nephron epi 1.2k 3.6k 492 503 120 802 712 1.1k 8.6k (18%)
Macrophage 760 182 684 377 82 269 223 680 3.3k (7%)
T lymph 361 241 667 1.3k 407 299 185 676 4.2k (9%)
B lymph 393 499 648 1.4k 443 352 338 852 4.9k (10%)
Blood vasc 405 320 270 209 48 2.2k 271 585 4.3k (9%)
Perivascular 418 479 1.0k 751 165 1.1k 3.9k 3.2k 11k (22%)
Fibroblast 286 207 511 396 126 544 636 1.7k 4.4k (9%)
Tumour epi Nephron epi Macrophage T lymph B lymph Blood vasc Perivascular Fibroblast Pred count
True cell type
Epithelium Myeloid Lymphoid Vasculature Stroma
f
PAX8-low / M1
PAX8-high / M0
TCGA-B0-4841
TCGA-CZ-4860
TCGA-BP-4330
TCGA-CJ-4916
H&E (0.6 mm zoom crop)
predicted cell type
tumour 32% (n=1,146)
tumour 58% (n=586)
tumour 22% (n=1,534)
tumour 21% (n=964)
Tumour epithelium
Nephron epithelium
Macrophage
T lymphocyte
B lymphocyte
Blood vasculature
Fibroblast
Perivascular cell
Dendritic cell
Lymphatic vasculature
predicted PAX8 (30 μm bin mean)
crop median 0.22 | slide 0.16
crop median 0.07 | slide 0.25
crop median 0.58 | slide 0.45
crop median 0.52 | slide 0.49
predicted PAX8
1
0
−1
predicted PAX8 per nucleus
2.0
1.5
1.0
0.5
0.0
−0.5
−1.0
slide (8,000)
crop, all
crop, tumour
slide (8,000)
crop, all
crop, tumour
slide (8,000)
crop, all
crop, tumour
slide (8,000)
crop, all
crop, tumour

**Fig. S3. | Cell-resolved prediction of *PAX8* and *CA9* from H&E identifies ccRCC patients at differential risk.** **a.** Spatial prediction of *PAX8* expression and cell types from H&E. Top, held-out in-house ccRCC section, with SIGMMA predictions shown next to Xenium-measured ground truth. Bottom, external TCGA-KIRC whole-slide image (predictions only). **b.** Disease-specific survival (DSS) mortality in TCGA-KIRC patients grouped by the *PAX8* predictions of UNI2-h and SIGMMA. Each encoder was split at its own cohort median, and high denotes above-median predicted PAX8. Bar width is proportional to group size ($n = 489$ patients, 109 DSS deaths). Among the 115 patients classified differently by the two encoders, mortality was 40% (23/57) for UNI2-h high → SIGMMA low and 10% (6/58) for UNI2-h low → SIGMMA high (Fisher's exact $P = 2.3 \times 10^{-4}$). **c and d**. Predicted *CA9* (c) and *PAX8* (d) per cell, grouped by Xenium-defined cell type, in 733,137 cells from 17 held-out in-house sections (one section lacking *CA9* on its panel was excluded). Predictions are leave-one-section-out: each section was predicted by a probe trained on the remaining sections. Violins and whiskers span the 1st–99th percentiles; tick, median. Tumour epithelium versus all other cells: c, Cohen's $d = 1.28$, AUROC = 0.82; d, Cohen's $d = 1.16$, AUROC = 0.79. **e.** Cell-type confusion matrices for two held-out sections with contrasting tumour content, from the same predictions as c,d. Section 1: 61% tumour, 7 cell types with ≥500 cells, $n = 47,654$. Section 2: 22% tumour, 8 cell types, $n = 48,971$. Rows, predicted cell type; columns, true cell type; numbers, cell counts; shading, recall per true class; circle area, proportional to count. Tumour epithelium recall/precision/F1 was 0.68/0.87/0.77 (section 1) and 0.64/0.82/0.72 (section 2). **f.** Representative TCGA-KIRC cases from the *PAX8*-low/M1 (TCGA-B0-4841, TCGA-CZ-4860) and *PAX8*-high/M0 (TCGA-BP-4330, TCGA-CJ-4916) groups. Rows, from top: 0.6-mm H&E field, selected automatically as the most cellular tissue region independently of predicted *PAX8* (scale bar, 100 µm); predicted cell type per nucleus, with tumour fraction and nucleus count inset; predicted *PAX8* averaged in 30-µm bins, with field and slide medians inset; per-nucleus predicted *PAX8* for the whole slide (8,000 sampled cells), all nuclei in the field and tumour nuclei in the field (box, interquartile range; centre line, median; whiskers, 1.5 × IQR; outliers not shown). Epi, epithelium; lymph, lymphocyte; vasc, vasculature.

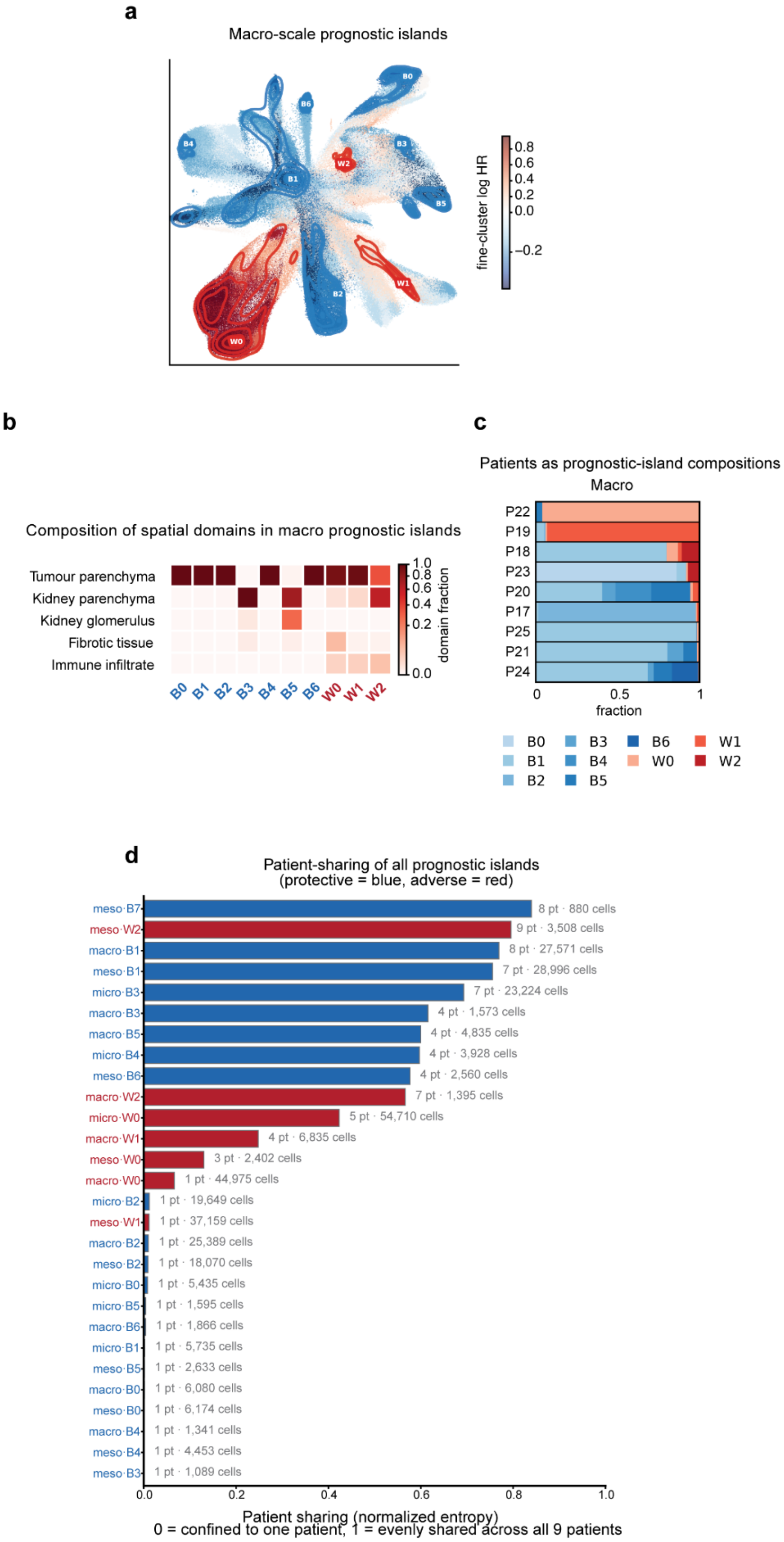


a
Macro-scale prognostic islands
B0
B6
B4
B3
W2
B1
B5
B2
W1
W0
fine-cluster log HR
0.8
0.6
0.4
0.2
0.0
−0.2
b
Composition of spatial domains in macro prognostic islands
Tumour parenchyma
Kidney parenchyma
Kidney glomerulus
Fibrotic tissue
Immune infiltrate
B0
B1
B2
B3
B4
B5
B6
W0
W1
W2
domain fraction
1.0
0.8
0.6
0.4
0.2
0.0
c
Patients as prognostic-island compositions
Macro
P22
P19
P18
P23
P20
P17
P25
P21
P24
0
0.5
1
fraction
B0
B1
B2
B3
B4
B5
B6
W0
W1
W2
d
Patient-sharing of all prognostic islands
(protective = blue, adverse = red)
meso·B7 8 pt · 880 cells
meso·W2 9 pt · 3,508 cells
macro·B1 8 pt · 27,571 cells
meso·B1 7 pt · 28,996 cells
micro·B3 7 pt · 23,224 cells
macro·B3 4 pt · 1,573 cells
macro·B5 4 pt · 4,835 cells
micro·B4 4 pt · 3,928 cells
meso·B6 4 pt · 2,560 cells
macro·W2 7 pt · 1,395 cells
micro·W0 5 pt · 54,710 cells
macro·W1 4 pt · 6,835 cells
meso·W0 3 pt · 2,402 cells
macro·W0 1 pt · 44,975 cells
micro·B2 1 pt · 19,649 cells
meso·W1 1 pt · 37,159 cells
macro·B2 1 pt · 25,389 cells
meso·B2 1 pt · 18,070 cells
micro·B0 1 pt · 5,435 cells
micro·B5 1 pt · 1,595 cells
macro·B6 1 pt · 1,866 cells
micro·B1 1 pt · 5,735 cells
meso·B5 1 pt · 2,633 cells
macro·B0 1 pt · 6,080 cells
meso·B0 1 pt · 6,174 cells
macro·B4 1 pt · 1,341 cells
meso·B4 1 pt · 4,453 cells
meso·B3 1 pt · 1,089 cells
0.0
0.2
0.4
0.6
0.8
1.0
Patient sharing (normalized entropy)
0 = confined to one patient, 1 = evenly shared across all 9 patients

**Fig. S4. | Macro-scale prognostic islands, their domain composition, and patient-sharing of islands across scales. a.** Macro-scale embedding of the treatment-naïve ccRCC cohort coloured by fine-cluster log hazard ratio (red, worse; blue, better), with better (B) and worse (W) prognostic-island centroids labelled. Islands were detected on a representative 300,000-cell sketch. **b.** Heatmap of annotated spatial-domain composition across macro-scale prognostic islands (columns, better B in blue, worse W in red). Colour indicates the fraction of each island’s cells assigned to a given spatial domain (rows), with columns summing to one. **c.** Stacked bar plot of per-patient macro-island composition. Each bar represents one patient, partitioned into the fraction of that patient’s island-assigned cells belonging to each prognostic island (blue, better; red, worse); patients are ordered by their cumulative worse-island fraction. Bars depict relative island makeup among island-assigned cells. **d.** Bar plot of patient-sharing for every prognostic island across all three scales (micro, meso and macro). Sharing is quantified as the normalised Shannon entropy of each island’s cell distribution across the nine patients (0 = confined to a single patient; 1 = evenly distributed across all patients); bars are coloured by prognostic direction (blue, protective; red, adverse) and annotated with the number of contributing patients and the island’s total cell count. Islands span a continuum from cross-patient (high entropy) to patient-private (entropy $\approx 0$), indicating that some prognostic territory recurs across donors whereas other islands reflect individual tumours.

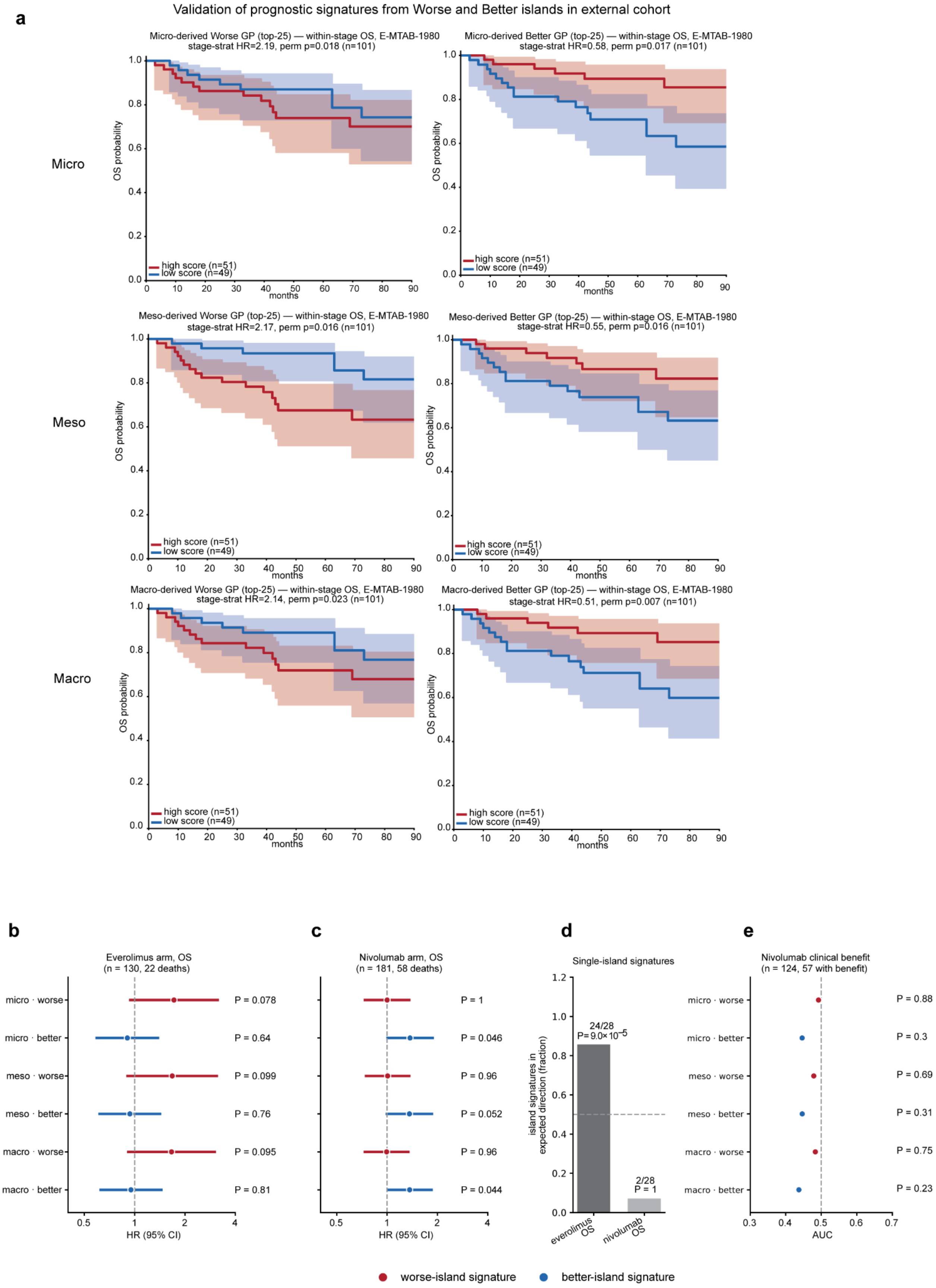

a
Validation of prognostic signatures from Worse and Better islands in external cohort
Micro
Micro-derived Worse GP (top-25) — within-stage OS, E-MTAB-1980
stage-strat HR=2.19, perm p=0.018 (n=101)
OS probability
1.0 0.8 0.6 0.4 0.2 0.0
high score (n=51)
low score (n=49)
0 10 20 30 40 50 60 70 80 90
months
Micro-derived Better GP (top-25) — within-stage OS, E-MTAB-1980
stage-strat HR=0.58, perm p=0.017 (n=101)
OS probability
1.0 0.8 0.6 0.4 0.2 0.0
high score (n=51)
low score (n=49)
0 10 20 30 40 50 60 70 80 90
months
Meso
Meso-derived Worse GP (top-25) — within-stage OS, E-MTAB-1980
stage-strat HR=2.17, perm p=0.016 (n=101)
OS probability
1.0 0.8 0.6 0.4 0.2 0.0
high score (n=51)
low score (n=49)
0 10 20 30 40 50 60 70 80 90
months
Meso-derived Better GP (top-25) — within-stage OS, E-MTAB-1980
stage-strat HR=0.55, perm p=0.016 (n=101)
OS probability
1.0 0.8 0.6 0.4 0.2 0.0
high score (n=51)
low score (n=49)
0 10 20 30 40 50 60 70 80 90
months
Macro
Macro-derived Worse GP (top-25) — within-stage OS, E-MTAB-1980
stage-strat HR=2.14, perm p=0.023 (n=101)
OS probability
1.0 0.8 0.6 0.4 0.2 0.0
high score (n=51)
low score (n=49)
0 10 20 30 40 50 60 70 80 90
months
Macro-derived Better GP (top-25) — within-stage OS, E-MTAB-1980
stage-strat HR=0.51, perm p=0.007 (n=101)
OS probability
1.0 0.8 0.6 0.4 0.2 0.0
high score (n=51)
low score (n=49)
0 10 20 30 40 50 60 70 80 90
months
b
Everolimus arm, OS
(n = 130, 22 deaths)
micro · worse P = 0.078
micro · better P = 0.64
meso · worse P = 0.099
meso · better P = 0.76
macro · worse P = 0.095
macro · better P = 0.81
0.5 1 2 4
HR (95% CI)
c
Nivolumab arm, OS
(n = 181, 58 deaths)
P = 1
P = 0.046
P = 0.96
P = 0.052
P = 0.96
P = 0.044
0.5 1 2 4
HR (95% CI)
d
Single-island signatures
island signatures in expected direction (fraction)
1.2 1.0 0.8 0.6 0.4 0.2 0.0
24/28
$P = 9.0 \times 10^{-5}$
2/28
P = 1
everolimus OS
nivolumab OS
e
Nivolumab clinical benefit
(n = 124, 57 with benefit)
micro · worse P = 0.88
micro · better P = 0.3
meso · worse P = 0.69
meso · better P = 0.31
macro · worse P = 0.75
macro · better P = 0.23
0.3 0.4 0.5 0.6 0.7
AUC
worse-island signature
better-island signature

**Fig. S5. | Validation of the prognostic signatures from worse and better islands validate in an independent ccRCC cohort. a.** Kaplan–Meier overall survival in the E-MTAB-1980 cohort ($n = 101$, treatment-naive) for gene-programme (GP) signatures derived from worse (left) and better (right) prognostic islands at each scale (rows: micro, meso, macro; top 25 genes per signature). Patients were split at the median score within each pT stage into high-score (red) and low-score (blue) groups; shaded bands, 95% confidence intervals. Hazard ratios are from Cox models of the continuous signature score stratified by pT stage. P values are one-sided permutation tests (2,000 permutations). In all six tests, worse-island signatures are associated with shorter survival and better-island signatures with longer survival. **b, c.** Hazard ratios (95% CI) for overall survival of the combined worse-island (red) and better-island (blue) signatures at each scale, in the everolimus (b; $n = 130$, 22 deaths) and nivolumab (c; $n = 181$, 58 deaths) arms of the CheckMate 009, 010 and 025 trials (Braun et al.[1]). Signatures were scored from pre-treatment tumour RNA-seq. **d.** Fraction of the 28 single-island signatures whose association with overall survival has the direction defined in the discovery data, in each arm. P values are from a one-sided sign test against 0.5 (dashed line). **e.** Association of the combined signatures with clinical benefit under nivolumab ($n = 124$, 57 with benefit), shown as the area under the ROC curve (AUC); dashed line, AUC = 0.5. P values in b, c and e are nominal.

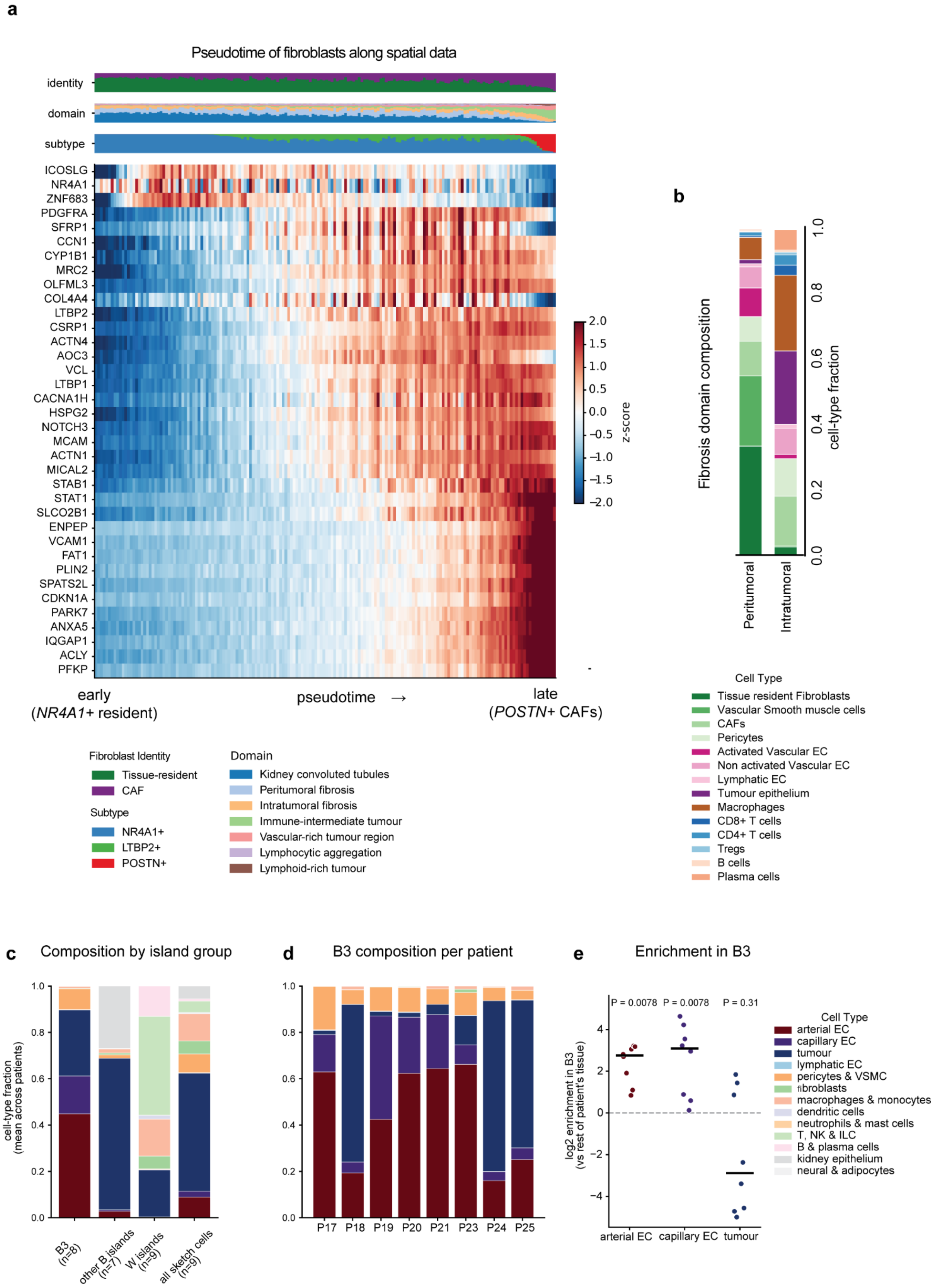

a
Pseudotime of fibroblasts along spatial data
identity
domain
subtype
ICOSLG
NR4A1
ZNF683
PDGFRA
SFRP1
CCN1
CYP1B1
MRC2
OLFML3
COL4A4
LTBP2
CSRP1
ACTN4
AOC3
VCL
LTBP1
CACNA1H
HSPG2
NOTCH3
MCAM
ACTN1
MICAL2
STAB1
STAT1
SLCO2B1
ENPEP
VCAM1
FAT1
PLIN2
SPATS2L
CDKN1A
PARK7
ANXA5
IQGAP1
ACLY
PFKP
early
(*NR4A1*+ resident)
pseudotime →
late
(*POSTN*+ CAFs)
2.0
1.5
1.0
0.5
0.0
−0.5
−1.0
−1.5
−2.0
z-score
Fibroblast Identity
Tissue-resident
CAF
Subtype
NR4A1+
LTBP2+
POSTN+
Domain
Kidney convoluted tubules
Peritumoral fibrosis
Intratumoral fibrosis
Immune-intermediate tumour
Vascular-rich tumour region
Lymphocytic aggregation
Lymphoid-rich tumour
b
Fibrosis domain composition
cell-type fraction
0.0
0.2
0.4
0.6
0.8
1.0
Peritumoral
Intratumoral
Cell Type
Tissue resident Fibroblasts
Vascular Smooth muscle cells
CAFs
Pericytes
Activated Vascular EC
Non activated Vascular EC
Lymphatic EC
Tumour epithelium
Macrophages
CD8+ T cells
CD4+ T cells
Tregs
B cells
Plasma cells
c
Composition by island group
cell-type fraction
(mean across patients)
1.0
0.8
0.6
0.4
0.2
0.0
B3
(n=8)
other B islands
(n=7)
W islands
(n=9)
all sketch cells
(n=9)
d
B3 composition per patient
1.0
0.8
0.6
0.4
0.2
0.0
P17
P18
P19
P20
P21
P23
P24
P25
e
Enrichment in B3
log2 enrichment in B3
(vs rest of patient's tissue)
4
2
0
−2
−4
P = 0.0078
P = 0.0078
P = 0.31
arterial EC
capillary EC
tumour
Cell Type
arterial EC
capillary EC
tumour
lymphatic EC
pericytes & VSMC
fibroblasts
macrophages & monocytes
dendritic cells
neutrophils & mast cells
T, NK & ILC
B & plasma cells
kidney epithelium
neural & adipocytes

**Fig. S6. | Fibroblast states across fibrotic domains and cellular composition of the micro-scale island B3.** **a.** Gene-expression heatmap of fibroblasts ordered along pseudotime and aggregated into bins (columns, early to late), spanning the transition from $NR4A1^+$ tissue-resident fibroblasts to $POSTN^+$ cancer-associated fibroblasts (CAFs). Each column is a pseudotime bin; rows show the mean scaled expression (z-score) per bin for genes varying along the trajectory. Three annotation tracks above the heatmap show, for each bin, the composition of: fibroblast identity (tissue-resident vs CAF), spatial domain, and fibroblast subtype ($NR4A1^+$, $LTBP2^+$, $POSTN^+$). Pseudotime progression is accompanied by a shift from $NR4A1^+$ resident to $POSTN^+$ CAF subtype, from tissue-resident to CAF identity, and from peritumoral to intratumoral fibrosis domains. **b.** Cell-type composition of peritumoral and intratumoral fibrosis domains, shown as the fraction of each domain's cells assigned to each cell type. **c.** Patient-averaged cell-type composition of micro-scale island B3, of the other better-prognosis (B) islands, of worse-prognosis (W) islands and of all sketch cells. n is the number of patients with at least 50 cells in each group. Cell types are grouped by lineage. Arterial EC denotes endothelial cells annotated as non-activated vascular EC, which preferentially express arterial markers (*EFNB2*, *HEY1*, *GJA5*, *DLL4*); capillary EC denotes cells annotated as activated vascular EC. **d.** Cell-type composition of B3 in each patient with at least 50 B3 cells. **e.** Enrichment of arterial EC, capillary EC and tumour cells in B3, relative to the rest of the same patient's tissue ($\log_2$ ratio of fractions). Each dot represents one patient, and horizontal bars mark the median. P values are from paired Wilcoxon signed-rank tests across patients, comparing each cell type's fraction in B3 with its fraction in the rest of the tissue.

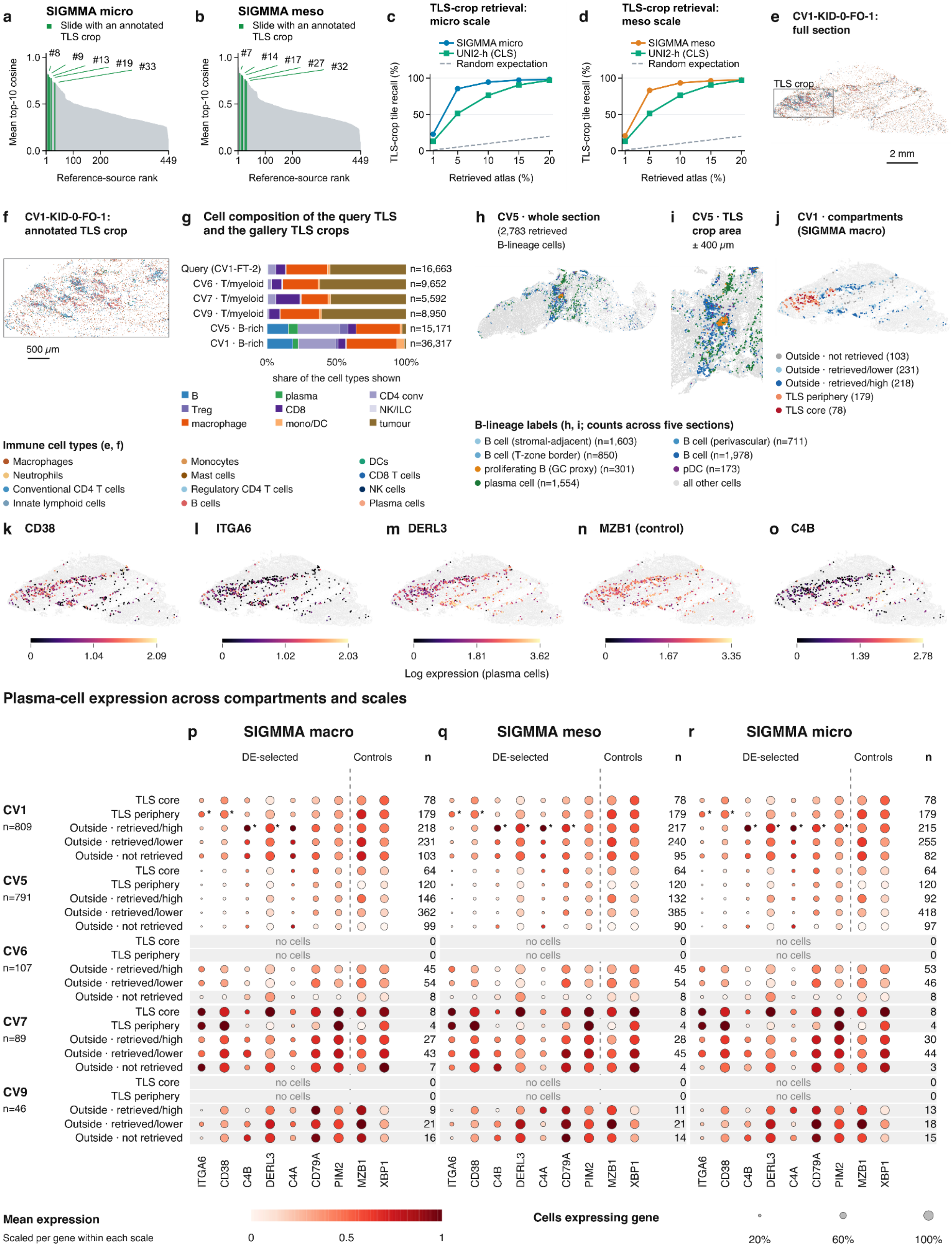


**Fig. S7 | Multiscale retrieval of TLS-associated regions and spatial characterisation of associated immune-cell populations.** The analysis searched 449 reference sections from the 450-section, 14 cohort paired H&E and spatial transcriptomics corpus, excluding the query section. **a-b** Reference acquisitions ranked by mean top-10 tile cosine similarity using SIGMMA micro **(a)**

and meso **(b)** representations. Green lines identify acquisitions containing annotated TLS-associated crops; numbers indicate their ranks. **c-d** Recall of annotated TLS-crop tiles using SIGMMA micro **(c)** and meso **(d)** compared with UNI2-h (CLS), plotted against the percentage of the atlas retrieved. Dashed lines indicate random expectation. **e-f** Spatial immune-cell maps of an illustrative reference section **(e)** and the highlighted TLS-associated crop **(f)**, coloured by cell type. **g** Cell-type composition of the query crop and five reference TLS-associated crops, expressed as proportions of the displayed cell types. **h-i** Whole-section **(h)** and enlarged **(i)** maps of B-cell subsets, proliferating B cells (germinal-centre proxy), plasmacytoid dendritic cells and plasma cells mapped to SIGMMA macro tiles retrieved at a global 5% budget; other cells are shown in grey. Legend counts are pooled across the five reference sections. **j** Spatial compartments used for plasma-cell analysis with SIGMMA macro retrieval: TLS core, TLS periphery, and outside-aggregate cells (>250 μm from the nearest retained lymphoid-aggregate cell) grouped as high-similarity retrieved, lower-similarity retrieved or not retrieved. **k–o** Spatial expression of *CD38* **(k)**, *ITGA6* **(l)**, *DERL3* **(m)**, *MZB1* (plasma-cell identity control; **n**) and *C4B* **(o)** in plasma cells. Colour indicates log-transformed expression using the scale shown for each gene; other cells are shown in grey. **p–r** Plasma-cell expression across five reference sections using SIGMMA macro **(p)**, meso **(q)** and micro **(r)**. The shared gene panel is the uncapped union of qualifying DE genes plus *MZB1* and *XBP1* controls. Asterisks indicate one-versus-rest DE calls passing the original criteria: Wilcoxon test, BH-adjusted $P < 0.05$, log2 fold change $> 0.25$, $\geq 10\%$ expressing cells and exclusion of neighbour-tracking genes. Dot size indicates the fraction expressing; colour indicates mean normalized log-expression including zeros, scaled per gene within each scale. Grey rows indicate untestable comparisons: $\geq 20$ cells per compartment and $\geq 2$ eligible compartments were required. n indicates plasma-cell counts.

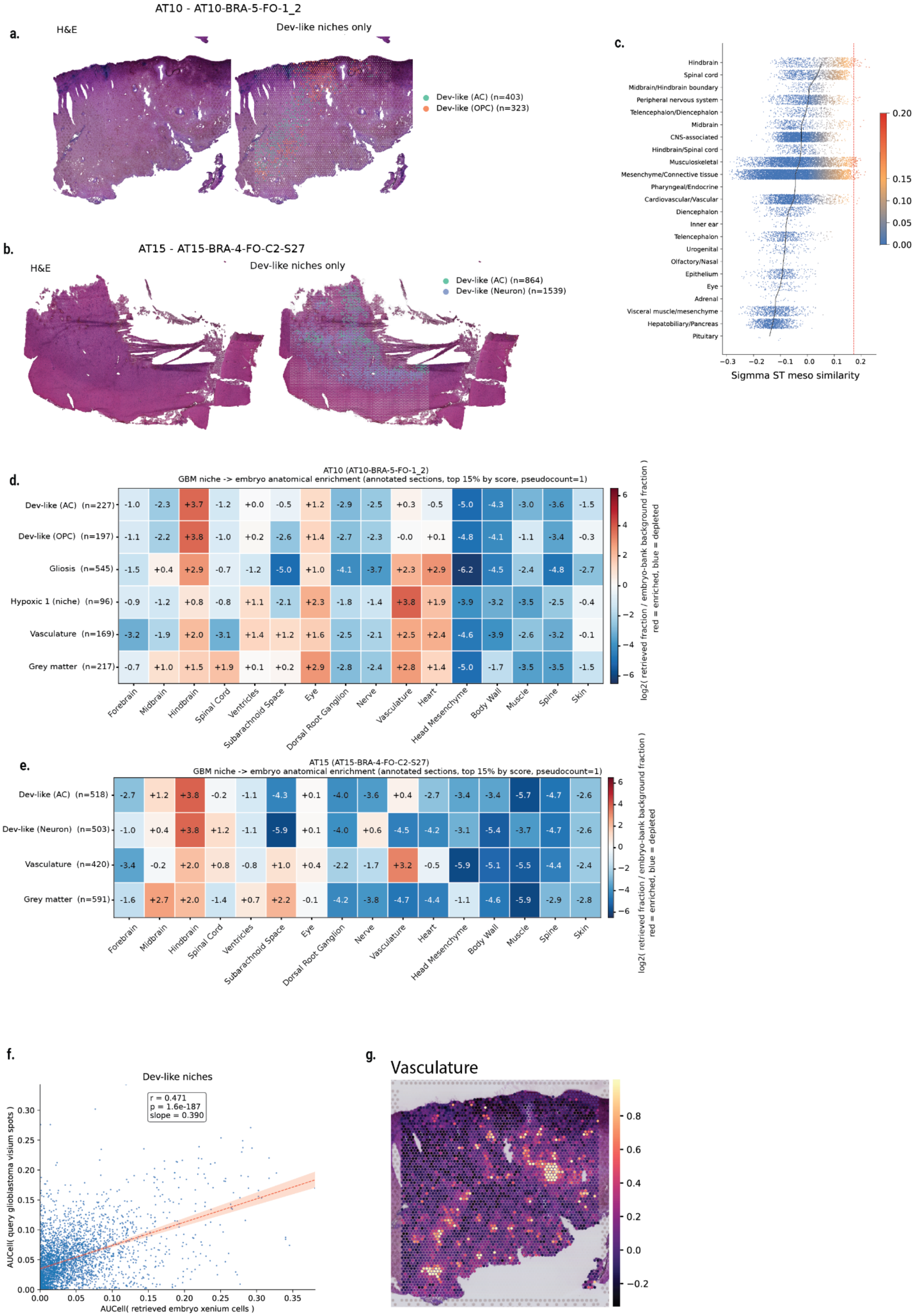

a.
AT10 - AT10-BRA-5-FO-1_2
H&E
Dev-like niches only
Dev-like (AC) (n=403)
Dev-like (OPC) (n=323)

b.
AT15 - AT15-BRA-4-FO-C2-S27
H&E
Dev-like niches only
Dev-like (AC) (n=864)
Dev-like (Neuron) (n=1539)

c.
Hindbrain
Spinal cord
Midbrain/Hindbrain boundary
Peripheral nervous system
Telencephalon/Diencephalon
Midbrain
CNS-associated
Hindbrain/Spinal cord
Musculoskeletal
Mesenchyme/Connective tissue
Pharyngeal/Endocrine
Cardiovascular/Vascular
Diencephalon
Inner ear
Telencephalon
Urogenital
Olfactory/Nasal
Epithelium
Eye
Adrenal
Visceral muscle/mesenchyme
Hepatobiliary/Pancreas
Pituitary
−0.3 −0.2 −0.1 0.0 0.1 0.2
Sigmma ST meso similarity
0.20 0.15 0.10 0.05 0.00

d.
AT10 (AT10-BRA-5-FO-1_2)
GBM niche -> embryo anatomical enrichment (annotated sections, top 15% by score, pseudocount=1)

| | Forebrain | Midbrain | Hindbrain | Spinal Cord | Ventricles | Subarachnoid Space | Eye | Dorsal Root Ganglion | Nerve | Vasculature | Heart | Head Mesenchyme | Body Wall | Muscle | Spine | Skin |
|---|---|---|---|---|---|---|---|---|---|---|---|---|---|---|---|---|
| Dev-like (AC) (n=227) | -1.0 | -2.3 | +3.7 | -1.2 | +0.0 | -0.5 | +1.2 | -2.9 | -2.5 | +0.3 | -0.5 | -5.0 | -4.3 | -3.0 | -3.6 | -1.5 |
| Dev-like (OPC) (n=197) | -1.1 | -2.2 | +3.8 | -1.0 | +0.2 | -2.6 | +1.4 | -2.7 | -2.3 | -0.0 | +0.1 | -4.8 | -4.1 | -1.1 | -3.4 | -0.3 |
| Gliosis (n=545) | -1.5 | +0.4 | +2.9 | -0.7 | -1.2 | -5.0 | +1.0 | -4.1 | -3.7 | +2.3 | +2.9 | -6.2 | -4.5 | -2.4 | -4.8 | -2.7 |
| Hypoxic 1 (niche) (n=96) | -0.9 | -1.2 | +0.8 | -0.8 | +1.1 | -2.1 | +2.3 | -1.8 | -1.4 | +3.8 | +1.9 | -3.9 | -3.2 | -3.5 | -2.5 | -0.4 |
| Vasculature (n=169) | -3.2 | -1.9 | +2.0 | -3.1 | +1.4 | +1.2 | +1.6 | -2.5 | -2.1 | +2.5 | +2.4 | -4.6 | -3.9 | -2.6 | -3.2 | -0.1 |
| Grey matter (n=217) | -0.7 | +1.0 | +1.5 | +1.9 | +0.1 | +0.2 | +2.9 | -2.8 | -2.4 | +2.8 | +1.4 | -5.0 | -1.7 | -3.5 | -3.5 | -1.5 |

6 4 2 0 −2 −4 −6
log2( retrieved fraction / embryo-bank background fraction )
red = enriched, blue = depleted

e.
AT15 (AT15-BRA-4-FO-C2-S27)
GBM niche -> embryo anatomical enrichment (annotated sections, top 15% by score, pseudocount=1)

| | Forebrain | Midbrain | Hindbrain | Spinal Cord | Ventricles | Subarachnoid Space | Eye | Dorsal Root Ganglion | Nerve | Vasculature | Heart | Head Mesenchyme | Body Wall | Muscle | Spine | Skin |
|---|---|---|---|---|---|---|---|---|---|---|---|---|---|---|---|---|
| Dev-like (AC) (n=518) | -2.7 | +1.2 | +3.8 | -0.2 | -1.1 | -4.3 | +0.1 | -4.0 | -3.6 | +0.4 | -2.7 | -3.4 | -3.4 | -5.7 | -4.7 | -2.6 |
| Dev-like (Neuron) (n=503) | -1.0 | +0.4 | +3.8 | +1.2 | -1.1 | -5.9 | +0.1 | -4.0 | +0.6 | -4.5 | -4.2 | -3.1 | -5.4 | -3.7 | -4.7 | -2.6 |
| Vasculature (n=420) | -3.4 | -0.2 | +2.0 | +0.8 | -0.8 | +1.0 | +0.4 | -2.2 | -1.7 | +3.2 | -0.5 | -5.9 | -5.1 | -5.5 | -4.4 | -2.4 |
| Grey matter (n=591) | -1.6 | +2.7 | +2.0 | -1.4 | +0.7 | +2.2 | -0.1 | -4.2 | -3.8 | -4.7 | -4.4 | -1.1 | -4.6 | -5.9 | -2.9 | -2.8 |

6 4 2 0 −2 −4 −6
log2( retrieved fraction / embryo-bank background fraction )
red = enriched, blue = depleted

f.
Dev-like niches
r = 0.471
p = 1.6e-187
slope = 0.390
AUCell( query glioblastoma visium spots )
0.30 0.25 0.20 0.15 0.10 0.05 0.00
0.00 0.05 0.10 0.15 0.20 0.25 0.30 0.35
AUCell( retrieved embryo xenium cells )

g.
Vasculature
0.8 0.6 0.4 0.2 0.0 −0.2

**Fig. S8 | a-b**. H&E of the Visium query sections (left) and the same sections with the spots assigned to the developmental-like niches overlaid (right). **(a)** AT10 (AT10-BRA-5-FO-1_2), Dev-like (AC) and Dev-like (OPC). **(b)** AT15 (AT15-BRA-4-FO-C2-S27); n, number of spots per niche. **c.** Distribution of meso-scale SIGMMA cosine similarity scores between developmental-like (Dev-like) GBM queries and reference tiles from the human embryo. Each point represents an embryonic reference tile, coloured by its mean similarity to the GBM queries. Tiles were assigned to embryonic niches based on the most abundant annotated cell niche within each tile. Embryonic niches are ordered by decreasing mean similarity, indicated by the black line connecting group means. The red dashed line indicates the similarity threshold used to select the highest-scoring reference tiles for the analysis presented in the main figure. **d-e**. Enrichment of embryo anatomical categories among the tiles retrieved by each GBM niche in AT10 **(d)** and AT15 **(e)**. Values are log2(fraction of a niche's retained retrievals in a category / fraction of annotated embryo-bank tiles in that category), with a pseudocount of 1. Retained retrievals are the top 15% by cosine similarity of each niche's retrievals that fall on annotated sections, excluding extra-embryonic categories (amnion, umbilical cord). Red, enriched; blue, depleted. n, number of retained retrievals per niche. **f.** Scatterplot comparing Reactome pathway activities between the developmental-like (Dev-like) GBM Visium niche and its corresponding SIGMMA-retrieved embryonic Xenium cells. Each point represents one Reactome pathway, with its mean AUCell score across retrieved embryonic cells (x-axis) plotted against its mean AUCell score across Visium spots assigned to the Dev-like niche (y-axis). Pathway activities were calculated independently for each dataset. The red dashed line indicates the linear regression fit. Pearson correlation coefficient (r), nominal p-value and regression slope are shown. **g**. The Vasculature retrieval-derived gene signature scored on the AT10 Visium section. The signature consists of genes preferentially expressed in the embryo regions retrieved by the GBM Vasculature niche.

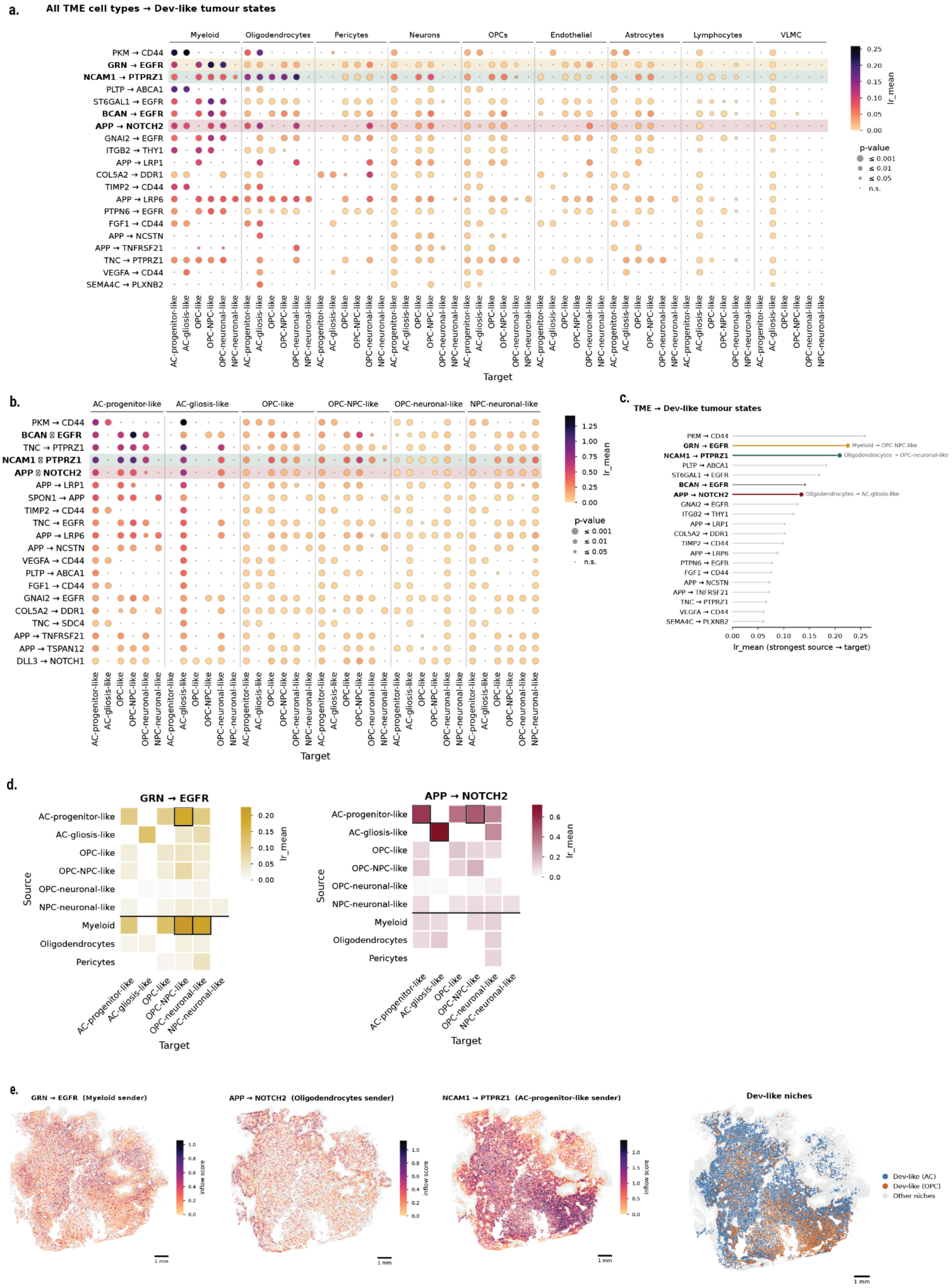

a.
All TME cell types → Dev-like tumour states
Myeloid
Oligodendrocytes
Pericytes
Neurons
OPCs
Endothelial
Astrocytes
Lymphocytes
VLMC
PKM → CD44
GRN → EGFR
NCAM1 → PTPRZ1
PLTP → ABCA1
ST6GAL1 → EGFR
BCAN → EGFR
APP → NOTCH2
GNAI2 → EGFR
ITGB2 → THY1
APP → LRP1
COL5A2 → DDR1
TIMP2 → CD44
APP → LRP6
PTPN6 → EGFR
FGF1 → CD44
APP → NCSTN
APP → TNFRSF21
TNC → PTPRZ1
VEGFA → CD44
SEMA4C → PLXNB2
AC-progenitor-like
AC-gliosis-like
OPC-like
OPC-NPC-like
OPC-neuronal-like
NPC-neuronal-like
Target
lr_mean
0.25
0.20
0.15
0.10
0.05
0.00
p-value
≤ 0.001
≤ 0.01
≤ 0.05
n.s.
b.
AC-progenitor-like
AC-gliosis-like
OPC-like
OPC-NPC-like
OPC-neuronal-like
NPC-neuronal-like
PKM → CD44
BCAN ▯ EGFR
TNC → PTPRZ1
NCAM1 ▯ PTPRZ1
APP ▯ NOTCH2
APP → LRP1
SPON1 → APP
TIMP2 → CD44
TNC → EGFR
APP → LRP6
APP → NCSTN
VEGFA → CD44
PLTP → ABCA1
FGF1 → CD44
GNAI2 → EGFR
COL5A2 → DDR1
TNC → SDC4
APP → TNFRSF21
APP → TSPAN12
DLL3 → NOTCH1
AC-progenitor-like
AC-gliosis-like
OPC-like
OPC-NPC-like
OPC-neuronal-like
NPC-neuronal-like
Target
lr_mean
1.25
1.00
0.75
0.50
0.25
0.00
p-value
≤ 0.001
≤ 0.01
≤ 0.05
n.s.
c.
TME → Dev-like tumour states
PKM → CD44
GRN → EGFR
Myeloid → OPC-NPC-like
NCAM1 → PTPRZ1
Oligodendrocytes → OPC-neuronal-like
PLTP → ABCA1
ST6GAL1 → EGFR
BCAN → EGFR
APP → NOTCH2
Oligodendrocytes → AC-gliosis-like
GNAI2 → EGFR
ITGB2 → THY1
APP → LRP1
COL5A2 → DDR1
TIMP2 → CD44
APP → LRP6
PTPN6 → EGFR
FGF1 → CD44
APP → NCSTN
APP → TNFRSF21
TNC → PTPRZ1
VEGFA → CD44
SEMA4C → PLXNB2
0.00 0.05 0.10 0.15 0.20 0.25
lr_mean (strongest source → target)
d.
GRN → EGFR
Source
AC-progenitor-like
AC-gliosis-like
OPC-like
OPC-NPC-like
OPC-neuronal-like
NPC-neuronal-like
Myeloid
Oligodendrocytes
Pericytes
AC-progenitor-like
AC-gliosis-like
OPC-like
OPC-NPC-like
OPC-neuronal-like
NPC-neuronal-like
Target
lr_mean
0.20
0.15
0.10
0.05
0.00
APP → NOTCH2
Source
AC-progenitor-like
AC-gliosis-like
OPC-like
OPC-NPC-like
OPC-neuronal-like
NPC-neuronal-like
Myeloid
Oligodendrocytes
Pericytes
AC-progenitor-like
AC-gliosis-like
OPC-like
OPC-NPC-like
OPC-neuronal-like
NPC-neuronal-like
Target
lr_mean
0.6
0.4
0.2
0.0
e.
GRN → EGFR (Myeloid sender)
inflow score
1.0
0.8
0.6
0.4
0.2
0.0
1 mm
APP → NOTCH2 (Oligodendrocytes sender)
inflow score
1.0
0.8
0.6
0.4
0.2
0.0
1 mm
NCAM1 → PTPRZ1 (AC-progenitor-like sender)
inflow score
2.0
1.5
1.0
0.5
0.0
1 mm
Dev-like niches
Dev-like (AC)
Dev-like (OPC)
Other niches
1 mm

**Fig. S9 | Ligand–receptor communication received by developmental-like tumour states in GBM (AT10 Xenium). a.** Interactions sent by each of the nine tumour microenvironment (TME) cell types (Myeloid, Oligodendrocytes, Pericytes, Neurons, OPCs, Endothelial, Astrocytes, Lymphocytes, VLMC) to the Dev-like tumour states. Rows are the 20 LR pairs with the strongest significant edge ($P < 0.05$) across all senders, and columns are target states grouped by sender. Dot colour shows lr_mean and dot size shows *P* value. Highlighted rows mark GRN → EGFR (gold), NCAM1 → PTPRZ1 (green) and APP → NOTCH2 (burgundy); BCAN → EGFR is shown in bold. **b**. As in (a), for interactions among the Dev-like tumour states (sources and targets are both Dev-like states). **c**. Strongest sender → target edge (lr_mean, $P < 0.05$) of each of the top 20 LR pairs sent by myeloid cells, oligodendrocytes or pericytes to the Dev-like tumour states. The strongest edge is labelled for the highlighted pairs. **d**. lr_mean of GRN → EGFR (left) and APP → NOTCH2 (right) for every source → target combination. Rows above the black line are Dev-like tumour senders, and rows below it are TME senders. White cells are not significant ($P \geq 0.05$) or were removed by the spatial-variability filter. Black boxes mark the three strongest edges in each heatmap. **e.** Inflow scores of each pair in single cells across the AT10 section, from the pair's strongest sender: GRN → EGFR (myeloid sender), APP → NOTCH2 (oligodendrocyte sender) and NCAM1 → PTPRZ1 (AC-progenitor-like sender). Cells with a score of zero are shown in grey, and the colour scale is capped at the 99th percentile. Right, Visium-derived Dev-like (AC) and Dev-like (OPC) niches transferred to the same Xenium cells. Scale bars, 1 mm.

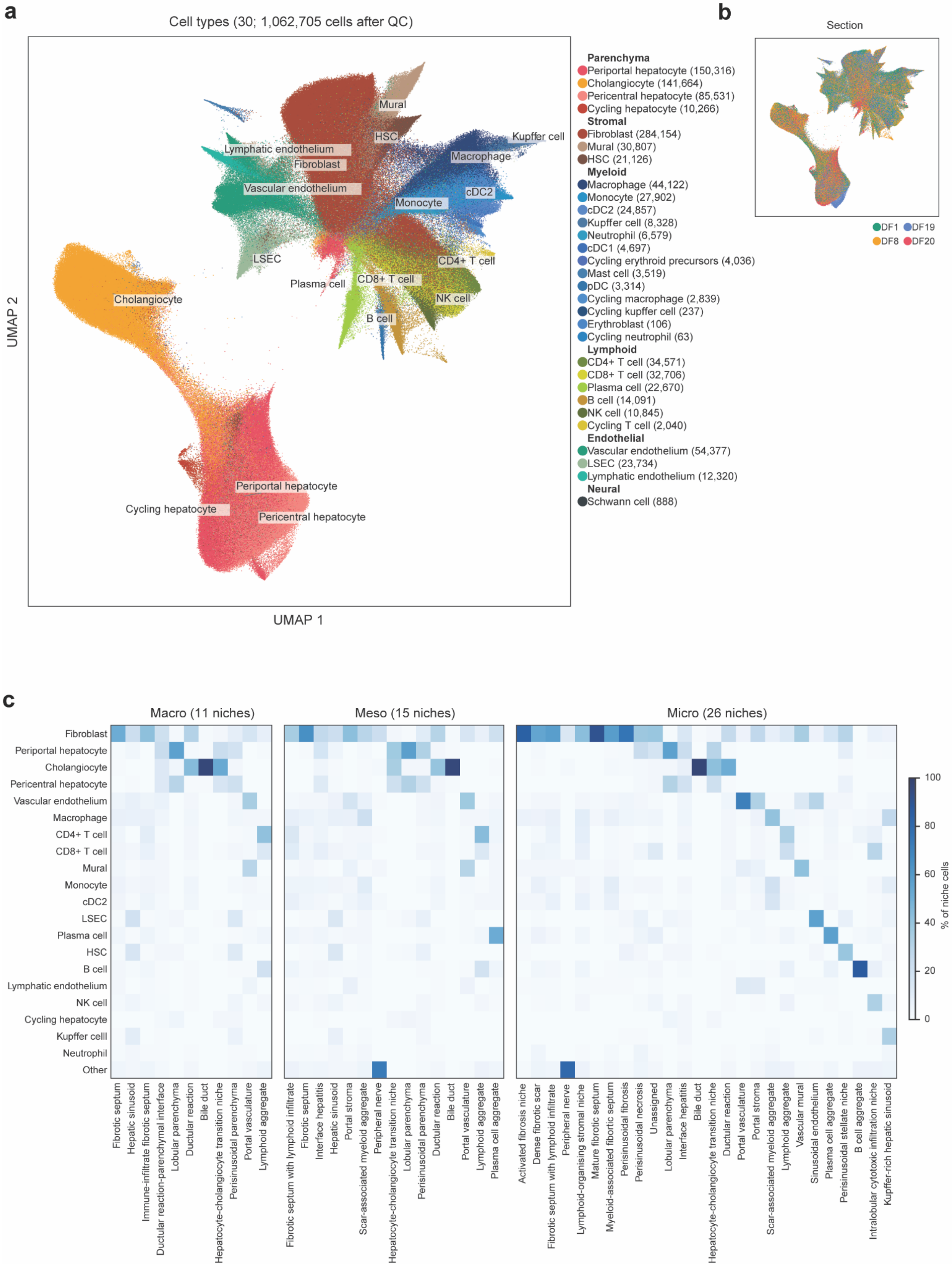

a
Cell types (30; 1,062,705 cells after QC)
UMAP 2
UMAP 1
Mural
HSC
Kupffer cell
Lymphatic endothelium
Macrophage
Fibroblast
Vascular endothelium
cDC2
Monocyte
LSEC
CD4+ T cell
Plasma cell
CD8+ T cell
NK cell
Cholangiocyte
B cell
Periportal hepatocyte
Cycling hepatocyte
Pericentral hepatocyte
Parenchyma
Periportal hepatocyte (150,316)
Cholangiocyte (141,664)
Pericentral hepatocyte (85,531)
Cycling hepatocyte (10,266)
Stromal
Fibroblast (284,154)
Mural (30,807)
HSC (21,126)
Myeloid
Macrophage (44,122)
Monocyte (27,902)
cDC2 (24,857)
Kupffer cell (8,328)
Neutrophil (6,579)
cDC1 (4,697)
Cycling erythroid precursors (4,036)
Mast cell (3,519)
pDC (3,314)
Cycling macrophage (2,839)
Cycling kupffer cell (237)
Erythroblast (106)
Cycling neutrophil (63)
Lymphoid
CD4+ T cell (34,571)
CD8+ T cell (32,706)
Plasma cell (22,670)
B cell (14,091)
NK cell (10,845)
Cycling T cell (2,040)
Endothelial
Vascular endothelium (54,377)
LSEC (23,734)
Lymphatic endothelium (12,320)
Neural
Schwann cell (888)
b
Section
DF1
DF19
DF8
DF20
c
Macro (11 niches)
Meso (15 niches)
Micro (26 niches)
Fibroblast
Periportal hepatocyte
Cholangiocyte
Pericentral hepatocyte
Vascular endothelium
Macrophage
CD4+ T cell
CD8+ T cell
Mural
Monocyte
cDC2
LSEC
Plasma cell
HSC
B cell
Lymphatic endothelium
NK cell
Cycling hepatocyte
Kupffer celll
Neutrophil
Other
Fibrotic septum
Hepatic sinusoid
Immune-infiltrate fibrotic septum
Ductular reaction-parenchymal interface
Lobular parenchyma
Ductular reaction
Bile duct
Hepatocyte-cholangiocyte transition niche
Perisinusoidal parenchyma
Portal vasculature
Lymphoid aggregate
Fibrotic septum with lymphoid infiltrate
Fibrotic septum
Interface hepatitis
Hepatic sinusoid
Portal stroma
Scar-associated myeloid aggregate
Peripheral nerve
Hepatocyte-cholangiocyte transition niche
Lobular parenchyma
Perisinusoidal parenchyma
Ductular reaction
Bile duct
Portal vasculature
Lymphoid aggregate
Plasma cell aggregate
Activated fibrosis niche
Dense fibrotic scar
Fibrotic septum with lymphoid infiltrate
Peripheral nerve
Lymphoid-organising stromal niche
Mature fibrotic septum
Myeloid-associated fibortic septum
Perisinusoidal fibrosis
Perisinusoidal necrosis
Unassigned
Lobular parenchyma
Interface hepatitis
Bile duct
Hepatocyte-cholangiocyte transition niche
Ductular reaction
Portal vasculature
Portal stroma
Scar-associated myeloid aggregate
Lymphoid aggregate
Vascular mural
Sinusoidal endothelium
Plasma cell aggregate
Perisinusoidal stellate niche
B cell aggregate
Intralobular cytotoxic infiltration niche
Kupffer-rich hepatic sinusoid
% of niche cells
100
80
60
40
20
0

**Fig. S10 | A single-cell-resolution spatial atlas of primary sclerosing cholangitis liver. a**, UMAP of 1,062,705 cells passing quality control, from four Xenium 5K sections of four PSC explants (of 1.5M segmented cells; doublets and low-quality cells excluded), coloured by cell type and grouped by lineage. Numbers represent cell counts per type; labels are shown for types with at least 8,000 cells. The embedding was computed from all 5,001 panel genes (log-normalised, centred and scaled; 50 principal components corrected for section with Harmony). **b**, The same embedding coloured by section, showing mixing across sections after correction. **c**, Cell-type composition of SIGMMA niches at the macro (11 niches), meso (15) and micro (26) scales, as the percentage of each niche's cells. Cell types below 0.5% of all cells are grouped as Other; rows are ordered by abundance, and niches by their dominant cell type.

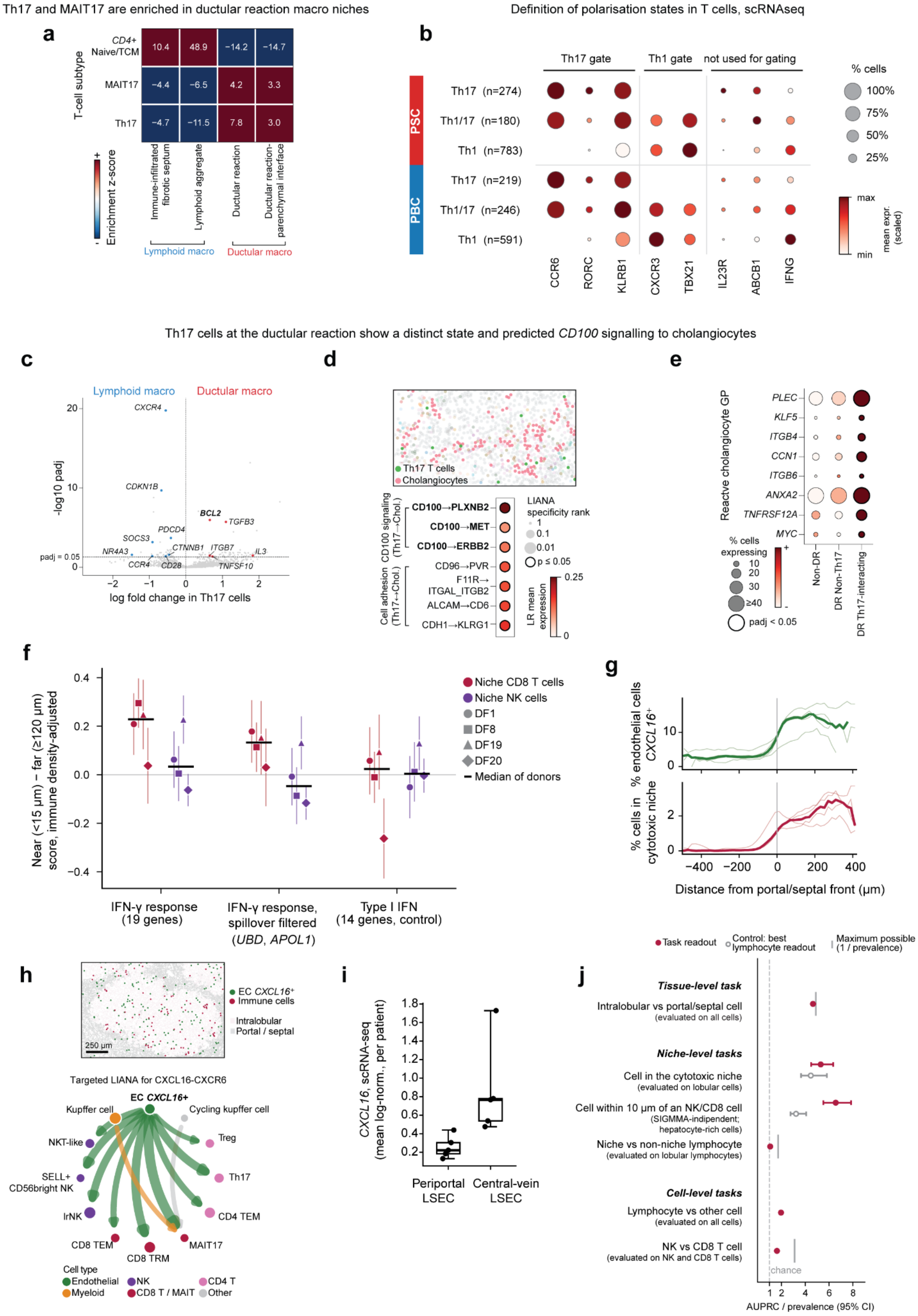

Th17 and MAIT17 are enriched in ductular reaction macro niches
a
T-cell subtype
CD4+ Naive/TCM
MAIT17
Th17
10.4 48.9 −14.2 −14.7
−4.4 −6.5 4.2 3.3
−4.7 −11.5 7.8 3.0
Immune-infiltrated fibrotic septum
Lymphoid aggregate
Ductular reaction
Ductular reaction-parenchymal interface
Lymphoid macro
Ductular macro
Enrichment z-score
+
-
Definition of polarisation states in T cells, scRNAseq
b
Th17 gate
Th1 gate
not used for gating
PSC
Th17 (n=274)
Th1/17 (n=180)
Th1 (n=783)
PBC
Th17 (n=219)
Th1/17 (n=246)
Th1 (n=591)
CCR6
RORC
KLRB1
CXCR3
TBX21
IL23R
ABCB1
IFNG
% cells
100%
75%
50%
25%
max
min
mean expr. (scaled)
Th17 cells at the ductular reaction show a distinct state and predicted CD100 signalling to cholangiocytes
c
Lymphoid macro
Ductular macro
-log10 padj
20
10
0
padj = 0.05
CXCR4
CDKN1B
BCL2
TGFB3
PDCD4
SOCS3
NR4A3
CTNNB1
ITGB7
IL3
CCR4
CD28
TNFSF10
−2 −1 0 1 2
log fold change in Th17 cells
d
Th17 T cells
Cholangiocytes
CD100 signaling (Th17→Chol.)
CD100→PLXNB2
CD100→MET
CD100→ERBB2
Cell adhesion (Th17↔Chol.)
CD96→PVR
F11R→ITGAL_ITGB2
ALCAM→CD6
CDH1→KLRG1
LIANA specificity rank
1
0.1
0.01
p ≤ 0.05
LR mean expression
0.25
0
e
Reactve cholangiocyte GP
PLEC
KLF5
ITGB4
CCN1
ITGB6
ANXA2
TNFRSF12A
MYC
Non-DR
DR Non-Th17
DR Th17-interacting
% cells expressing
10
20
30
≥40
padj < 0.05
+
-
f
Near (<15 µm) − far (≥120 µm) score, immune density-adjusted
0.4
0.2
0.0
−0.2
−0.4
IFN-γ response (19 genes)
IFN-γ response, spillover filtered (UBD, APOL1)
Type I IFN (14 genes, control)
Niche CD8 T cells
Niche NK cells
DF1
DF8
DF19
DF20
Median of donors
g
% endothelial cells CXCL16⁺
10
0
% cells in cytotoxic niche
2
0
−400 −200 0 200 400
Distance from portal/septal front (µm)
h
EC CXCL16⁺
Immune cells
Intralobular
Portal / septal
250 µm
Targeted LIANA for CXCL16-CXCR6
EC CXCL16+
Kupffer cell
Cycling kupffer cell
NKT-like
Treg
SELL+ CD56bright NK
Th17
IrNK
CD4 TEM
CD8 TEM
CD8 TRM
MAIT17
Cell type
Endothelial
Myeloid
NK
CD8 T / MAIT
CD4 T
Other
i
CXCL16, scRNA-seq (mean log-norm., per patient)
1.8
1.6
1.4
1.2
1.0
0.8
0.6
0.4
0.2
Periportal LSEC
Central-vein LSEC
j
Task readout
Control: best lymphocyte readout
Maximum possible (1 / prevalence)
Tissue-level task
Intralobular vs portal/septal cell (evaluated on all cells)
Niche-level tasks
Cell in the cytotoxic niche (evaluated on lobular cells)
Cell within 10 µm of an NK/CD8 cell (SIGMMA-indipendent; hepatocyte-rich cells)
Niche vs non-niche lymphocyte (evaluated on lobular lymphocytes)
Cell-level tasks
Lymphocyte vs other cell (evaluated on all cells)
NK vs CD8 T cell (evaluated on NK and CD8 T cells)
chance
1 2 4 6 8
AUPRC / prevalence (95% CI)

**Fig. S11 | Lymphoid-subtype niche enrichment, Th17 states, controls for the hepatocyte findings, *CXCL16*$^+$ sinusoidal endothelium and H&E-prediction performance. a.** Enrichment (z-score) of CD4 Naive/TCM, MAIT17 and Th17 cells in lymphoid and ductular macro niches. **b.** Marker genes defining the gated T-cell states in PSC and PBC livers (external scRNA-seq from[2] and[3]). Th17: *CCR6*$^+$ and *RORC*$^+$ or *KLRB1*$^+$, *CXCR3*$^-$*TBX21*$^-$. Th1: *CXCR3*$^+$ or *TBX21*$^+$, *CCR6*$^-$. Th1/17: *CCR6*$^+$ and *RORC*$^+$ or *KLRB1*$^+$, with *CXCR3*$^+$ or *TBX21*$^+$. *IL23R, ABCB1* and *IFNG* were not used for gating and are shown as independent support. Dot size, percentage of cells with detected transcript; colour, mean expression scaled per gene. **c.** Volcano plot showing the differential gene expression in Th17 cells located in ductular macro niches versus lymphoid macro niches (Xenium, four sections). *BCL2* is highlighted in bold. **d.** Top: representative ductular reaction field showing Th17 cells and cholangiocytes. Bottom: ligand–receptor interactions from Th17 cells to cholangiocytes predicted by LIANA, grouped into CD100 signalling, highlighted in bold, and cell adhesion. Dot size, specificity rank; colour, mean ligand–receptor expression; open circles, $p \leq 0.05$. **e**. Expression of reactive cholangiocyte genes in cholangiocytes of non-ductular-reaction macro niches (Non-DR), and in ductular-reaction cholangiocytes without (DR Non-Th17) and with (DR Th17-interacting) predicted CD100 signalling from Th17 cells. Cholangiocytes were classed as Th17-interacting where LIANA inflow returned a non-zero *SEMA4D→PLXNB2/ERBB2/MET* score, requiring a *SEMA4D*-expressing Th17 cell within three steps of the Delaunay neighbourhood graph (edges ≤ 50 μm) and receptor expression in the cholangiocyte. Dot size, percentage of cells expressing, capped at 40%; colour, mean expression scaled per gene across the three groups; thick outline, adjusted $p < 0.05$ for DR Th17-interacting versus DR Non-Th17 (Wilcoxon rank-sum with tie correction). $n = 3$ patients. **f.** Per-section difference in hepatocyte module score between contact (<15 μm) and distant (≥120 μm) hepatocytes, adjusted for local myeloid, B-cell and other T-cell density within 30 μm, with 95% confidence intervals. Three sets are shown: the IFN-γ-response module (19 genes); the subset of those genes that no neighbouring cell class (niche CD8 T, niche NK, lobular myeloid, lobular endothelial) expresses more than distant hepatocytes, and that can therefore not be attributed to transcript spillover from adjacent cells (spillover filtered; *UBD, APOL1*); and type I *IFN* genes as a control. Bars show the median across sections. **g.** Percentage of endothelial cells expressing *CXCL16*, and percentage of cells belonging to the intralobular cytotoxic niche, in sliding windows (100 μm wide) along the distance from the portal/septal front defined in Fig. 6d. Negative values lie within portal tracts or septa, positive values within the parenchyma. Thin lines, individual sections; bold lines, median across sections. **h.** Top: representative lobular field, showing *CXCL16*$^+$ endothelial cells and immune cells of the intralobular cytotoxic niche against intralobular and portal/septal tissue. Scale bar, 250 μm. Bottom: predicted *CXCL16-CXCR6* interactions from *CXCL1*-expressing sender cells (endothelial cells and Kupffer cells) to *CXCR6*-expressing cell types of the niche neighbourhood (LIANA, four sections pooled). Edges indicate co-expression of ligand and receptor in the sender and receiver cell types; edge width is proportional to −log10 magnitude rank. **i.** *CXCL16* expression in periportal and central-vein LSECs from PSC livers (scRNA-seq[2]), as the mean log-normalised expression per patient. Patients with ≥20 cells of each subtype ($n = 5$). Boxes show median and interquartile range, whiskers the range. **j.** AUPRC of the H&E-only predictions in Fig. 6k, expressed relative to chance (AUPRC divided by the prevalence of the positive class; 1 is chance), with 95% confidence intervals from a spatial block bootstrap (250 μm tiles). Because the maximum possible value is 1/prevalence, it differs between tasks; grey ticks mark it where it falls within the axis. Filled points, task readout; open points, the strongest control derived from the model's lymphocyte readout on the same cells.

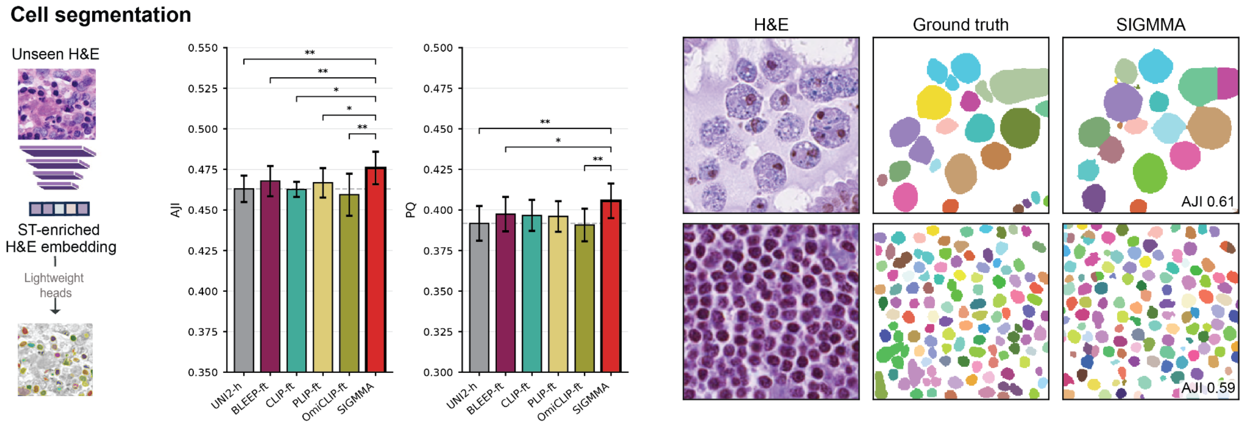



**Fig. S11. | Benchmarking of SIGMMA against existing methods on a cell segmentation task.** cell instance segmentation, quantified by aggregated Jaccard index (AJI) and panoptic quality (PQ). Right, representative ground-truth and predicted instance masks for SIGMMA and UNI2-h.

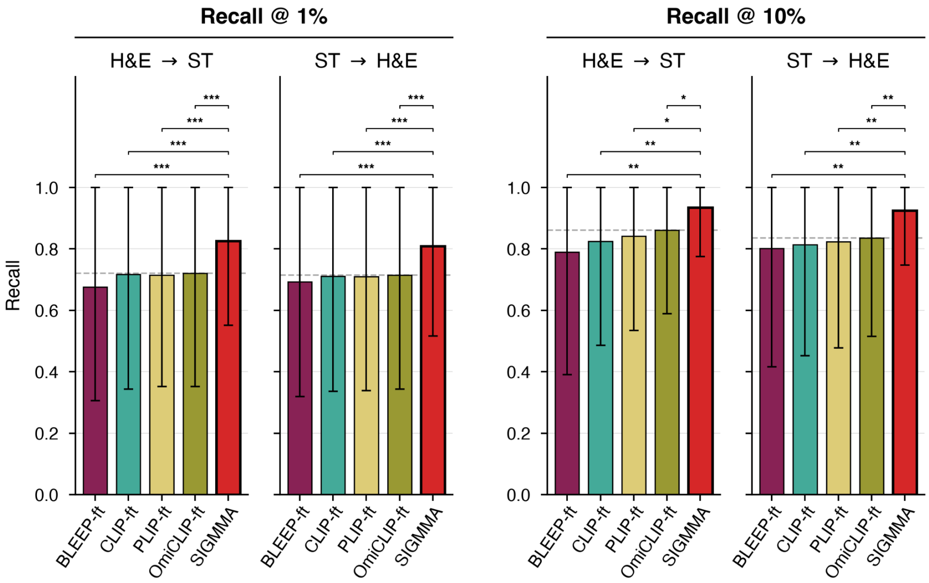



**Fig. S12. | Cross-modal retrieval accuracy measured by Recall@p%.** Recall@1% and Recall@10% of H&E→ST and ST→H&E retrieval for SIGMMA and four contrastively fine-tuned baselines (BLEEP-ft, CLIP-ft, PLIP-ft, OmiCLIP-ft) across all 55 held-out test sections (44 in-house and 11 public HEST-1k sections). Each of the 102,363 test tiles ($256 \times 256$ pixels) was queried once against a single reference bank pooled across all 55 sections. Recall@p% is the fraction of queries whose own paired profile was ranked within the top p% of the bank, that is, within the top 1,023 (1%) or 10,236 (10%) candidates. Recall was computed per section. Bars show the mean ± s.d. across sections ($n = 55$), with the upper error bar capped at 1. The wide spread mainly reflects lower recall in the public sections. The dashed line marks the best baseline in each panel. Brackets compare SIGMMA with each baseline (two-sided paired t-test across sections, Bonferroni-corrected for four comparisons; * $p < 0.05$, ** $p < 0.01$, *** $p < 0.001$). The margin between SIGMMA and the baselines narrows as p increases, because a larger p rewards retrieval of the correct tissue rather than the exact paired location. MRR, which reflects the exact rank of the paired profile, is therefore reported as the primary metric (Fig. 2a).

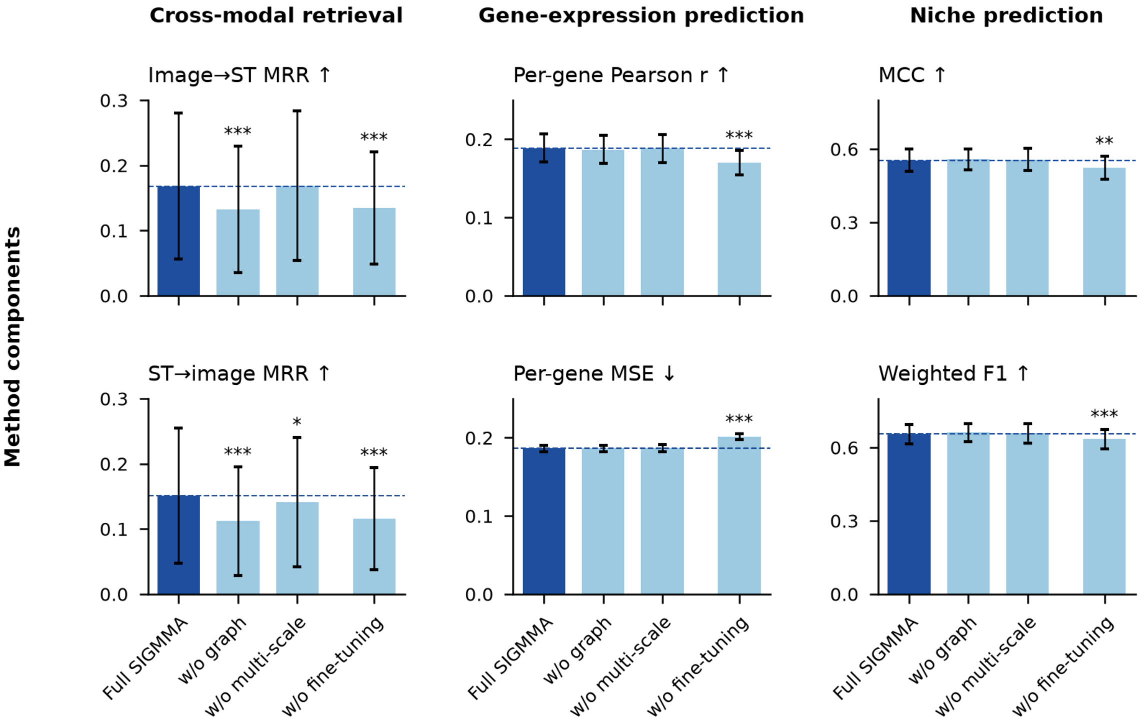


**Fig. S13. | SIGMMA ablation of method components and input field of view.** Top, method components. Full SIGMMA is compared with three arms that each remove one component: w/o graph (mean cell embedding per FOV, no message passing), w/o multi-scale (single-scale cell graph without hierarchical pooling or learned edge sparsification, one image scale) and w/o fine-tuning (UNI2-h frozen, no LoRA). The w/o graph arm also uses a single scale, so the graph effect alone is the comparison between w/o multi-scale and w/o graph. All arms were trained with the same recipe and data as full SIGMMA (2,000 steps, seed 42).

### References


1. Braun, D. A. *et al.* Interplay of somatic alterations and immune infiltration modulates response to PD-1 blockade in advanced clear cell renal cell carcinoma. *Nat Med* **26**, 909–918 (2020).
